# NextPyper: a novel Pipeline for Assembling Target Capture Data in Polyploids

**DOI:** 10.64898/2026.11.30.770170

**Authors:** Simon Villanueva Corrales, Roswitha E. Schmickl, Yann J.K. Bertrand

**Affiliations:** Institute of Botany of the Czech Academy of Sciences, Průhonice, Czech Republic; Department of Botany, Faculty of Science, Charles University, Prague, Czech Republic

**Keywords:** NextPyper, polyploids, target capture, genome tree, tribble, SAUTE

## Abstract

Target capture technologies have fostered an unprecedented proliferation of high-throughput sequencing projects and a concomitant development of novel algorithms for the assembly of short reads. This expanding methodological arsenal has brought remarkable insights into evolutionary relationships across numerous taxonomic levels, especially in groups with limited genomic resources. However, large scale phylogenomic studies often exclude allopolyploids due to the challenges in resolving individual gene copies derived from the presence of multiple subgenomes within the same individual. This omission induces a blindspot in our understanding of allopolyploids evolutionary dynamics, including their parentage, number of origins and their role in species diversification. Here we introduce NextPyper, a methodological innovation that recovers homoeologs from target capture data in higher-level polyploids. It leverages the information gathered from multiple samples in order to guide the de novo assembly. Through simulations, we have established how parameters such as homoeolog divergence, tree depth and read coverage affect loci separation. We have benchmarked our approach against alternative pipelines and exposed the parameter range where NextPyper outperforms other tools. Furthermore, we have demonstrated its utility on empirical data by analyzing a published multilocus dataset of the plant genus *Azorella* consisting of individuals with ploidal levels ranging from 2*x* to 10*x*. We explored how parameter choice affected sequence recovery and integrated our pipeline into a phylogenetic workflow that reconstructed the sampled species reticulated history.

## 1. Introduction

The transformative role of target capture on phylogenomics cannot be overstated, as it has brought unprecedented insights into the tree of Life. This technology covers a family of methods designed to sequence a common set of homologous loci in different samples. Target capture and its variations typically use RNA baits to enrich sequencing libraries for specifically targeted loci (Faircloth et al., 2012; Lemmon and Lemmon, 2013; Weitemier et al., 2014). These loci consist of hundreds to thousands of low-copy nuclear targets such as genes, exons, or ultra-conserved elements. From the selected sequences, referred to as probes, RNA oligonucleotides are designed to create baits used to process samples from the same or different species. After breaking genomic DNA into short fragments, baits are hybridised to the DNA fragments matching the target loci, which are then captured, (Cronn et al., 2012; Gnirke et al., 2009; Weitemier et al., 2014). The enriched library is then sequenced on a short-read high-throughput platform. Applied to many branches of the tree of Life, target capture occupies a prominent place in modern phylogenomics, especially for non-model organisms. Arguably, the plant community has been a major actor in the development and adoption of such technology, which has revolutionised plant phylogenomics by unlocking the vault of genetic data from herbarium specimens (Brewer et al. 2019), removing thus a major sampling bottleneck. Moreover, target capture has been instrumental for reconstructing species trees in the face of rapid radiations, lineage sorting, and introgression, (Kadlec et al., 2017; Larridon et al., 2020; Mitchell et al., 2017; Nicholls et al., 2015; Thomas et al., 2021). Because of its ability to retrieve the variable regions flanking targeted exons, fine grain resolution in closely related taxa can be produced, down to the population (Farhat et al., 2023) or even to the clone level (Woudstra et al., 2025).

Diploid taxa are overwhelmingly present in phylogenomics studies, whereas polyploids are conspicuously overlooked, thereby creating a blindspot in our comprehension of the tree of Life. Polyploidy, resulting from one or more whole-genome duplication (WGD) events, has shaped many lineages (Otto, 2007; Otto and Whitton, 2000), and is a pervasive evolutionary force in plants. It has been estimated that nearly one-third of contemporary vascular plants are recent polyploids (Barker et al., 2016; Wood et al., 2009), while ancient polyploidization events occurred in virtually all ancestral plant lineages (Leebens-Mack et al., 2019a). According to the taxonomic definition of polyploids (Doyle and Sherman-Broyles, 2017), allopolyploids arise via interspecific hybridization, whereas autopolyploids originate within a single species. The newly associated progenitor genomes become subgenomes in an allopolyploid, each with its distinct evolutionary history. The consequences of polyploidy are the subject of intense research, especially in its relation with speciation, adaptation, and other broad evolutionary and ecological implications.

Following Glover et al. (2016), we define ‘homoeologs’ as duplicated genes or chromosomes that originated by speciation and were brought back together in the same genome by allopolyploidization, ‘ohnologs’ as those arising from whole-genome duplication in autopolyploid and ‘paralog’ as the duplicated genes derived from other processes such as ectopic recombination and aneuploidy. Early generation polyploids are termed *neopolyploids* and usually exhibit considerable meiotic complexity, including multivalent pairing, multisomic inheritance, and the production of unbalanced gametes (Ramsey and Schemske, 2002). At the other extreme, in *paleopolyploids* most of the duplicated genome is silenced or underwent diploidization as observed in flowering plants, all descending from the same polyploid event (Leebens-Mack et al., 2019b). *Mesopolyploids* occupy the intermediate position: Having stabilised their genome by restoring bivalent chromosome pairing, they often contain largely intact subgenomes (Li et al., 2021).

Tracing the cycles of polyploidization and diploidization through time and inferring post-polyploidization processes requires disentangling a complex web of phylogenetic reticulations, and demands massive amounts of sequencing data. Given its ability to obtain a wealth of homologous loci in non-model organisms in a cost-effective manner, target capture has gained traction for investigating polyploid evolutionary history. Nevertheless, once sequence data for low/single-copy nuclear loci are acquired, there remains the problem of accurately retrieving and distinguishing each homoeolog and ohnolog copy (Oxelman et al., 2017). Only when the different copies are disentangled, can the sequence data be analysed to infer phylogenies that are represented as networks, instead of strictly bifurcating trees. Yet, the “multiple gene copy problem” (Griffin et al., 2011) is a major hurdle in polyploid phylogenetics and challenges the recovery of distinct copies from the subgenomes, especially when short-read next-generation sequencers are used to generate data. However, there have been significant recent developments in this area. We might identify three families of approaches that tackle polyploid sequence recovery from target capture data: (i) methods that **dissolve** the problem by bypassing it, (ii) those that **solve** it by sorting the reads according to their genome of origin by comparing to a reference assembly, and (iii) strategies that attempt to **resolve** the issue during the assembly step.

(i) The first family tries to circumvent the problem altogether applying locus-extraction methods designed for diploids (e.g., HybPiper- Johnson et al. 2016)-to retrieve a single sequence per locus that might represent in allopolyploids a homoeolog, a paralog or a chimeric sequence (Šlenker et al., 2021). The central assumption is that genuine homoeologs will be randomly sampled from each of the subgenomes at different loci, without necessarily retrieving the whole homoeologs complements. Gene trees built from can be used to estimate the origin of polyploids (e.g., the parentage of tetra-, hexa- and decaploids by Ning et al. (2026)). Despite obvious resemblance, a hybrid network is a rough approximation of a polyploid network and, conceptually, a very different object: Its reticulation nodes represent introgressed genome fractions rather than the combination of two complete evolutionary histories (Rothfels, 2021), and it is unclear how it would apprehend polyploid complexes, where lower-ploidy polyploids serve as progenitors to higher ploidy taxa. Moreover, polyploid network algorithms scale poorly, typically limited to about 20 tips (e.g., Yang et al. 2025). Because of its flaws, this family of approaches will not be considered further.

In (ii), we place methods that rely on preliminary assemblies, either to sort reads by subgenome-of-origin or to provide a reference for read phasing. HybPhaser implements the former approach (Nauheimer et al., 2021). Built as an extension of HybPiper, it flags putative hybrids by their heterozygous sites content, sorts their reads by mapping onto the non-hybrid reference assemblies, and reassembles the phased reads de novo with HybPiper. The pipeline has been applied to infer the origin of allotetraploids: (Nauheimer et al. 2021; Bloesch et al. 2022; Bradican et al. 2023). The shortcomings of this workflow were anticipated in its initial description: It requires diploid references similar enough to the actual parental lineage for effective mapping, so its performance deteriorates in meso- and paleopolyploids. Moreover, for the reference sequences, high assembly quality, in terms of sequence length and locus coverage is key to obtain complete homoeologous loci.

Phasing strategies, map reads to reference sequences for each sample, detect variant sites, and phase those connected by read data into short-range haplotypes, which correspond in polyploids to allelic variants of ohnologs and homoeologs. Several studies have opted for phasing pipelines based on tools designed for diploids (e.g. Kamneva et al. 2017, Kates et al. 2018, Patel et al. 2023), whereas PATÉ (Tiley et al. 2024) was built around variant callers and haplotyping algorithms tailored for polyploids. Alternatively, the SORTER2 pipeline (Mendez-Reneau et al., 2023) performs de novo assembly prior to separating low-divergence homoeologs with a phasing algorithm that assumes diploid data. SORTER2 has been applied to datasets containing a single or few allotetraploids (Mendez-Reneau et al., 2023; Sigel et al., 2025).

In the last family (iii), ohno/homoeolog recovery is performed during the de novo read assembly itself, an approach that, to the best of our knowledge, has never been explored, arguably because of a major hurdle: De Bruijn graph (DBG)-based short-read assemblers notoriously struggle to assemble reads from very similar loci. A DBG consists of nodes (k-mers that appear frequently in reads) and edges connecting these nodes that are labelled by substrings from reads (Compeau et al., 2011). Homoeologous genes usually combine stretches of homozygosity (e.g. constrained exons) with a few variable sites and more divergent regions (e.g. variable allelic sites, introns, flanking regions). In the compressed form of the DBG, the conserved regions are organized into nodes connected by “bubbles”, representing heterozygous variants, where a path diverges and then re-converges in the graph, and “superbubbles” consisting of bubbles nested within bubbles (Dabbaghie et al., 2022). Each distinct homoeolog, paralog or allelic variant corresponds to a path in the graph that must be traversed to reconstruct its sequence. Bubbles and superbubbles, which range in size from isolated SNPs to long stretches, make it ambiguous which traversal correctly recovers each sequence. Assemblers deploy a battery of heuristics to navigate this complexity (e.g., filtering low-frequency k-mers, pruning dead-end nodes, and favouring high-coverage paths), that are not always appropriate for homoeolog recovery: At low coverage they tend to collapse locus variability of similar genes into a single consensus sequence, whereas in divergent homoeologs, variant-rich regions might end up in different sequences, while homozygous regions could be merged into one. Nevertheless, we shall demonstrate that assemblers that employ reference sequences to assist de novo assembly such as SAUTE (Sequence Assembly Using Target Enrichment; Souvorov and Agarwala 2021) are adequate for homoeolog (and ohnolog to some extent) recovery. We have designed a new pipeline dubbed NextPyper, that relies on the SAUTE assembler for retrieving all homoeologs from target capture data in polyploids with complex, nested polyploidy histories. The present contribution is devoted to describing our pipeline, benchmarking it against alternative workflows for homoeolog discovery on simulated data and applying it to an empirical dataset. NextPyper is freely available at https://github.com/M2BL/NextPyper.

## 2. Methods

### 2.1. NextPyper workflow

Detailed information about the bioinformatics tools (version, reference and web link) mentioned in the current article are provided in Table S1 for the tools included in the NextPyper pipeline and Table S2 for those used for benchmarking and analysis of empirical data.

We relied on SnakeMake (Köster and Rahmann, 2012) to orchestrate a four stages workflow (see Fig. 1): (i) reads and probes processing, involving read trimming, plastid contaminants filtering and probes translation, (ii) initial scaffold assembly and preparation of the set of sequences for guiding the assembly, (iii) guided assembly of putative homoeologs, and (iv) identification of the exon-intron structure within each scaffold followed by computation of per locus alignments. Before detailing them, we shall describe two key elements, namely the SAUTE assembler and the guiding sequences for the assembler.

**Fig. 1.**
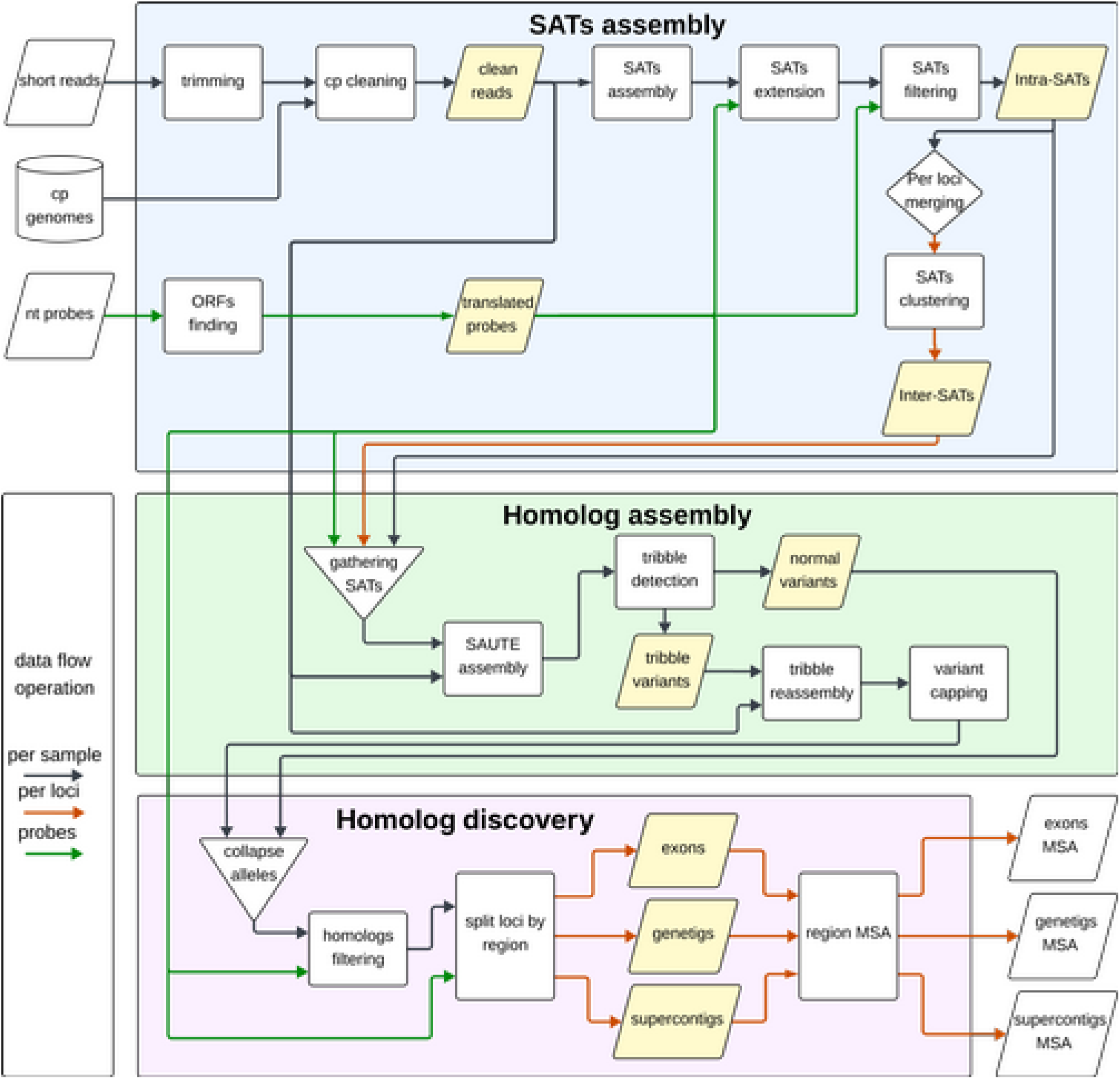
Flowchart depicting NextPyper’s workflow. The three main elements of the pipeline are highlighted with large coloured blocks. Operations are executed at the level of a sample, a collection of loci or probes as indicated by coloured arrows; their products are indicated in yellow. Individual steps are described in the main text. Alt text: Flowchart depicting NextPyper’s workflow.

### 2.1.1. The SAUTE de novo assembler

SAUTE’s defining feature is its ability to assist short-reads assembly with user-provided sequences, hereafter referred to as SAUTE Assembly Targets (SATs). The tool finds homologs of SATs supported by reads during the assembly phase, which guides the search and limits the complexity of the assembly graph exploration. SAUTE starts by building two DBGs based on different k-mer sizes. The longest k-mer is dubbed the *primary* k-mer and produces the primary DBG, likewise the shortest is designated as the *secondary* k-mer and generates the secondary DBG. The former is the default graph for guiding the assembly, while the latter is instrumental for resolving graph regions with low-coverage. For each SAT, the algorithm finds subgraphs in the primary DBGs that harbour edges displaying k-mers with a sufficiently high similarity score to the k-mers from SATs called ‘seeds’. Seeds on the primary DBG serve as starting points for assembly. Paths are extended bidirectionally from seeds. When a path cannot be extended using the primary DBG because of low read coverage, the secondary DBG is checked for extension at this location, while reverting to the primary k-mer for the next step of the assembly. After all extensions from primary and secondary DBGs are completed, SAUTE produces a variation graph (assembly graph) whose variants are further filtered using read and pairing information. NextPyper sets the default for the coverage threshold at 20% of SAT sequences, which means that a path is only preserved if its length exceeds a fifth of the SAT’s length used to assemble it. Finally, paths are extended beyond the ends of what can be assembled using SATs, which in the context of target capture data allows to recover the ‘splash regions’ flanking the targeted exons. NextPyper implements an elaborated procedure for obtaining and refining the SATs, which is explained below. Here, the critical point is that each SAT is associated with a probe sequence used as input for NextPyper. Probes could be the sequences used as template for the baits or a set of sequences that are similar to the captured loci (e.g. ‘Mega353’ targets -McLay et al. 2021- that extends the probe set bioinformatically when hybridisation was performed with the A353 bait kit).

Selecting appropriate primary and secondary k-mers is key for resolving complex graphs where reads originating from similar sequences (e.g. allele polymorphisms, paralogs, ohnologs or homoeologs) create bubbles in the DBG. By default, SAUTE infers the k-mer sizes from the read length only. However, we observed in our simulations that homoeolog separation is also influenced by read coverage. Consequently, we have devised a strategy that selects the k-mer sizes as a function of read coverage and length (see additional material and method for implementation details). SAUTE parses the variation graph to obtain the sequence variants for the final assembly. For complex components, the large number of SNPs leads to combinatorial explosion during path exploration, which in turn generates an astronomical number of variants. SAUTE offers the option to select the best variants based on k-mer coverage. Despite its procedure for finding the best supported paths, some components are disentangled into a tremendous number of variants that persist even after they are clustered by sequence similarity (in the *<u>allele collapsing</u>* step of NextPyper). When such components are visualised, they present a very distinctive structure, saturated with dead-ends, bubbles and superbubbles, that give a ‘furry’ aspect to the graph. Drawing from pop culture, we refer to these graph components as ‘tribbles’ (see Fig. S1 for comparing a tribble vs a well resolved component).

In the analysed *Azorella* empirical dataset, some higher-level ploidy accessions were dominated by tribbles, occurring in half of the probes. A single tribble could be resolved in as many as 10^30^ variants, many of which are chimeras that assembled reads from separated loci (see Fig. S2). From a biological standpoint, tribbles are caused by the association into the same component of reads that originate from different alleles, different genes from the same gene family or even from any genomic region with homologous domains. From an assembly perspective, a number of factors might influence the formation of tribbles, chief among them is the choice of assembly parameters, especially the k-mer size. Unlike assemblers that employ many k-mer values during the assembly graph construction (e.g. SPAdes, Bankevich et al. 2012), SAUTE processes all input reads with only two k-mer sizes. Such approach has clear limitations in highly heterogeneous data, such as those originating from target capture data, which might display differential enrichment between targeted genes, and contain a variable number of gene copies due to paralogy and polyploidy. To remediate the variant explosion, we gather the reads that generated tribbles in the initial SAUTE assembly by mapping reads to the tribblesome sequences and performing a re-assembly based on different parameters. In more details, NextPyper first identifies problematic components that have been resolved during the initial assembly in more than a user-defined maximum number of variants (default 10). Variants of the same length in a given component are considered alleles, and hence are counted only once. The collected variants might originate from tribbles or from perfectly linear components; importantly, they come from the targeted loci that have captured some reads that are difficult to properly assemble. We select a subset of variants from each component that include at least one sequence of each recovered length. Selection is based on the k-mer count. This set is used as a template for mapping the reads from the initial assembly. Mapping is performed with minimap2 (Li, 2018), and properly paired reads are identified with SAMtools (Li et al., 2009). The collected reads are subjected to SAUTE re-assembly using more stringent parameters: K-mer size is decreased to 70% of the initial value for the primary graph and SAT coverage threshold is increased to 50% of the scaffold length (see below for details about threshold selection). After re-assembly, tribbles might persist in the variation graph, in which case the number of reported sequences is capped to the maximum allowed number of variants with the highest k-mer counts. Sequences originating from tribbles are flagged so as to raise caution about their potential chimeric nature.

### 2.1.2. SATs assembly

Although SAUTE’s publication reported high sensitivity and precision when distant orthologs were used to guide the assembly (identity as low as 75% with the sequenced loci), we observed improved homoeolog recovery rates when using highly similar targets (data not shown) when working with allopolyploids. Despite being included in the SATs set when no better targets could be obtained, probe sequences usually fail to match reads from homoeologs in SAUTE. Consequently, most of the NextPyper pipeline upstream from the assembler is dedicated to generate high quality SAT sequences.

In order to obtain the best SATs, we benchmarked MetaSPAdes (Nurk et al., 2017) and MEGAHIT (Li et al., 2015) on simulated data. Metagenomics-focused de novo assemblers have been reported to produce accurate assemblies at the low sequencing depths and uneven read coverage that characterise target capture data (Allio et al., 2020). We tested them against ground truth sequences that ranged from tetraploidy to dodecaploidy (see simulated data below) and found that MetaSPAdes outperformed MEGAHIT on all reported metrics (see Supplementary Tables S3-8 and additional materials and methods). Consequently, we adopted MetaSPAdes for the first de novo assembly step in our pipeline.

After building the DBG, MetaSPAdes explores the graph in order to retrieve the paths that will be converted into scaffolds with no other information than the signal contained in the k-mers. We, on the other hand, have access to additional data, namely that the exons of the targeted genes must be homologous to the probes. Consequently, we can improve the graph search by directing the path selection through the nodes that match the probes. We parse the assembly graph (a compressed DBG), which includes path information as a bidirected graph modelling the double-stranded nature of DNA. Sequences are stored in the node labels. Each node can be traversed in two directions: either left to right (+ orientation) with the node label, or right to left (- orientation) with the reverse complement of the label. A path through a bidirected graph enters a node with an orientation from one end, traverses the node and exits via an edge on the opposite end. If the node is connected at the opposite end, the path follows the same orientation on the next node (Rautiainen and Marschall, 2020). We first identify the putative homologous regions to the probe sequences on the scaffolds using DIAMOND (Buchfink et al., 2021). It allows to colour the nodes in the bidirected graph by the probe that matched the underlying sequence. Each probe is endowed with its own colour. When several probes match the same path, we retain the best matching. Matching is measured by the effective coverage metric defined as the product of the fraction of the probe length that is matched and the gap-excluded sequence identity. Components that are not coloured are filtered out. Additionally, a minimum depth threshold is inferred from the depth of the coloured nodes (by default, the 25^th^ quantile). Components whose nodes’ depth are all below the threshold are excluded. Each component can contain several colours corresponding to probes of different loci. Components are traversed with the depth-first search (DFS) algorithm. Exploration starts from a coloured node that corresponds to the rightmost region of a scaffold that matches a probe. Since the probe is orientated 5’ to 3’, the matching sequence on the node comes from the same strand. This determines which of the ‘+’ or ‘-’ corresponds to the 5’ to 3’ direction and provides the orientation to follow during the search. The DFS rummages through the graph, extending a path by following an orientation and a colour, ignoring loops, for as long as a termination criterion is not met. A natural criterion is the addition to the path of a terminal node. Moreover, a counter records the cumulative sequence length added to the path after leaving a coloured node. The counter is activated when the search encounters an uncoloured node not matching any probe with DIAMOND. The search terminates when the counter exceeds a threshold, which is set as twice the median insert size of the sample’s paired-end reads. Finally, path extension also ends when the DFS passes through a node that displays a different colour from the one that is being followed. In this case, the returned path encompasses all nodes from the starting node to the last node coloured by the probe. Subpaths contained in longer paths are discarded. Because the DFS returns all possible paths that correspond to our search criteria, some of these paths might not be supported by read information, and therefore could assemble reads from different genes into chimeric sequences. However, chimeras that contradict read information should be filtered out by SAUTE given sufficient read coverage (see discussion below).

### 2.2. Description of the pipeline (steps in Fig. 1 are underlined)

*Preprocessing*.—Sequence reads are processed (*<u>trimming</u>*) to trim sequencing adapters, low-quality bases, poly-N sequences, poly-G and poly-X tail, and remove low complexity reads with fastp (Chen, 2025). From the surviving pair-reads, we compute the median insert size. Plastid reads are filtered out by mapping on five reference plastomes covering the breadth of angiosperms (or on user provided plastomes); pair-reads that map to the references with minimap2 are discarded (*<u>cp</u> <u>cleaning</u>*).

*Probe translation.*—Probe nucleotide sequences are searched for open reading frames (ORFs) with orfipy (Singh and Wurtele, 2021). When several ORFs are reported, NextPyper attempts to collate successive non-overlapping ORFs into the longest possible translation (*<u>ORFs finding</u>*).

*SATs assembly*.—Pre-processed reads are de novo assembled with MetaSPAdes without error correction, and a read-length heuristic to choose kmers: 21, 45 and 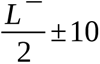 are used as kmer values (enforcing odd values), where *L^−^* is the mean read length. SATs per sample are generated as explained above (*<u>SATs extension</u>*). Putative bacterial contaminants outside a 20-60% GC content range are filtered out (Fierst and Murdock, 2017). Reads are mapped to the surviving SATs using minimap2; coverM (Aroney et al., 2025) takes the properly paired reads to compute the *MetaBAT* depth (Kang et al., 2015), a corrected read depth measure which ignores flanking bases and skips reads with large mapping errors. SATs that display a coverage below a user-defined threshold are eliminated. Translated probes are aligned to the remaining SATs with DIAMOND in order to remove low similarity SATs (*<u>SAT filtering, Inter-SATs</u>*).

*SATs expansion*.—For each sample, its own reads are used to generate the SATs for SAUTE. The user can perform the whole assembly using no additional SATs when running in the *no-interseeds* mode. NextPyper offers two modes for extending the SATs set. We reasoned that in a given sample homoeologs that failed to assemble during the SAT de novo assembly step might have been properly recovered in another sample. A case in point would involve a difficult to assemble polyploid that can be resolved by the SATs from its diploid parental lineages. Therefore, by merging the SATs from different samples, we could improve the recovery even for high-level polyploids. The first mode, called *all-inseeds*, produces the largest SAT set by pooling SATs from all the samples, clustering them with VSEARCH (Rognes et al., 2016) and adding their centroids to the SATs in each sample (*<u>SATs clustering</u>*). Because the runtime of SAUTE increases dramatically with the size of the SAT set, this mode is only practical for a moderate number of samples (up to 80, though this upper threshold is highly dependent on the divergence levels). The second mode, called *sister-interseed*, selects for each sample the most closely related samples. For a given sample, we check every VSEARCH cluster that contains its sequences and assess which other samples are co-occurring. Every sample gets a point for clustering together with the focal sample. Because clusters are grouped by loci, at most a single point is awarded per locus. Summing up the points, the samples are ranked according to their co-clustering with the focal sample. We select the samples co-occurring in at least 50% of loci and obtain the clusters containing these samples. We then extract the centroid sequences and add them to the SATs of the focal sample (*<u>Inter-SATs</u>*). Finally, if the focal sample has no sequence at a given locus, neither from its own reads nor from another sample’s, we complement its SATs set with the probe sequences for that locus.

*SAUTE de novo assembly and filtering*.—For each sample, we perform a SATs-guided assembly (*<u>SAUTE assembly</u>*). When loci induce tribbles (*<u>tribble detection</u>*), their reads are reassembled with more stringent parameters (*<u>tribble reassembly</u>*) and if the tribbles persist, we cap the number of variants obtained from their components (*<u>variant capping</u>*). In the workflow, we refer to these sequences as homologs. We cluster the homologs at 99% similarity with VSEARCH and select the centroids for the next step (*<u>collapse alleles</u>*). Using the same approach as for the SATs filtering, homologs are filtered for GC/AT-rich sequences, low coverage sequences and low probe similarity (*<u>homologs filtering</u>*). When dealing with multi-probe sets (e.g. A353), only the most similar sequences are adequate for inferring conserved exon-intron boundaries. Consequently, the best amino-acid probes at each locus are selected during the DIAMOND analysis using the effective coverage. Retained probes are the highest matching sequences for at least one sequence derived from a given locus.

*Exon-intron boundary detection*.—Until this step, NextPyper operates at sample level. Once assemblies are completed, the focus is shifted to the locus level. When several probes are associated with a given locus, NextPyper determines the most closely related probe to all homologs. Miniprot (Li, 2023) is used to align each probe to all sequences in a group. In order to filter out putative paralogs, NextPyper discards sequences that display a lower identity in miniprot than a predefined threshold. The threshold might be a single value applied globally as a user-defined parameter, or be sample-specific, in which case the NextPyper engine determines the most appropriate threshold based on DIAMOND results by computing the gap-excluded identity for the highest scoring homolog/probe alignments at the sample level. A histogram of identity values is generated with NumPy (Harris et al., 2020) using the ‘auto’ option for determining bin size. A Gaussian distribution is then fitted to the histogram data with the optimize.curve_fit method of scipy (Virtanen et al., 2020). The threshold is set as the lowest bond within two standard deviations from the mean of the distribution. For each homolog, probes are ranked according to their alignment score. The probe with the highest ranking serves as reference for extracting the coding sequence portion of homologs that likely contain partial introns. In order to precisely identify exon-intron junctions, NextPyper uses miniprot boundary scorer (https://github.com/tomasbruna/miniprot-boundary-scorer), that parses the alignment of miniprot and scores introns, starts and stops, based on the local alignment quality around their boundaries. Once protein coding regions are identified, NextPyper records their coordinates on the probes and separates non-overlapping sequences, which means that for a given locus, several sequence sets might be obtained. The start and end coordinate of the alignment on the probe are added to the file name (*<u>split loci by region</u>*).

*Multiple sequence alignment (MSA) generation*.—For each set of overlapping sequences associated to a given probe, NextPyper produces three fasta files: the coding sequence in nucleotide (‘exon’), the concatenation of exons and intron (‘genetig’) and their extension including the flanking regions (‘supercontig’). The final MSAs (*<u>region MSA</u>*) are generated by MAFFT (Katoh and Standley, 2013). When the target genes contain exons separated by long introns, short-reads typically fail to scaffold the captured regions, thus producing highly fragmented assemblies (Ortiz et al., 2026). Unlike other target-capture pipelines (e.g., HybPiper, Captus), NextPyper does not attempt to reconstruct full length genes by stitching together its putative fragments. This practice is not adequate in presence of ohno/homoeologs, since ploidy multiplies the possible combinations of fragments to stitch, and thus increases the risk of generating chimeric scaffolds. Moreover, we argue that even in diploids, the fusion of non-overlapping fragments should only be attempted after verifying that the locus is paralog free.

*Pipeline statistics computation*.—NextPyper groups sequences per sample and obtains read coverage information by mapping the clean reads using minimap2. Finally, it collects relevant statistics (number of reads, loci recovered and median sequences per locus at each stage of the pipeline) that provides a quick overview of the recovery efficiency across regions and samples.

### 2.3. Benchmarked pipelines

Among the computational pipelines that process target-capture data, we have selected HybPiper as a representative of the first family of approaches in order to provide a baseline to the benchmark. As representatives of the second family, we have picked HybPhaser and SORTER2, two tools that attempt to sort the reads according to their genome of origin. We also wanted to include PATÉ, but never managed to properly install all of its dependencies. Finally, we have added Captus (Ortiz et al., 2026), a newly developed alternative to HybPiper, which has the ability to retrieve all assembled sequences that correspond to a locus. Although this feature was designed for paralog retrieval, we aimed to evaluate how it performs in polyploids. The selected tools and their setting are described in the additional materials and methods.

### 2.3.1. Simulating a diploid-polyploid complex

To investigate how input sequences and pipeline parameters affect ohno/homoeolog recovery, we simulated nucleotide sequence data. With a grid test we assessed the joint impact of sequencing depth, reference-target divergence, number of ohno/homoeologs per taxon and divergence between ohno/homoeolog sequences. Gene trees were simulated from a published surrogate genome tree of the polyploid-rich Fumariaceae plant family that forms a near perfect polyploid series with ploidal levels ranging from 2*x* to 14*x*. A genome tree is an ultrametric multilabeled phylogeny where tips represent homoeologous subgenomes. Such tree corresponds to an ‘unfolded’ network-like species phylogeny, wherein reticulations originated from polyploidization events (Bertrand et al., 2015). Because the tree was obtained from a single marker, it is only a partial and most likely inaccurate representation of the genome evolution in this family. Yet, it serves as a plausible template for our simulation. We pruned the outgroups and removed ingroup taxa for which the whole complement of homoeologous subgenomes according to known ploidy was not recovered. The modified tree contained 36 taxa, 7 diploids, a single autopolyploid (tetraploid) and allopolyploid taxa that consist of 13 tetra-, 8 hexa-, 3 octa-, 3 deca- and one dodecaploid (see Fig. S3). It must be pointed out that our simulation template forms a perfect polyploidization series with all polyploids obtained from a combination of diploid genomes. However, because of nested polyploidizations some higher allopolyploids possess several, derived, copies of the same diploid genome. In order to test the impact of sequence divergence between subgenomes joined in polyploid genomes, we scaled the tree to depths of 0.5, 1.0, 1.5, 2.0, 3.0, 5.0, 7.0, 10.0, 20.0, 30.0, 40.0 and 50.0 Myr. From the A353 probe set, we selected *Arabidopsis thaliana* to provide ancestral exonic sequences. After removing the shortest sequences and those with ambiguous nucleotides, 333 loci remained. Each probe was translated with orfipy and we retained the longest ORFs. We employed the Kingman neutral coalescent process implemented in DendroPy (Sukumaran and Holder, 2010) (contained_coalescent_tree method) to evolve gene trees within the genome tree. The effective population size was adjusted so that for each simulated gene tree, its length corresponded to 0.01 coalescent unit. For each probe-tree length combination, we simulated a single gene tree, with one allele per subgenome. Within the exonic ancestral sequences, we inserted introns simulated as random nucleotide sequences with Biopython (Cock et al., 2009) and inserted in probes longer than 150 amino-acids (aa): ORFs were split every 225 nucleotides (nt), corresponding to 75 aa, to include a [150-200] nt long intron. For each probe, gold standard ohno/homoeolog sequences (GS) were simulated with Pyvolve (Spielman and Wilke, 2015). We evolved the ancestral exons and introns separately along the same gene tree, with two different substitution rates. For exons, gene trees in year unit were converted into substitution unit, by scaling with fixed substitution rate of 1.5 × 10⁻⁸ substitutions/site/year, derived from *Chs* and *Adh* genes in *A. thaliana* (Koch et al., 2000) and for introns, we doubled this rate. Codons in exons were simulated with the GY mechanistic codon model, with a transition:transversion ratio of 0.5. Introns were simulated with a HKY model, stationary frequencies sampled from a flat Dirichlet prior and a transition:transversion ratio of 1. From the GS, we generated synthetic 150 bp paired-end reads in fastq format with a Q30 quality score that imitate Illumina sequencing using NGSNGS (Henriksen et al., 2023) with coverage levels of 6, 10, 20, 30, 50, and 100×. Modelling short-reads directly from the simulated homoeologs ensured that each subgenome received a similar coverage. The mean probe-to-scaffold distance and the mean distance between homoeologous copies within each taxon were computed using the uncorrected (*p*) distance implemented in Goalign (Lemoine and Gascuel, 2021), which correlates well to the propensity of baits to bind to target DNA (Hedtke et al., 2013).

Because exons and introns received the same coverage, given enough reads the two regions should be co-assembled as a single locus from paired reads. We refer to this synthetic data as the *continuous* dataset. The synthetic dataset derived from A353 probes, benchmarked the pipelines in ideal conditions, that is in the absence of off-target reads and introns that could not be bridged using pair information. Yet, these settings do not mirror empirical conditions where a large proportion of probes contain long introns that produce fragmented assemblies. We tried to emulate these conditions with two additional sets of simulated data. For each tree-depth we selected 100 gene trees from the *continuous simulation*. We then simulated for each gene two 450 nt long exons for the *single-split* dataset and three exons for the *double-split* dataset. Ancestral sequences were assembled out of random codon motifs and evolved along the same gene trees as in the *continuous* simulation. These two datasets with clearly separated exons that could in theory not be concatenated, were also designed to test for the presence of chimeric sequences due to contig stitching in HybPiper and Captus.

*Simulation scoring.**—***Categorisation of the benchmarked assemblies was performed first at the scaffold level and then at the locus level. At the scaffold level, chimeric polyploid scaffolds that originated from the co-assembly of reads from distinct homoeologs were detected and filtered out with VSEARCH using the GS as reference. We reported the amount of remaining sequences as a percentage of the total pool of recovered sequences under the *non-chimeric* category. At the locus level, the surviving scaffolds were queried against the GS sequences with Magic-BLAST (Boratyn et al., 2019), turning off spliced alignments. We assigned each scaffold to the GS with the best hit score, allowing for multiple assignments if the GS hits have a tied maximum score. We established different aims for the *continuous simulation* and the *split* simulations. In the former case, the gold standard included both exons and introns evaluating the pipelines’ ability to use pair information to recover the whole loci from ‘supercontigs’. In the later case, we focused on the exons and measured the pipelines’ aptitude for recovering all exons from a given locus. Categories for each GS were established as follows: (i) **unique**, if the GS was matched with a single scaffold of at least 97% similarity and >70% of the GS length. (ii) **duplicated**, same similarity and coverage criteria as for the previous category, but the GS was matched by more than a single scaffold. (iii) **fragmented success**, if the GS was hit by several non-overlapping scaffolds which taken together have at least 97% similarity and span more than 70% of the GS length. This category corresponds to a gene that has been fragmented but still produced a total length that is exploitable in a phylogenetic analysis. (iv) **fragmented fail**, if the GS was hit by at least one scaffold but did not meet the identity or coverage thresholds adopted for the above categories. It would correspond to low identity paralogous sequences or partial recoveries unsuitable for phylogenetic inferences. (v) **missing**, if the GS fell in none of the above categories.

### 2.3.2. Empirical dataset

We assessed our pipeline on published empirical data, captured with the A353 bait set, that focused on a small group of plant species forming a polyploid series from the *Azorella* genus (Ning et al., 2026). This dataset was selected in order to demonstrate the performance of NextPyper in a setting when several probes were available at each locus. Indeed, here we could process the data with the A353 set (6-18 probes per locus) that was complemented by the Mega353 targets (17-373 probes per locus). Moreover, as many *Azorella* species were represented by multiple samples, we could evaluate how the inclusion of several accessions from the same polyploid species would improve the quality of the SAT set used by SAUTE and impact homoeolog recovery. The dataset contains selected 112 individuals from 19 species comprising diploid and allopolyploid taxa (species, subspecies, or varieties) in *Azorella* sections *Schizeilema* and *Stilbocarpa* (Apiaceae), mostly endemic to New Zealand. The taxon set included two diploid outgroups species, and within the ingroup, 2 diploids, 8 tetraploids, 7 hexaploids and one decaploid. We produced two datasets: A small set including a single individual per species except for the decaploid that was represented by two individuals, and a large set, which corresponds to 112 individuals from the original study (up to 20 individuals per species). We used the Mega353 target file as probe sequences in NextPyper. We assessed the three different modes for generating SATs for SAUTE, namely the *no-interseeds, the sister-interseeds* and the *all-interseeds*. All three were tested in the small dataset, whereas we only evaluated the first two modes in the large set due to computational constraints. Furthermore, we investigated how capping the number of sequences derived from each tribble by half the ploidal level would affect the assembly. Capping was implemented while running NextPyper with the *sister-interseeds* mode for both datasets. Finally, the small dataset allowed us to benchmark our two solutions to the tribble problem: Making the assembly more strict (by tweaking the most relevant parameters, k-mer size and the required SAT coverage), and isolating and reassembling the tribblesome components (see additional materials and methods).

Genome tree reconstruction for the small dataset is detailed in the Supplementary material. In brief, exonic alignments generated by NextPyper were filtered for sequence size (>100 nt) and number (>30 sequences). Alignments generated with MAFFT were sanitized using standard tools: We cropped poorly aligned sequence ends and removed sequences that were too divergent or too short with CIAlign (Tumescheit et al., 2022), then trimmed gappy sites with ClipKit (Steenwyk et al., 2020). Preliminary multi-labelled bifurcating gene trees (MUL-trees) were obtained with VeryFastTree (Piñeiro and Pichel, 2024). Abnormal long branches within the ingroup were detected with TreeShrink (Mai and Mirarab, 2018) and their corresponding sequences were removed from the MSAs. Alignments were split into putative paralogous groups by chopping internal branches longer than the threshold in their corresponding gene trees. Supernumerary copies were randomly discarded in order to adjust homoeologs number in each alignment to the known ploidal levels. We obtained 283 alignments containing at least 20 sequences that were longer than 100 nt. After realignment, the phasing of gene copies across loci into subgenomes was performed with the homologizer method (Freyman et al., 2023) in RevBayes (Höhna et al., 2016). From the phased alignments, the final MUL-trees were constructed with IQ-TREE 2 (Minh et al. 2020). The subgenome tree was inferred with ASTRAL-Pro 3 (Zhang et al., 2025). We calculated both the number of concordant and discordant bipartitions on each node of the subgenome tree and used a minimum bootstrap threshold of 50% to keep only well supported nodes for conflict evaluation. We visualized concordance and conflict with phypartspiecharts.py and minorityreport.py (https://github.com/mossmatters/phyloscripts).

## 3. Results

We benchmarked NextPyper along HybPiper, Captus, HybPhaser and SORTER2 against a collection of synthetic reads and applied our methods to an empirical dataset.

### 3.1.1. Synthetic datasets without large introns

We explored the interaction of read coverage, sequence divergence between homoeologs and target to probe genetic distance on the recovery rate. Categorisation proceeded in two steps. First as a scaffold-centric assessment: We identified chimeric sequences that have originated from the co-assembly of several homoeologs. The *non-chimera* category represents the proportion of scaffolds not recognised as chimeric. The second step was centered on the gold standard sequences: It assigned non-chimeric scaffolds to the GS copies from which reads have been simulated. Gene copies were then categorised as *unique*, *duplicated*, *fragmented success*, *fragmented fail* or *missing*.

We are showing line plots for four tree-depths (1, 3, 10 and 30 Myr) for the *continuous* locus setting. The line plots for the remaining tree depths can be found in the supplementary material together with the plots including a one-split and two-split simulations.

Genes included in the *duplicated* category originated mostly from SORTER2, because the pipeline proceeds with the allele phasing step even in the absence of heterozygous sites, thus producing two identical alleles. Consequently, when interpreting the amount of *unique* gene, which shows the highest quality recovery, a fair comparison of SORTER2 with the other pipelines would sum its *unique* and *duplicated* values. In general, with increasing coverage, all the pipelines successfully recovered a higher proportion of homoeologs (*missing + fragmented fail* decreased), although there were a few instances where the converse was observed, particularly at low tree depths and higher ploidies. NextPyper managed to recover the largest number of full-length sequences as demonstrated by the low amount of *fragmented fail* genes at read coverage above 20× at any tree-depth. The grid test across ploidal levels and read coverage offers a synoptic perspective on the performances of each tool with variable tree-depth (see supplementary Figs. 7-10). There, we present the sum of the successful categories (*unique*, *duplicated*, *fragmented success*) as a percentage of the total gene copies in each ploidy group.

*Shallow tree-depth (Fig. 2).—*The lowest tree-depth (0.5 Myr) models allopolyploid swarms where distinct diploid species hybridise within a single population to produce triploids and then cross with these triploid to generate tetraploids etc, in a process called cascading polyploidy elevation (Moritz and Be 2011), where variation between ohno/homoeolog copies is on par with allelic divergence. The rate of *chimeras* was very low throughout, partially reflecting our inability to identify chimeric sequences in the near-absence of differences between subgenomes. Recovery of *unique* sequences was generally low, but steadily increased with additional reads. At lowest read coverage (6×, 10×), SORTER2 dominated with about 40% of recovery for the most relevant categories (*unique* + *duplicated*), and phasing up to a remarkably 38% of dodecaploids at 6× (Fig. 9), but its performance degraded sharply with additional data, falling to 25.6% at 100× as small fragments proliferated (Fig. 2). This indicates that the low-coverage successes were hiding chimeric scaffolds and that chimera detection fails at this tree depth. NextPyper and Captus harboured the highest level of missing data as they did not report as many small fragments (*fragmented fail*) as the other tools. NextPyper was the second best tool, managing at 100× to recover 57.9% of sequences in 4*x* and 26.2% in 12*x*. HybPiper fared the worst overall, never exceeding 20% recovery, even in diploids at the highest coverage.

**Fig. 2.**
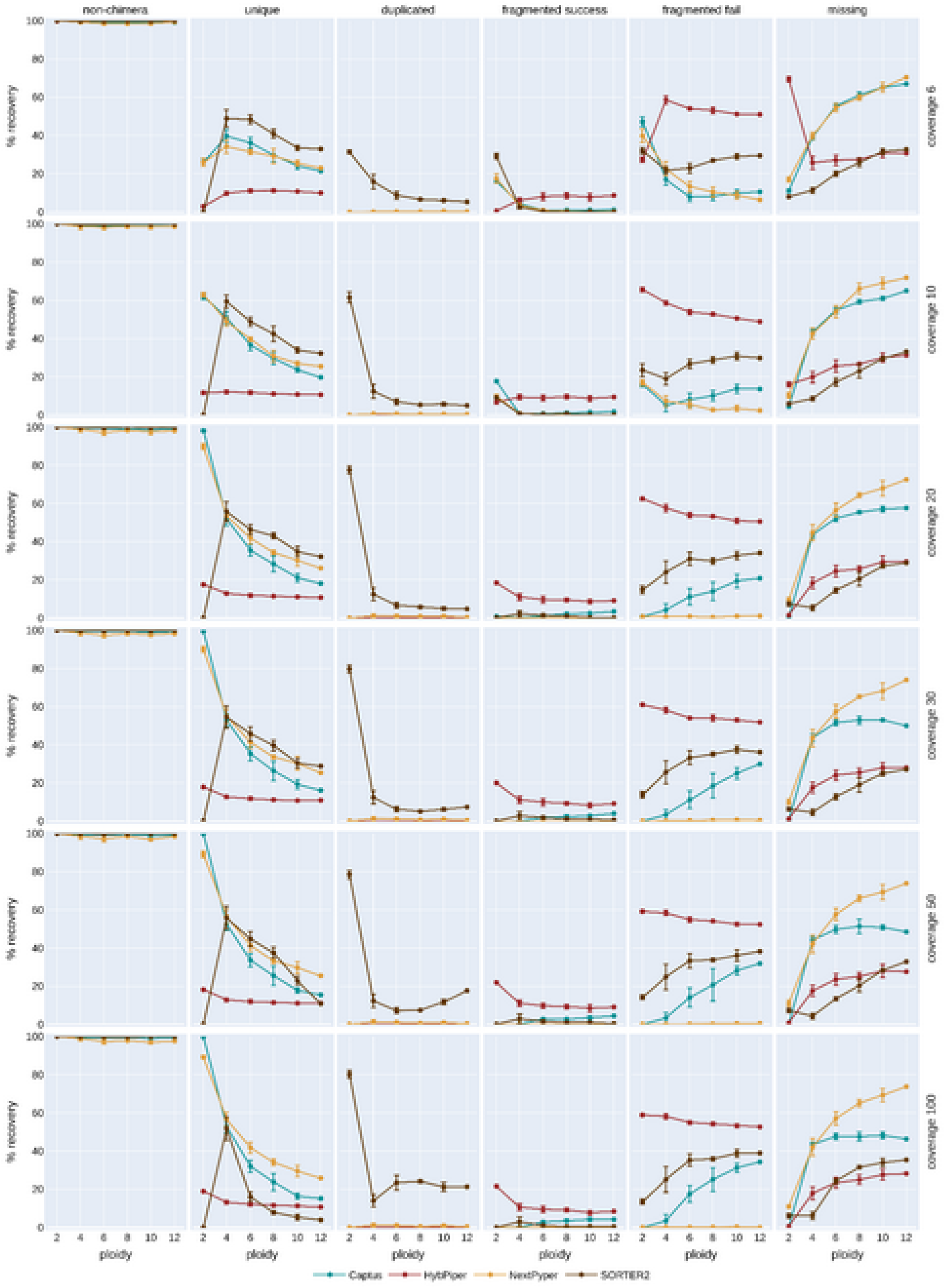
Simulation results for the benchmarked pipelines at a shallow tree-depth of 0.5 Myr for the continuous dataset. The mean probe to sequence *p*-distance was 0.9955 (SD = 0.0047). Percentage recovery with standard deviation is reported for each ploidy across different read coverage levels. The first *non-chimera* category reports the amount of surviving scaffolds after the VSEARCH chimera filtering step. The remaining categories compute the percentage of recovered loci, given the surviving scaffolds. Loci are categorized as *unique*, *duplicated, fragmented success*, *fragmented fail* and *missing* according to how they are matched by the scaffolds in Magic-BLAST. See the main text for a description of the categories. Alt text: Simulation results for the benchmarked pipelines at a shallow tree-depth of 0.5 Myr for the continuous dataset. Percentage recovery with standard deviation is reported for each ploidy across different read coverage levels.

*Low tree-depths (1.0, 1.5, 3.0 Myr) (Fig. 3 and Figs. S4, S5).—*These settings model neopolyploids, where subgenome divergence barely exceeds allelic divergence and read linkage information for phasing ohno/homoeologs is still scarce. The increased amount of chimeric sequences is explained by a detection bias: Higher sequence divergence adds variants that inform the chimera detection algorithm, decreasing the rate of false negatives. NextPyper was the most prone to produce chimeric sequences up to 50% in 12*x*, with little change with coverage, largely because NextPyper recovered many more full length loci than the competition, which instead tended to produce in polyploids highly fragmented, chimera-free but phylogenetically unexploitable assemblies (see *fragmented fail* in Fig. 3). At the lowest read depth only SORTER2 achieved non-marginal recovery with 43.2% of 4*x* and 18.6% of 12*x*. Although all methods benefited from higher coverage NextPyper showed the largest gain, assembling 81.2% of 4*x* and 50.7% of 12*x* at 100×*x*, mostly as *unique* sequences. SORTER2 was second in terms of overall performance. Recovery of higher ploidy sequences (6*x* and above) attained a plateau at 20× for all pipelines except NextPyper, whose recovery rate kept improving with read coverage at all ploidal levels across all tested tree-depths.

**Fig. 3.**
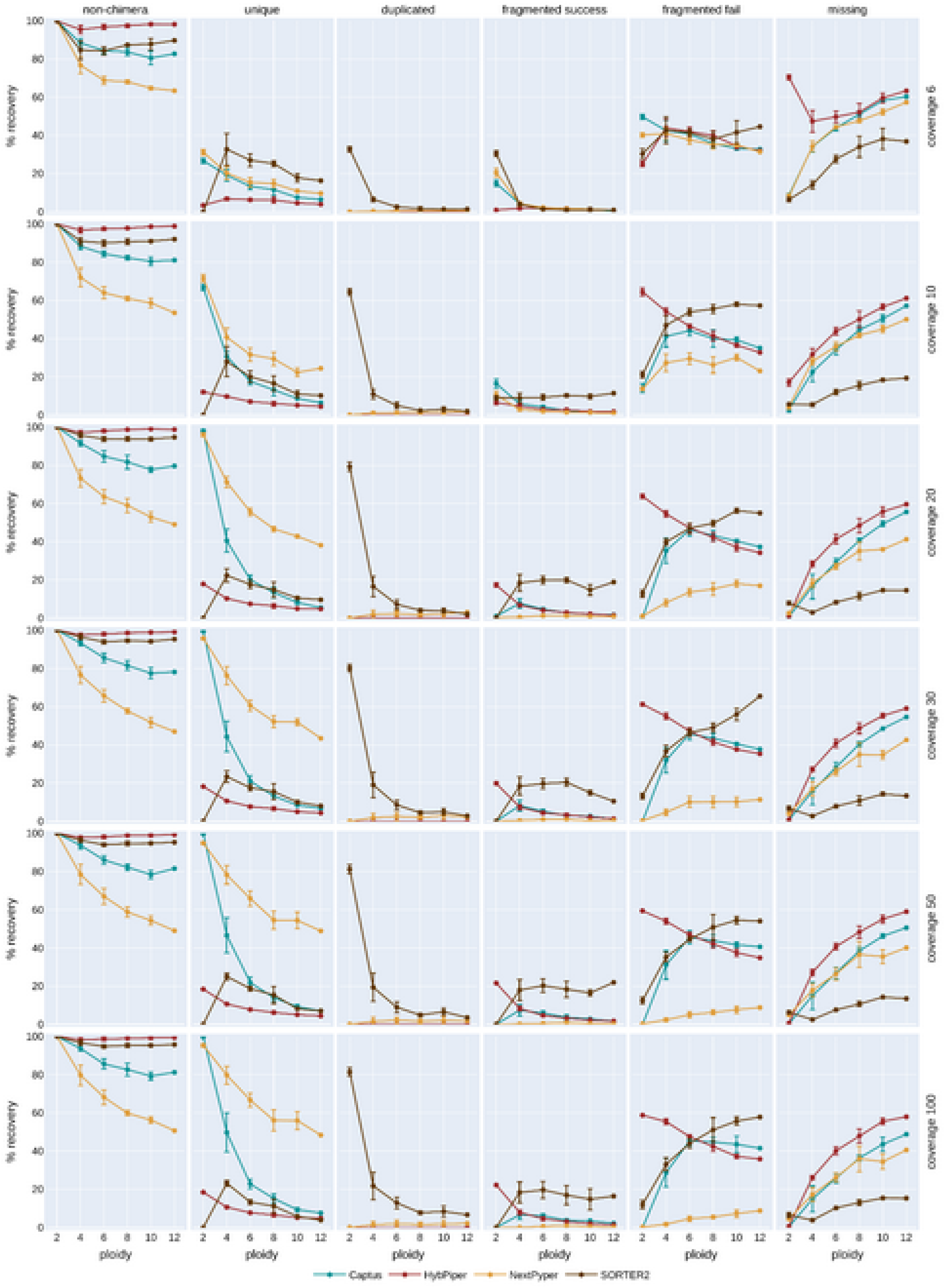
Simulation results for the benchmarked pipelines at a tree-depth of 3.0 Myr. The mean probe to sequence *p*-distance was 0.9729 (SD = 0.0114) (see Fig. 2 for details). Alt text: Simulation results for the benchmarked pipelines at a shallow tree-depth of 3.0 Myr for the continuous dataset. Percentage recovery with standard deviation is reported for each ploidy across different read coverage levels.

*Intermediate tree-depths (5.0, 7.0, 10.0, 15.0 Myr) (Fig. 4 and Figs. S6-8).—*Here, we modelled mesopolyploids whose homoeologous chromosomes are already differentiated either through hybridisation of divergent parents or sufficient post-polyploidization divergence. Copy separation was correlated with subgenome differentiation and the length of the marker. The prominent effect of the tree topology on the recovery rate was apparent from the rising homoeolog divergence compared to previous tree-depths, and pipelines responded differently to it, with SORTER the most affected (large variation in *unique/duplicated*) and HybPiper the least, in accordance with its overall poor performance. At coverage of 10× and above, NextPyper had the highest recovery of *unique* copies in polyploids, exceeding 80% at 30× and higher, for trees deeper than 7.0 Myr (Fig. 4 and Figs. S7-8), and its chimeric rate (very high at shallower tree depths), given enough coverage, dropped below 25% on par with the other pipelines (e.g., above 10× in Fig. 4). Similarly to the *low tree-depths* simulations, Captus’ rate of chimeric sequences did not improve with additional reads. Interestingly, at coverage above 10×, Captus managed a near comprehensive assembly of all diploid sequences, even for the seven shortest that always resisted NextPyper across all read coverages and tree-depths. SORTER2 remained best at the lowest coverage and assembled more than 50% of copies at all ploidal levels above 7.0 Myr and 10×. NextPyper led in overall recovery for polyploids at any tree-depth when coverage reached 20×. Captus had a disconcerting low copy recovery for ploidal levels above 6*x*, until the tree-depth reached 15.0 Myr and coverage 50×, its tipping point for recovering at least 50% of copies across all ploidies. HybPhaser recovery rate, only benchmarked at coverage 100× for the 10.0 Myr tree-depth, perfectly mirrored HybPiper’s performance.

**Fig. 4.**
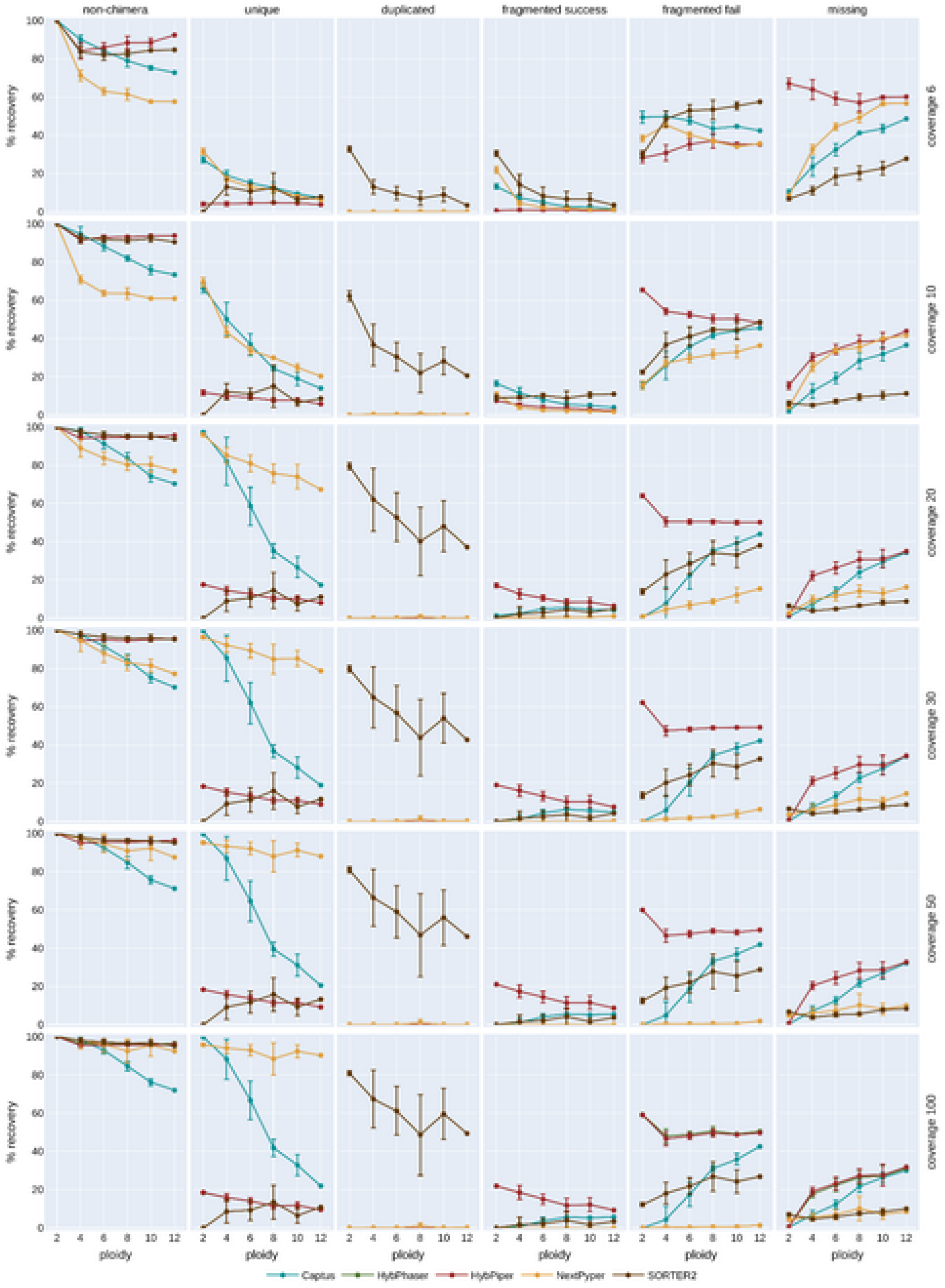
Simulation results for the benchmarked pipelines at a tree-depth of 10.0 Myr. The mean probe to sequence *p*-distance was 0.9128 (SD = 0.0216). Notice that this plot contains HybPhaser for the 100× coverage (see Fig. 2 for details). Alt text: Simulation results for the benchmarked pipelines at a shallow tree-depth of 10.0 Myr for the continuous dataset. Percentage recovery with standard deviation is reported for each ploidy across different read coverage levels.

*High tree-depths (20.0, 30.0 Myr) (Figs. 5 and S9).—*With subgenomes well differentiated, all methods kept chimeric sequences below 15% above 20× coverage and recovered most copies, with the exception of HybPiper, which systematically failed to assemble full-length genes. At optimal conditions (30.0 Myr and coverage 100×), Captus, SORTER2 and NextPyper successfully assembled 88.1, 83.6 and 91.0% of dodecaploid homoeologs, respectively.

**Fig. 5.**
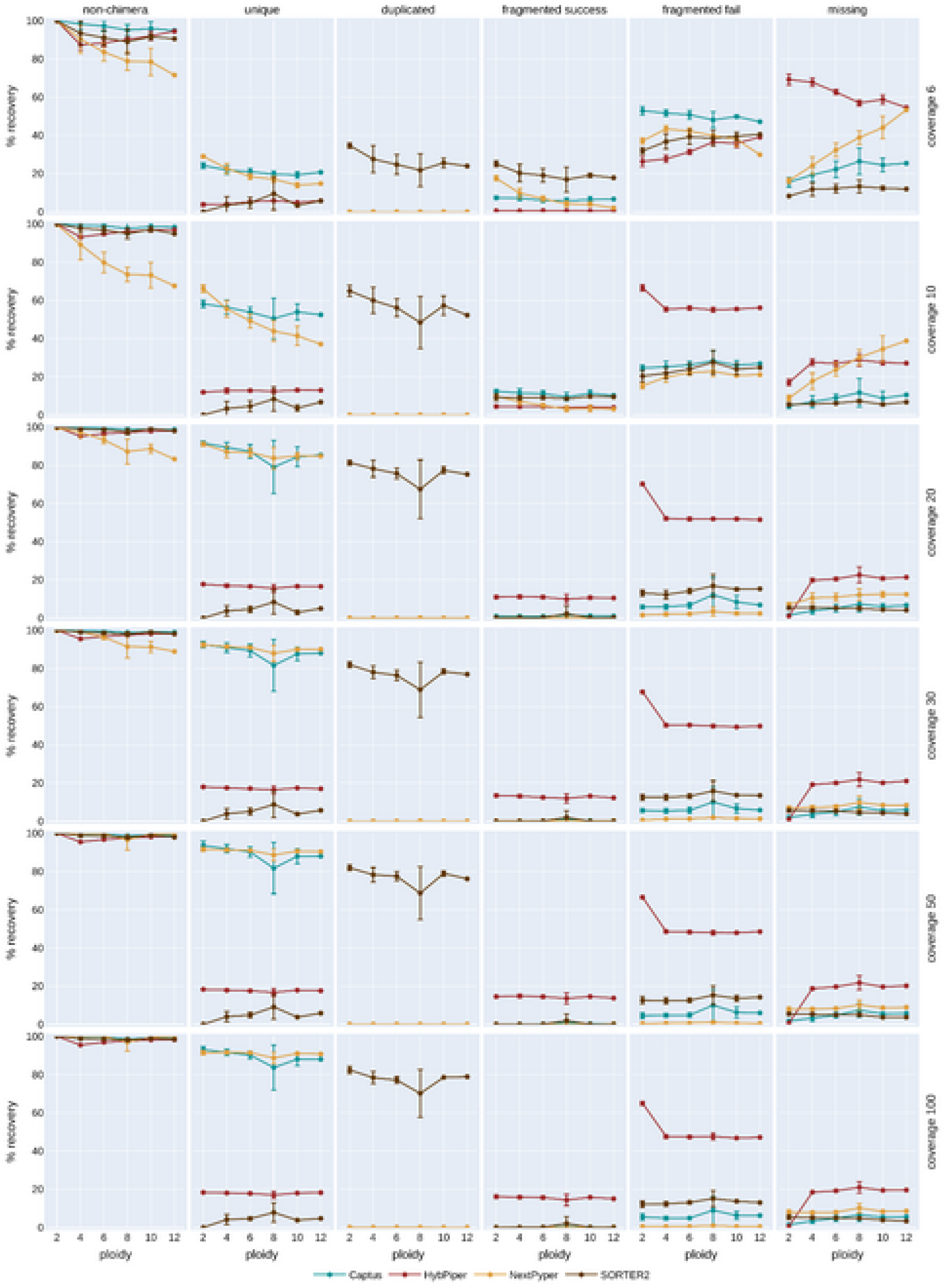
Simulation results for the benchmarked pipelines at a tree-depth of 30.0 Myr for the continuous dataset. The mean probe to sequence *p*-distance was 0.7665 (SD = 0.0280) (see Fig. 3 for details). Alt text: Simulation results for the benchmarked pipelines at a shallow tree-depth of 30.0 Myr for the continuous dataset. Percentage recovery with standard deviation is reported for each ploidy across different read coverage levels.

*Very high tree-depths (40.0, 50.0 Myr) (Figs. S10-11).—*Here we modeled paleopolyploids with fully differentiated subgenomes. All pipelines showed performance drops compared to the previous depths, either struggling to assemble full-length genes (mostly Captus), missing them entirely (mostly HybPiper, SORTER2, NextPyper) or both. NextPyper still outperformed the others in terms of successful gene assembly (see heatmaps). We attribute the general recovery decrease to the pipelines’built-in filtering steps based on probe/scaffold comparison designed to discriminate bona fide contigs. Despite using permissive filtering settings, we posit the probe to sequence similarity was too low to retain the complete set of reads or contigs even in this noise-free dataset.

#### 3.1.2. Splitted synthetic datasets

Since we excluded faster evolving introns, compared to the previous simulation, we expected a drop in pipelines’ performance as the result of overall lower substitution rates. Because the pipelines lacked information to link exons from the same gene into a full-length gene model, successful assemblies should be assigned to the *fragmented success* category.

We tested Captus ability to stitch contigs with Scipio (Hatje et al., 2011) to obtain full-length CDS for each gene. Captus produced unacceptable levels of chimeric scaffolds (over 50% for 6*x* and above) across the parameter space that did not improve with larger coverage (data not shown). Usually, probes used in target capture studies are derived from outgroup taxa, making all homoeologs in the study group evolutionary equidistant to the probes. Thus, the similarity-based ordering of non-overlapping contigs (Keller et al., 2008), results in random concatenations of exons from different homoeologs. Likewise, stitching dramatically increased HybPiper’s chimeric rate to 40-60% in all polyploids (data not shown). Consequently, we analysed the new synthetic datasets disabling the stitching functions of Captus and HybPiper.

Overall, these two additional simulations showed similar trends, differing mainly in the higher standard deviation observed in the *double-split* dataset, of the *fragmented fail* and *missing* categories. This is a consequence of our scoring scheme: All exons from a given gene share the same length and have evolved under the same substitution rate, along the same tree, which translates into similar recovery probabilities. Thus, the probability of missing at least one exon, which suffices to reclassify a gene from *fragmented success* to *fragmented fail*, increases in the *double-split* data compared with the *single-split*, driving the added variance. However, the probability of failure depends on the subgenome tree topology and thus is not identical for all homoeologs.

HybPiper demonstrated an elevated chimeric rate and, suspiciously, managed to assemble *unique* genes in polyploids, when it should have retrieved several unstitched ‘paralogs’. We conjecture that contig recovery was too low, resulting in the fusion of unrelated exons that increased the chimeric rate. Genes from the *unique* category were either *bona fide* sequences that were correctly assembled due to a recovery bias for some gene copies, or false negatives arising from too little sequence variation between the homoeologous exons which could have informed the chimera detection.

Contrary to the *continuous simulation*, NextPyper was not the most effective tool at shallow and low tree-depth and was outmatched by Captus at 0.5 Myr and SORTER2 at 1.0 Myr and 1.5 Myr, whereas it proved to be the most effective at 3.0 Myr (Figs S12-15 for *single-split*, S23-26 for *double-split*). However, because Captus’ and SORTER2’s success rates declined with increasing read coverage, with *fragmented success* transferred into *fragmented fail*, we suspect low read diversity artificially boosted the overall achievement at these tree-depths due to undetected chimeras. We must underline that because of the lower substitution rates used in these simulations, we cannot directly compare their tree-depths against the *continuous simulation*.

At intermediate tree-depths (3.0-15.0 Myr, Figs S15-19 for *single-split*, S26-30 for *double-split*) NextPyper outperformed the competition at 20× coverage and above, reaching a 90% dodecaploid recovery (100×, 10.0 Myr) in both datasets, compared to 60% and 50% for SORTER2 and only 10% and <5% for Captus in single and *double-split* data respectively. As observed previously, for high tree-depths (20.0, 30.0 Myr, Figs S20-21 for *single-split*, S32-33 for *double-split*) most polyploid copies were perfectly recovered given sufficient read coverage (30× and above) by NextPyper and SORTER2. Also noteworthy was Captus’ drop in performance with additional splits,assembling fewer homoeologs and with higher variance. Moreover, Captus’ struggle in assembling octaploids was surprising since at large tree-depths homoeologs were sufficiently distinct to be perfectly recovered by NextPyper and SORTER2.

At very high tree-depths (40.0, 50.0 Myr, Figs S22-23 for *single-split*, S34-35 for *double-split*), performance dropped as in the continuous datasets. NextPyper reached a plateau at ∼40% (single-split) and ∼35% (double-split) of *fragmented success* genes across all ploidies at 30× coverage. Most of the genes were transferred to the *fragmented fail* category, an effect we attribute to miniprot filtering, where a single exon, too dissimilar to its probe, rejects the whole gene as too fragmented. Captus’ recovery, which was close to NextPyper’s in the *single-split* simulation, plummeted below 1% across all ploidies in *double-split* data, without a noticeable rise in chimeric sequences or *fragmented fail* genes. At closer inspection, we found that even though MEGAHIT managed to assemble all exons in homoeologs, and despite the mean sequence to probe similarity was still above the 60% retention criterion, Scipio similarity filter discarded so many contigs that not a single gene was covered >70%, explaining why the *fragmented succes*s category was empty.

### 3.2. Subgenome divergence drives sequence recovery

The effect of homoeolog similarity on the recovery rate was visualised on a scatter plot (Fig. 6) that for each polyploid represents the recovery rate (sum of the successful categories as a percentage of the total number of simulated homoeologs in the individual) in ideal condition (100× coverage) at every tree-depth. The plot demonstrates a clear correlation between higher recovery and increased homoeolog differentiation in all pipelines. For HybPiper, recovery was constant and low across ploidies at a given tree-depth, although it increased when homoeolog similarity dropped below 95%. At similarities above 99%, Captus, HybPiper and SORTER2 recovered a majority of copies only in tetraploids. More than 50% of hexaploids were obtained at <90% similarity by Captus and at <92% by SORTER2, whereas such levels were achieved already at <98% by NextPyper. Higher-level ploidies followed a similar trend: Octaploids and decaploids and the unique dodecaploid individual, taken together, were resolved in majority at <85%, <90%, <95% similarity by Captus, SORTER2 and NextPyper respectively. This plot demonstrates that at high coverage, the main driver of homoeolog recovery was not ploidy but the amount of sequence divergence between copies.

**Fig. 6.**
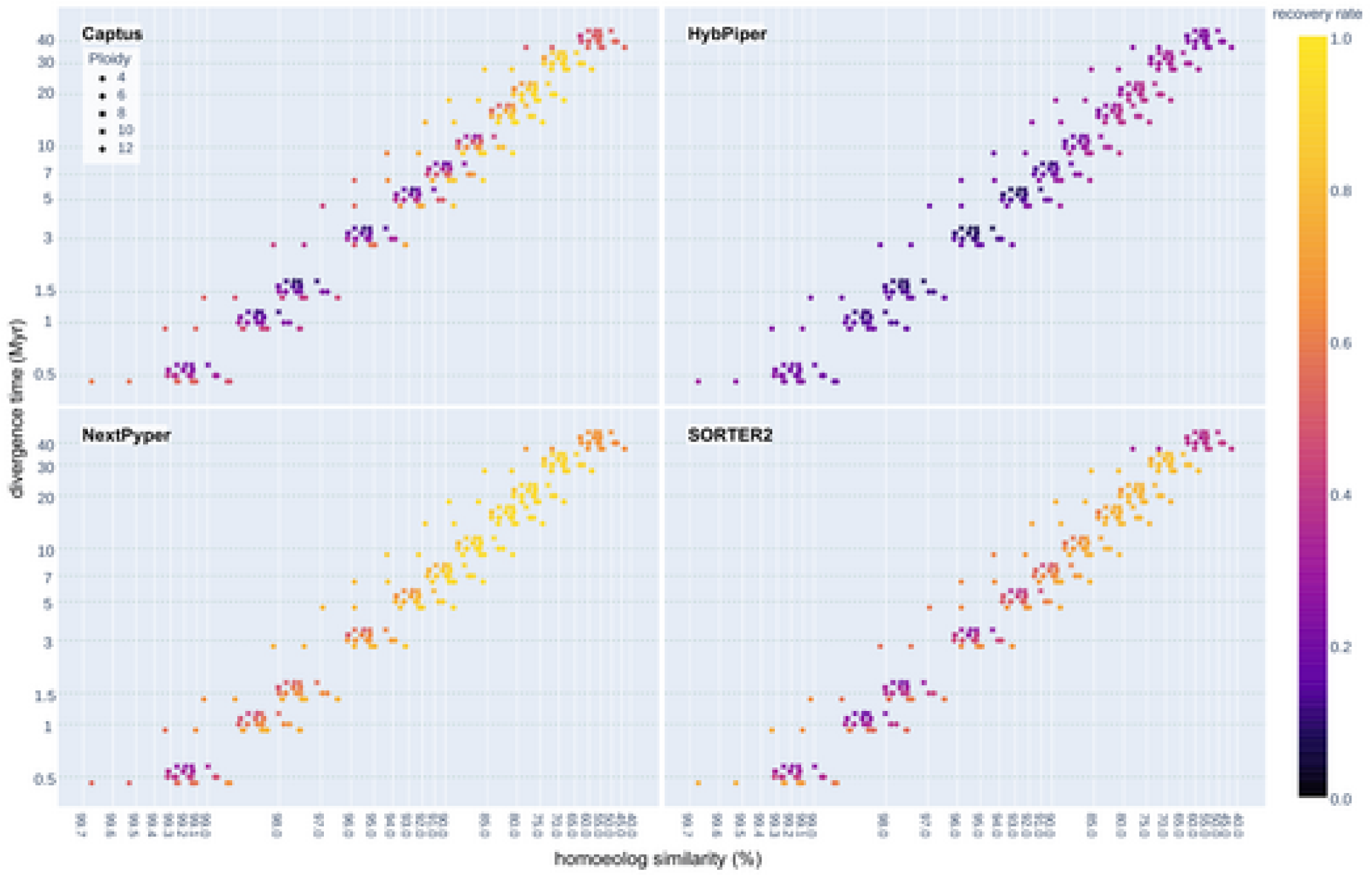
Scatter plot showing the effect of homoeologs similarity on the recovery rate for four benchmarked pipelines at maximum coverage (100×). Recovery is computed as the ratio of the loci included in successful categories (*unique*, *duplicated*, *fragmented success*) over the total number of loci. Ploidies are visualized with different symbols. In order to mitigate overlap, the data points are slightly offset below and above the horizontal lines representing divergence time. Similarity was computed from the *p*-distance. Alt text: Scatter plot showing the effect of homoeologs similarity on the recovery rate for four benchmarked pipelines at maximum coverage (100×).

We computed the Pearson’s *r* between locus length and NextPyper recovery rate for the dodecaploid accession across all simulated read coverages and tree depths (Table S9). Two opposite trends were at play: Firstly, at lower read coverage, we observed a negative correlation, which is expected as more fragmented assemblies are obtained with fewer available reads. Secondly, shorter loci were better assembled than longer ones for tree depths below 7 Myr. This might be a genuine behavior or a methodological bias, due to our propensity to better detect misassemblies in longer sequences, especially when few SNPs are present as it is the case at shallow depths. Given sufficient coverage (>30×), the tendency started to revert at 7 Myr, and in deeper trees we obtained high correlations between locus length and recovery rates.

### 3.3. Empirical datasets

Simulations demonstrated a clear advantage for NextPyper compared to alternative pipelines for recovering homoeologs in higher-level polyploids, i.e., above tetraploidy, given sufficient read coverage. Yet, we ought to test whether this efficacy was transposable to empirical data. The *Azorella* dataset offered several key advantages: In addition to including many hexaploids and one decaploid species, it features a high read complexity that produced quantities of tribbles that we failed to replicate in our simulations. Finally, because of the sheer number of sequenced individuals (112), the *Azorella* dataset could allow us to investigate the effect of SATs from multiple closely related samples on homoeolog recovery.

#### 3.3.1. Effect of additional seeds

*Sister-interseeds* and *all-interseeds* modes produced very similar assemblies overall, including tribble metrics (Table 1). With additional seeds, the number and length of sequences and the number of recovered loci increased slightly overall, at the expense of creating tribbles. Due to the high similarity between samples, the sister-interseeds mode already included all seeds from all the ingroup samples, rendering the further expansion to all-interseeds (effectively adding the outgroup seeds) with a negligible effect. It is likely that because of their larger genetic distance, the outgroup sequence had insignificant effects on the ingroup assemblies. Assembly metrics showed the largest increase when individual seeds were supplemented by those from additional individuals, i.e., the transition from *no-interseeds* to *sister-interseeds* boosted the overall number of recovered loci, N50 and the total number of assembled sequences, at the cost of adding tribbles. The largest improvement was obtained for the tetraploid accession A_schizeilema_Gia, which gained the most loci (+15) and sequences (+80), while the decaploid Azcolensoi_MauB10 had the largestN50 increase (+120). Granted, there are a couple of caveats to take into account: more fragmented assemblies would multiply the number of scaffolds, whereas co-assembly of homoeologs or paralogs could raise the N50.

**Table 1.** NextPyper sequence recovery with different seed selection strategies performed on the *Azorella* empirical dataset. See Ning et al. 2026 for a description of the samples. The *no-interseeds* strategy only uses the native sequences generated by MetaSPAdes during SAUTE assembly. The *sister-interseeds* approach augments the native set with complementary seeds from the most similar accessions, whereas in all-interseeds mode, NextPyper collects complementary seeds across the whole dataset. For each sample/strategy combination, we report the total number of sequences produced by the pipeline, their N50, the number of recovered loci, the number of loci affected by tribbles and the total number of tribbles.

|  | no-interseeds |  |  |  |  | sister-interseeds |  |  |  |  | all-interseeds |  |  |  |  |
| sample | # seqs | N50 | # loci | # tribble loci | # total tribbles | # seqs | N50 | # loci | # tribble loci | # total tribbles | # seqs | N50 | # loci | # tribble loci | # total tribbles |
|---|---|---|---|---|---|---|---|---|---|---|---|---|---|---|---|
| Azburkartii_NYBG2434 (2*x*) | 817 | 1064 | 319 | 1 | 2 | 895 | 1050 | 327 | 2 | 3 | 885 | 1052 | 325 | 2 | 3 |
| Azlycopodioides_NYBG2433 (2*x*) | 635 | 1305 | 288 | 0 | 0 | 637 | 1305 | 288 | 0 | 0 | 716 | 1284 | 294 | 0 | 0 |
| Azranunculus_NYBG2447 (2*x*) | 452 | 506 | 253 | 0 | 0 | 446 | 524 | 247 | 0 | 0 | 466 | 517 | 251 | 0 | 0 |
| Azallanii_HikA1 (4*x*) | 1204 | 1052 | 336 | 0 | 0 | 1313 | 1089 | 337 | 3 | 3 | 1321 | 1092 | 338 | 3 | 3 |
| Azcyanopetala_Bro1 (4*x*) | 1235 | 999 | 336 | 1 | 1 | 1349 | 1047 | 342 | 1 | 1 | 1360 | 1047 | 342 | 1 | 1 |
| Azexigua_Dun1 (4*x*) | 994 | 1215 | 306 | 1 | 1 | 1091 | 1267 | 314 | 2 | 3 | 1119 | 1267 | 315 | 2 | 4 |
| Azfragosea_CANB797854 (4*x*) | 974 | 697 | 320 | 0 | 0 | 1057 | 728 | 327 | 0 | 0 | 1082 | 722 | 328 | 0 | 0 |
| Azhydrocotyloides_Dob6 (4*x*) | 1161 | 1084 | 334 | 1 | 1 | 1275 | 1132 | 337 | 0 | 0 | 1286 | 1131 | 337 | 0 | 0 |
| Azroughii_CHR617267 (4*x*) | 1066 | 1158 | 328 | 1 | 1 | 1138 | 1190 | 330 | 1 | 4 | 1161 | 1189 | 333 | 1 | 4 |
| Azschizeilema_Gia (4*x*) | 783 | 1415 | 294 | 0 | 0 | 863 | 1415 | 309 | 0 | 0 | 879 | 1414 | 312 | 0 | 0 |
| Azcockaynei_Man1 (6*x*) | 1760 | 1054 | 332 | 3 | 3 | 1813 | 1127 | 338 | 4 | 5 | 1798 | 1125 | 338 | 5 | 7 |
| Azhookeri_AK351327A (6*x*) | 1153 | 764 | 307 | 0 | 0 | 1325 | 812 | 317 | 2 | 4 | 1341 | 815 | 318 | 2 | 4 |
| Azlyallii_CHR542359 (6*x*) | 1244 | 1074 | 330 | 0 | 0 | 1391 | 1088 | 340 | 0 | 0 | 1407 | 1083 | 342 | 0 | 0 |
| Aznitens_Wai4 (6*x*) | 1597 | 1049 | 330 | 1 | 1 | 1739 | 1086 | 335 | 2 | 2 | 1750 | 1086 | 335 | 1 | 1 |
| Azpallida_Bro4 (6*x*) | 1065 | 1234 | 318 | 2 | 2 | 1236 | 1260 | 326 | 4 | 4 | 1270 | 1251 | 327 | 3 | 3 |
| Azpolaris_End2 (6*x*) | 1225 | 1172 | 323 | 1 | 1 | 1394 | 1179 | 333 | 0 | 0 | 1405 | 1176 | 332 | 0 | 0 |
| Azrobusta_CHR617278 (6*x*) | 1030 | 728 | 308 | 0 | 0 | 1119 | 768 | 313 | 1 | 1 | 1153 | 768 | 320 | 1 | 1 |
| Azcolensoi_MauB1 (10*x*) | 1966 | 1093 | 327 | 1 | 1 | 1995 | 1183 | 327 | 8 | 13 | 2013 | 1179 | 329 | 8 | 12 |
| Azcolensoi_MauB10 (10*x*) | 1858 | 1108 | 321 | 6 | 6 | 1788 | 1228 | 328 | 11 | 17 | 1826 | 1218 | 328 | 10 | 18 |
| Hydrocotyle_outgroup (2*x*) | 1731 | 912 | 318 | 2 | 2 | 1792 | 906 | 316 | 1 | 1 | 1766 | 912 | 316 | 1 | 1 |

#### 3.3.2. Trouble with tribbles

Tribbles, a major source of chimeric sequences, were observed at greater frequency in higher ploidies (especially in one decaploid). The use of interseeds increased both the number of tribblesome loci and their total amount. We report our results of the effect of reassembly in Table S10. Raising the required SAT coverage from 20% to the 50% (Table S10A vs S10B) reduced tribbles dramatically, at the cost of losing low-depth, fragmented loci (fewer recovered sequences, higher N50), indicating that a higher threshold is effective to tackle graph complexity. We found that isolating and reassembling the tribblesome loci had a positive effect on tribble resolution, even when applying the same parameters used in the initial assembly (Table S10D vs S10B). We also tested varying the primary k-mer size at reassembly (relative to the initial assembly) and found that decreasing it by 70% helped resolve more tribbles (data not shown). Finally, to maximize probe recovery, we set the initial assembly with a lower SAT coverage threshold, while performing the reassembly with the more stringent values aforementioned. This strategy not only kept most of the originally recovered loci (Table S10C vs S10A), but also was the most effective at tribble resolution.

#### 3.3.3. Effect of additional individuals and ploidy capping

Using the *sister-interseeds* approach, we also compared the recovery when analyzing the full complement of 112 individuals across 19 species (Table S11). Surprisingly, changes appeared to be stochastic with additional SATs being beneficial for some species and detrimental for others. Overall, the effect was marginal. Whether this result generalizes to datasets with more divergent species requires further investigation.

We analyzed the impact of capping the number of variants generated from single components by SAUTE to samples’ ploidal levels. (Table S12). Capping decreased performance, produced fewer sequences and recovered fewer loci, though a slightly higher N50 suggests that fewer of the short sequences persisted in the final sequence set. Tribble metrics were essentially unaffected. We conjecture that because capping with 2*n* ploidy level selects for each component the first *n* variants with the highest k-mer coverage, it preferentially retains allelic variants of homoeologs with higher bait affinity, discarding genuine, lower coverage homoeologs in the process.

#### 3.3.4. Azorella subgenome tree

We processed the exonic alignments generated by NextPyper (with default settings) for the small *Azorella* dataset with alignment sanitizing tools and built a subgenome tree, where allopolyploids are represented by multiple subgenomes that cluster with their respective potential progenitors (Fig. 7). Local posterior probabilities reported by ASTRAL-Pro, displayed large variation across the tree with many internal branches endowed with negligible support. Bipartition analysis using PhyParts revealed large incongruence among genes supporting relationships of diploids and allopolyploid subgenomes. The low amount of phylogenetic signal could be attributed to the exonic nature of the aligned sequences, highly conserved due to functional constraints. Using ‘supercontig’ data would certainly improve the tree in terms of support and resolution, but at the cost of additional sequence postprocessing: Exon flanking regions tend to assemble off-target reads that need to be filtered away, while attempting to preserve bona fide ‘splash’ data. We interpret the large amount of discordance as mainly resulting from misidentified homoeologs: Before subgenome phasing we had to downsize the alignments in order to only retain the number of copies for each taxon compatible with its ploidy. Yet, we did not attempt to pinpoint the origin of supernumerary sequences, which could have been allelic variants or paralogs, and instead randomly reduced the sequence set. Consequently, homologizer could have associated genuine homoeologs with spurious sequences during subgenome phasing. Gene mis-assignment could be mitigated by improving sequence filtering prior to phasing, i.e., by using read coverage for distinguishing alleles and applying more stringent length filters to remove paralogs. Moreover, a higher maximum posteriori threshold for filtering spurious assignments could reduce phylogenetic noise coming from uncertain phasing. In addition to these technical challenges, the subgenome relationship could have been obscured by conflicting signals from ILS as expected in insular species radiation, and the introgression signal that was inferred in this dataset (Ning et al. 2026). It should be noted that homologizer does not take ILS into account during homoeolog phasing (Freyman et al., 2023).

**Fig. 7.**
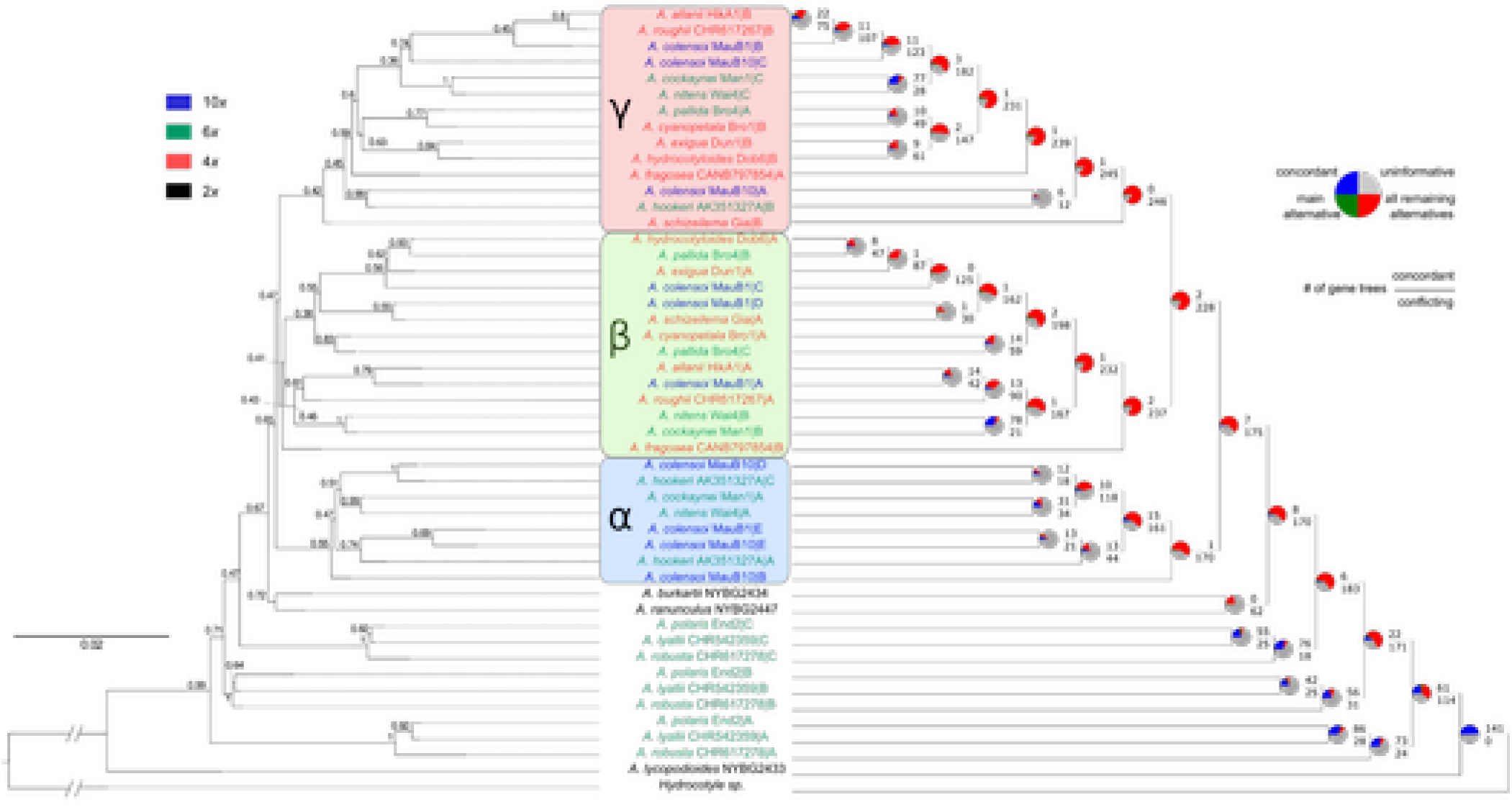
ASTRAL-Pro 3 subgenome tree for the *Azorella* phylogenomic analysis based on the A353 universal set. The left-hand side represents the tree with branch lengths in substitution-per-site units and indicates the Astral posterior probability above the branches. The right-hand side focuses on the tree’s topology. The number of gene trees concordant/conflicting with a given node are depicted next to it. Pie charts display the output of PhyParts, in terms of percentage of concordant gene trees, percentage in the top alternative bipartition, other conflicting topologies, and uninformative genes. We assigned the homoeologous subgenomes to three monophyletic groups (α, β, γ). Alt text: ASTRAL-Pro 3 subgenome tree for the Azorella phylogenomic analysis annotated with ASTRAL branch support and subgenome tree/gene trees conflict.

The original publication of the *Azorella* dataset included a large array of phylogenetic analysis using target-capture data (i.e., ASTRAL species tree, SNaQ network; Solís-Lemus et al. 2017, SplitsTree network; Huson and Bryant 2006, cloudogram of SNAPP Trees; Bryant et al. 2012), all based on HybPiper’s supercontigs. A SNaQ hybrid network was estimated using a method that takes into account incomplete lineage sorting (ILS) and gene flow, from the loci gene trees. Despite obvious resemblance, a hybrid network is a rough approximation of a polyploid network and, conceptually, a very different object: Its reticulation nodes represent introgressed genome fractions rather than the combination of two complete evolutionary histories (Rothfels, 2021), and it is unclear how it would apprehend polyploid complexes, where lower-ploidy polyploids serve as progenitors to higher ploidy taxa. Consequently, allopolyploid parentage was best suggested by the cloudogram produced from biallelic SNPs extracted from target-capture data, despite that it represented a mix of paralogous and homoeologous discordant signals. In contrast, NextPyper data achieved an unprecedented resolution in this clade, unveiling the majority of polyploidization events. Yet, we highlight that this phylogeny solely illustrates the pipeline performance, and does not represent a definitive reconstruction of the polyploid species relationships. Indeed, further work is required to identify potential bias, unveil the causes of gene trees/species tree discordance, integrate genome size data and refine subgenome assignment by including additional accessions. With this disclaimer aside, the subgenome tree revealed the allopolyploid origin of all polyploids (Fig. 7). The hexaploids *A. polaris*, *A. lyallii* and *A. robusta* were associated within three distinct monophyletic groups, and remarkably within each group with the same branching order. This pattern indicates that the three taxa originated from a shared polyploidization event, with subsequent divergence. Given the comb-like structure in this part of the tree, the most likely scenario consists of two successive hybridisations involving unsampled diploid lineages. We have assigned the remaining polyploids to three monophyletic groups (α, β, γ) that have played a key role in progenitors’ contributions. All tetraploids appeared as independent polyploidizations involving a subgenome of each of the β and γ groups. *A. cockaynei* and *A. nitens* stem from a shared hexapolyploidization involving the lineages α, β and γ. They were closely associated with the *A. allanii* and *A. roughii* subgenomes in the α and β groups, which indicated that their tetraploid ancestor was involved in the hexapolyploidization. The hexaploid *A. palida* contained two subgenomes of β and one from γ, and the hexaploid *A. hookeri* possessed two subgenomes from α and one from β. Our tree confirmed the close relationship between the decaploid *A. colensoi* and *A. hookeri*, two species sharing nearly identical plastomes (see Ning et al. 2026), and between *A. allanii* and and A. *roughii* in the β and γ groups. There was little consistency in the phylogenetic relationships of the two individuals of the decaploid *A. colensoi*. While we could envision a polytopic origin, we favor alternative explanations: We have carried the analysis under the assumption that *A. colensoi* evolved through successive allopolyploidization and therefore we should seek to recover five homoeologous copies. It is however conceivable that autopolyploidization was involved, which would have increased the similarity between the subgenomes. Depending on sequence divergence, some loci would have kept their full complement of copies, whereas the allele collapsing step of NextPyper would have filtered others out. This copy unbalance between loci would have biased the subgenome phasing. For instance, given the low support values, subgenomes C and D from MauB1 appear based on allelic variants or ohnologous copies rather than homoeologous copies. Based on support values, we conjecture that we either did not assemble or did not retain the MauB1 homoeolog associated with the subgenomes *A. colensoi* MauB10|A and *A. hookeri* |B. Similarly, we are missing the MauB10 homoeolog associated with *A. allanii* |A, *A. roughi* |A and *A. colensoi* MauB1|A.

## 4. Discussion

### 4.1. Benchmarking NextPyper

Our simulation revealed the interplay between read coverage, subgenome divergence and tree topology on homoeolog recovery. In neopolyploids, NextPyper’s recovery rate was best or second-best to SORTER2, whose allele-phasing step enhances its homoeolog recovery. However, our simulation modeled a single allele per locus, whereas in empirical data any pipeline would fail to tease apart multiple alleles from homoeologs at low tree depths, hampering successful recovery. Yet, we posit that NextPyper’s performances could be boosted by performing allele phasing in neopolyploids *à la* SORTER2 (or disabling the *<u>collapse alleles</u>* step). Here, a simple mapping and diploid phasing algorithm (e.g., SAMtools phase) would suffice to obtain some of the missing sequences amenable to population-level studies or to explore hybridization between deeply divergent lineages (∼20 Mya or more; Tseng et al. 2024). HybPiper’s poor recovery in diploids at the lowest read depth (2.7-4.7%, Fig. 2) was, unexpectedly, worse than in tetraploids (up to 15.7% at 0.5 Myr). Since we are simulating read depth *per homoeolog*, we conjecture that the tetraploid copies supply extra coverage at homozygous loci. Thus, whereas HybPiper recovers some homoeologs in polyploids, read depth is too shallow for assembling diploids.

For mesopolyploids, NextPyper clearly outperformed alternative pipelines, especially for higher-level allopolyploids above 20×. Interestingly, in younger paleopolyploids (20-30 Myr), given sufficient read coverage, all tested pipelines had excellent recovery rates, usually above 70%, even for the highest-level polyploids (although sequences assembled by HybPiper were highly fragmented). For older paleopolyploids, the recovery rate fell for all tools due to low probe-target similarity.

As Fig. 6 demonstrates, NextPyper embraced the largest breadth of homoeolog divergence when recovering sequences at high coverage. Synthetic data also revealed the high propensity of all pipelines to assemble chimeric sequences out of homoeologous reads at shallow tree depth and/or low read coverage, with NextPyper appearing as the most susceptible in the 0.5-5.0 Myr range. However, this is partly misleading because NextPyper recovered substantially more homoeologs in higher-level polyploids than the competition and producing noticeably more sequences implied that more chimeras were discovered. It remains to be tested whether chimeras produced during SAT extension step influence SAUTE’s chimeric rate. If SAUTE were to generate additional chimeras due to the presence of chimeric seeds, we suggest that an additional chimera filtering step could be implemented after the merging of intra- and inter-SATs (Fig. 1) and before running SAUTE to mitigate their impact.

We predict the chimera problem to be even more acute in empirical polyploid data, where de novo assembly tools actually target the paranome (see Almeida-Silva and Van de Peer 2025), that is, the whole collection of homoeologs, ohnologs and paralogs. These supplementary sequences offer additional misassembly possibilities that would only be correctly resolved at higher read coverage. Consequently, we urge caution regarding the usage of exon stitching methods in presence of paralogs and homoeologs, even at low ploidal levels.

How efficient will NextPyper be in autopolyploids? Our single simulated autopolyploid accession (4*x*) was among the best recovered tetraploids. We suspect that in the simulation template tree, the two ohnologs were well separated and behaved instead as homoeologs. In general, we posit that successful recovery of ohnologs will be lower than for homoeologs. However, given sufficient read coverage, longer exons could be isolated. An allele phasing step in neoautopolyploids could further improve ohnolog recovery and chimera removal.

### 4.2. Synthetic data limitations

Because all loci were simulated at a constant substitution rate for given tree depth, they contained a uniform amount of sorting signal for homoeolog assembly, when normalised by length. This does not reflect empirical data with diverse substitution rates across targeted genes. During enrichment, genes which tend to accumulate more changes compared to the probe are preferentially omitted/lost (Bartoš et al., 2023). The same phenomenon is likely at play in homoeologous sets, where different recovery rates are expected depending on the post-polyploidization fate of the duplicated genes. Homoeologs can be lost during diploidization. Retained genes can experience subfunctionalization or neofunctionalization which might modify their selection regime and similarity to the probe, affecting in turn their affinity to the baits during hybridization.

Furthermore, we did not evaluate intron enrichment as it would occur in empirical data. We modelled introns either as short regions with faster evolutionary rates that would be fully recovered, or long regions not bridged by pair information that would connect the exons. In the former case, read coverage was uniform between introns and exons, while in the latter we did not model the splash region. Advanced simulators are available for target capture data in order to model DNA fragmentation, the dynamics of bait hybridization and exon-intron differential coverage (e.g., CapSim; Cao et al. 2018). We relied on genomic read data simulators instead, because we aimed to isolate the factors that mostly affect exon recovery. Simulating more accurately the wet lab capture phase would have added an extra layer of complexity that would have obscured the effect of homoeolog similarity, probe distance and chimera formation.

### 4.3. NextPyper parameters

Most of NextPyper default parameters can be overridden to tweak the analysis to a specific dataset, chief among them is the k-mer size for the de novo assembly. The choice of k-mer represents a trade-off: A small value is instrumental for finding read overlaps, which is helpful in regions with low sequencing coverage, but makes it harder to resolve repeats and low-complexity regions, as shorter k-mers are more likely to be identical by chance, resulting in a more tangled graph. Conversely, a large value provides greater specificity and can span across shorter repetitive sequences (helping to resolve them), at the expense of requiring higher sequencing coverage to ensure that all true k-mers are present in the data. Insufficient coverage fragments the DBG into many disconnected components and a less complete assembly (Chikhi and Medvedev, 2014). The user has full agency to modify the SAUTE assembly and reassembly parameters. Detailed statistics are generated for each stage in order to guide the fine tuning.

### 4.4. Probe to target divergence

In target capture approaches, the genetic distance between baits and the target DNA is crucial. Empirical tests have shown that the capture success, measured as the sequencing depth of coverage (Bragg et al., 2016), the sensitivity (the extent to which probes are covered by reads), the specificity (the extent to which reads map to probes, see Portik et al. 2016) and the number of recovered loci (Bartoš et al., 2023), decreases as a function of sample and probe genetic distance. Although the distance threshold above which the capture success significantly declines is group specific and not always clearly identified, Bragg et al. (2016) proposed that 10% is a reasonable estimation, while others indicated distances up to 15% (Mayer et al., 2016) or as low as 5% (Kamaraj et al., 2019). Capture efficiency could decrease gradually with genetic distances without a clear break at a given value (Lemarcis et al., 2025). Yet, Liu et al. (2019) have shown that capture success drops significantly when probe sequences used in targeted sequencing diverge >30% from their intended targets. Modified hybridization protocols have been devised for extending the power of the capture method to highly divergent targets, up to an astounding 39% sequence divergence (Li et al., 2013). Because such a large scope of genetic variation could theoretically allow for hybrid capture of targeted loci, we have expanded our simulation settings to include sequence similarity between probe and target as low as 55-60% in the 40 and 50 Myr old trees. However, in our simulation, recovery rates reached a plateau at 40 Myr due to genetic saturation.

In addition to its effect on the actual DNA capture, a high probe to target divergence brings challenges to the bioinformatics analysis. Since HybPiper maps reads to the probes before assembly in order to decontaminate the data from off-target sequences, many bona fide reads are excluded in fast evolving regions. This effect was amplified in deeper trees, resulting in increasingly fragmented assemblies. All tested pipelines include an assessment of the similarity of the scaffolds to the probe set, either as a sanitizing step (SORTER2) or as a means to identify intron-exon boundaries (HybPiper, Captus, NextPyper). We have observed that this step is the major hindrance to successful recoveries in the deepest trees. There is an additional tension in empirical data between lowering the similarity threshold in order to retrieve potential low similarity targets and symmetrically increasing the retained off target scaffolds. NextPyper approaches the problem by setting a low threshold during filtering and thus reporting many off-target paranome sequences that can be identified during phylogenetic postprocessing, rather than missing homoeologs.

Along with higher homoeolog divergence, increased read coverage and lower genetic distance between baits and targets, locus recovery in polyploids is positively impacted by the length of the probes. Consequently, target capture in higher polyploids would benefit from custom probe sets that consider length in addition to the usual criteria (e.g., copy number, phylogenetically informativeness) during probe design.

### 4.5. Insights from empirical data

Simulated data hardly matched empirical sequences when it comes to model the diversity of reads that originate from off-target capture and sequencing errors. The *Azorella* data enabled the exploration of several parameters that influence recovery. They exposed a tension between the number of recovered loci, when additional seeds from sister species were guiding the assembly and the potential proliferation of chimeric scaffolds. Applying all possible seeds to the assembly did not move the needle in our settings compared to a strategy when only the seeds from the most closely related species were used. Yet, this could change in more complicated scenarios including larger phylogenetic breadth and admixture between the polyploids.

Although few tribbles were detected during the simulation, they were abundant in the empirical dataset. We observed that loci were more tribble-prone, when they contained repetitive regions or were similar to other co-captured loci, and unsurprisingly, ploidy was positively correlated with tribble counts. Isolating tribble-prone loci and reassembling them with more stringent parameters mitigated their impact. Counter to expectation, shorter rather than longer (more specific) k-mers reduced graph complexity during SAUTE re-assembly. NextPyper can also cap the number of variants derived from tribbles using ploidy information, although such filtering did not improve overall recovery rate.

Applying our pipeline to the *Azorella* data brought to the limelight the challenges of building a subgenome tree when switching from a data drought to a flood of sequences. In this context, prior to subgenome phasing, the identification and removal of scaffolds representing paralogs, allelic variants and mis-assemblies is critical. Because assembly errors are mainly located in the flanking regions, we recommend performing most of the filtering on exonic sequences. Then from the reduced exonic set, the corresponding supercontigs or genetigs could be analyzed in order to enhance the phylogenetic signal contained in the MSAs.

### 4.6. Applying NextPyper to diploids

Our simulation showed that for diploids, NextPyper managed a better sequence recovery in terms of sequence length than the other benchmarked methods outside the youngest neopolyploids and could therefore be used as a drop-in replacement for existing pipelines even for non-polyploid genomes. However, NextPyper adds several layers of computation that hamper its execution speed. Yet, such extra analytical cost would be worthwhile in complex data generated by custom probes that would target an extended paranome. Features of NextPyper that are tailored for homoeolog recovery, will also improve paralog recovery. In case of in-paralogs, all copies of a given gene display similar distances to the probe found at an outgroup position in absence of asymmetric evolutionary rates and would behave similarly to homoeologs.

By design, NextPyper’s improved performance in homoeologs separation comes at the expense of short sequence recovery. We argue that such trade-off would not impact any downstream phylogenetic analyses as these short probes (as short as 60 nt in the A353 set) would not carry abundant evolutionary signal in the first place.

Unlike other pipelines (HybPiper, Captus), NextPyper does not offer the functionality to extract targets from genomic, transcriptomic data or organellar data. The sheer sequence volume in genomics data would overwhelm NextPyper’s capacities and organellar data from genome skims would not be correctly assembled due to low read depth. We speculate that transcriptomic data would be amenable to NextPyper analyses with moderate to large read volume, although the best recovery rate would be mainly obtained for the most abundant transcripts.

## 5. Conclusion

NextPyper should enable a range of unique insights into broad and fine scale dynamics of polyploid diversification and catalyse the development of methods which take full advantage of the ability to reconstruct genome trees and species networks out of target capture data. Moreover, it will allow deeper re-analysis of published raw sequence reads to investigate allopolyploid history, but also the detection of previously unknown autotetraploids and putative hybrids. As the field of targeted sequencing is pivoting towards long read sequencing (e.g., Scheunert et al. 2023; Iyer et al. 2024), the current burden of short read assembly of ohno/homoeologs will be greatly alleviated as the copy separation occurs during long-read assembly. Yet, NextPyper would stay relevant to collect data from historic museum samples, which can harbour low quantities of severely degraded DNA (Brewer et al., 2019) that need to be processed with short-read sequencing.

## Acknowledgements

Computational resources were provided by the e-INFRA CZ project (ID:90254), supported by the Ministry of Education, Youth and Sports of the Czech Republic.

## Data Availability

The python codes used to simulate the synthetic data and process the empirical data is provided on Zenodo at https://doi.org/10.5281/zenodo.23188362.

## References

Allio, R., Schomaker-Bastos, A., Romiguier, J., Prosdocimi, F., Nabholz, B., Delsuc, F., 2020. MitoFinder: Efficient automated large-scale extraction of mitogenomic data in target enrichment phylogenomics. Mol. Ecol. Resour. 20, 892–905. 10.1111/1755-0998.13160

Almeida-Silva, F., Van de Peer, Y., 2025. doubletrouble: an R/Bioconductor package for the identification, classification, and analysis of gene and genome duplications. Bioinformatics 41, btaf043. 10.1093/bioinformatics/btaf043

Aroney, S.T.N., Newell, R.J.P., Nissen, J.N., Camargo, A.P., Tyson, G.W., Woodcroft, B.J., 2025. CoverM: read alignment statistics for metagenomics. Bioinformatics 41, btaf147. 10.1093/bioinformatics/btaf147

Bankevich, A., Nurk, S., Antipov, D., Gurevich, A.A., Dvorkin, M., Kulikov, A.S., Lesin, V.M., Nikolenko, S.I., Pham, S., Prjibelski, A.D., Pyshkin, A.V., Sirotkin, A.V., Vyahhi, N., Tesler, G., Alekseyev, M.A., Pevzner, P.A., 2012. SPAdes: A New Genome Assembly Algorithm and Its Applications to Single-Cell Sequencing. J. Comput. Biol. 19, 455–477. 10.1089/cmb.2012.0021

Barker, M.S., Arrigo, N., Baniaga, A.E., Li, Z., Levin, D.A., 2016. On the relative abundance of autopolyploids and allopolyploids. New Phytol. 210, 391–398. 10.1111/nph.13698

Bartoš, O., Bohlen, J., Šlechtová, V.B., Kočí, J., Röslein, J., Janko, K., 2023. Sequence capture: Obsolete or irreplaceable? A thorough validation across phylogenetic distances and its applicability to hybrids and allopolyploids. Mol. Ecol. Resour. 23, 1348–1360. 10.1111/1755-0998.13806

Bertrand, Y.J.K., Scheen, A.-C., Marcussen, T., Pfeil, B.E., De Sousa, F., Oxelman, B., 2015. Assignment of Homoeologs to Parental Genomes in Allopolyploids for Species Tree Inference, with an Example from Fumaria (Papaveraceae). Syst. Biol. 64, 448–471. 10.1093/sysbio/syv004

Bloesch, Z., Nauheimer, L., Elias Almeida, T., Crayn, D., Field, A.R., 2022. HybPhaser identifies hybrid evolution in Australian Thelypteridaceae. Mol. Phylogenet. Evol. 173, 107526. 10.1016/j.ympev.2022.107526

Boratyn, G.M., Thierry-Mieg, J., Thierry-Mieg, D., Busby, B., Madden, T.L., 2019. Magic-BLAST, an accurate RNA-seq aligner for long and short reads. BMC Bioinformatics 20, 405. 10.1186/s12859-019-2996-x

Bradican, J.P., Tomasello, S., Boscutti, F., Karbstein, K., Hörandl, E., 2023. Phylogenomics of Southern European Taxa in the Ranunculus auricomus Species Complex: The Apple Doesn’t Fall Far from the Tree. Plants 12, 3664. 10.3390/plants12213664

Bragg, J.G., Potter, S., Bi, K., Moritz, C., 2016. Exon capture phylogenomics: efficacy across scales of divergence. Mol. Ecol. Resour. 16, 1059–1068. 10.1111/1755-0998.12449

Brewer, G.E., Clarkson, J.J., Maurin, O., Zuntini, A.R., Barber, V., Bellot, S., Biggs, N., Cowan, R.S., Davies, N.M.J., Dodsworth, S., Edwards, S.L., Eiserhardt, W.L., Epitawalage, N., Frisby, S., Grall, A., Kersey, P.J., Pokorny, L., Leitch, I.J., Forest, F., Baker, W.J., 2019. Factors Affecting Targeted Sequencing of 353 Nuclear Genes From Herbarium Specimens Spanning the Diversity of Angiosperms. Front. Plant Sci. 10, 1102. 10.3389/fpls.2019.01102

Bryant, D., Bouckaert, R., Felsenstein, J., Rosenberg, N.A., RoyChoudhury, A., 2012. Inferring Species Trees Directly from Biallelic Genetic Markers: Bypassing Gene Trees in a Full Coalescent Analysis. Mol. Biol. Evol. 29, 1917–1932. 10.1093/molbev/mss086

Buchfink, B., Reuter, K., Drost, H.-G., 2021. Sensitive protein alignments at tree-of-life scale using DIAMOND. Nat. Methods 18, 366–368. 10.1038/s41592-021-01101-x

Cao, M.D., Ganesamoorthy, D., Zhou, C., Coin, L.J.M., 2018. Simulating the dynamics of targeted capture sequencing with CapSim. Bioinformatics 34, 873–874. 10.1093/bioinformatics/btx691

Chen, S., 2025. fastp 1.0: An ultra-fast all-round tool for FASTQ data quality control and preprocessing. iMeta 4, e70078. 10.1002/imt2.70078

Chikhi, R., Medvedev, P., 2014. Informed and automated k-mer size selection for genome assembly. Bioinformatics 30, 31–37. 10.1093/bioinformatics/btt310

Cock, P.J.A., Antao, T., Chang, J.T., Chapman, B.A., Cox, C.J., Dalke, A., Friedberg, I., Hamelryck, T., Kauff, F., Wilczynski, B., de Hoon, M.J.L., 2009. Biopython: freely available Python tools for computational molecular biology and bioinformatics. Bioinformatics 25, 1422–1423. 10.1093/bioinformatics/btp163

Compeau, P.E.C., Pevzner, P.A., Tesler, G., 2011. How to apply de Bruijn graphs to genome assembly. Nat. Biotechnol. 29, 987–991. 10.1038/nbt.2023

Cronn, R., Knaus, B.J., Liston, A., Maughan, P.J., Parks, M., Syring, J.V., Udall, J., 2012. Targeted enrichment strategies for next-generation plant biology. Am. J. Bot. 99, 291–311. 10.3732/ajb.1100356

Dabbaghie, F., Ebler, J., Marschall, T., 2022. BubbleGun: enumerating bubbles and superbubbles in genome graphs. Bioinformatics 38, 4217–4219. 10.1093/bioinformatics/btac448

Doyle, J.J., Sherman-Broyles, S., 2017. Double trouble: taxonomy and definitions of polyploidy. New Phytol. 213, 487–493. 10.1111/nph.14276

Faircloth, B.C., McCormack, J.E., Crawford, N.G., Harvey, M.G., Brumfield, R.T., Glenn, T.C., 2012. Ultraconserved Elements Anchor Thousands of Genetic Markers Spanning Multiple Evolutionary Timescales. Syst. Biol. 61, 717–726. 10.1093/sysbio/sys004

Farhat, P., Mandáková, T., Divíšek, J., Kudoh, H., German, D.A., Lysak, M.A., 2023. The evolution of the hypotetraploid Catolobus pendulus genome -the poorly known sister species of Capsella. Front. Plant Sci. 14, 1165140. 10.3389/fpls.2023.1165140

Fierst, J.L., Murdock, D.A., 2017. Decontaminating eukaryotic genome assemblies with machine learning. BMC Bioinformatics 18, 533. 10.1186/s12859-017-1941-0

Freyman, W.A., Johnson, M.G., Rothfels, C.J., 2023. homologizer: Phylogenetic phasing of gene copies into polyploid subgenomes. Methods Ecol. Evol. 14, 1230–1244. 10.1111/2041-210X.14072

Glover, N.M., Redestig, H., Dessimoz, C., 2016. Homoeologs: What Are They and How Do We Infer Them? Trends Plant Sci. 21, 609–621. 10.1016/j.tplants.2016.02.005

Gnirke, A., Melnikov, A., Maguire, J., Rogov, P., LeProust, E.M., Brockman, W., Fennell, T., Giannoukos, G., Fisher, S., Russ, C., Gabriel, S., Jaffe, D.B., Lander, E.S., Nusbaum, C., 2009. Solution hybrid selection with ultra-long oligonucleotides for massively parallel targeted sequencing. Nat. Biotechnol. 27, 182–189. 10.1038/nbt.1523

Griffin, P.C., Robin, C., Hoffmann, A.A., 2011. A next-generation sequencing method for overcoming the multiple gene copy problem in polyploid phylogenetics, applied to Poa grasses. BMC Biol. 9, 19. 10.1186/1741-7007-9-19

Harris, C.R., Millman, K.J., van der Walt, S.J., Gommers, R., Virtanen, P., Cournapeau, D., Wieser, E., Taylor, J., Berg, S., Smith, N.J., Kern, R., Picus, M., Hoyer, S., van Kerkwijk, M.H., Brett, M., Haldane, A., del Río, J.F., Wiebe, M., Peterson, P., Gérard-Marchant, P., Sheppard, K., Reddy, T., Weckesser, W., Abbasi, H., Gohlke, C., Oliphant, T.E., 2020. Array programming with NumPy. Nature 585, 357–362. 10.1038/s41586-020-2649-2

Hatje, K., Keller, O., Hammesfahr, B., Pillmann, H., Waack, S., Kollmar, M., 2011. Cross-species protein sequence and gene structure prediction with fine-tuned Webscipio 2.0 and Scipio. BMC Res. Notes 4, 265. 10.1186/1756-0500-4-265

Hedtke, S.M., Morgan, M.J., Cannatella, D.C., Hillis, D.M., 2013. Targeted Enrichment: Maximizing Orthologous Gene Comparisons across Deep Evolutionary Time. PLOS ONE 8, e67908. 10.1371/journal.pone.0067908

Henriksen, R.A., Zhao, L., Korneliussen, T.S., 2023. NGSNGS: next-generation simulator for next-generation sequencing data. Bioinformatics 39, btad041. 10.1093/bioinformatics/btad041

Höhna, S., Landis, M.J., Heath, T.A., Boussau, B., Lartillot, N., Moore, B.R., Huelsenbeck, J.P., Ronquist, F., 2016. RevBayes: Bayesian Phylogenetic Inference Using Graphical Models and an Interactive Model-Specification Language. Syst. Biol. 65, 726–736. 10.1093/sysbio/syw021

Huson, D.H., Bryant, D., 2006. Application of Phylogenetic Networks in Evolutionary Studies. Mol. Biol. Evol. 23, 254–267. 10.1093/molbev/msj030

Iyer, S.V., Goodwin, S., McCombie, W.R., 2024. Leveraging the power of long reads for targeted sequencing. Genome Res. 34, 1701–1718. 10.1101/gr.279168.124

Johnson, M.G., Gardner, E.M., Liu, Y., Medina, R., Goffinet, B., Shaw, A.J., Zerega, N.J.C., Wickett, N.J., 2016. HybPiper: Extracting coding sequence and introns for phylogenetics from high-throughput sequencing reads using target enrichment. Appl. Plant Sci. 4, 1600016. 10.3732/apps.1600016

Kadlec, M., Bellstedt, D.U., Maitre, N.C.L., Pirie, M.D., 2017. Targeted NGS for species level phylogenomics: “made to measure” or “one size fits all”? PeerJ 5, e3569. 10.7717/peerj.3569

Kamaraj, U.S., Tan, J.H., Mei, O.X., Pan, L., Chawla, T., Uehara, A., Wang, L.-F., Ooi, E.E., Gubler, D.J., Tissera, H., Ng, L.C., Wilder-Smith, A., Sessions, P.F. de, Barkham, T., Anderson, D.E., Sessions, O.M., 2019. Application of a targeted-enrichment methodology for full-genome sequencing of Dengue 1-4, Chikungunya and Zika viruses directly from patient samples. PLoS Negl. Trop. Dis. 13, e0007184. 10.1371/journal.pntd.0007184

Kamneva, O.K., Syring, J., Liston, A., Rosenberg, N.A., 2017. Evaluating allopolyploid origins in strawberries (Fragaria) using haplotypes generated from target capture sequencing. BMC Evol. Biol. 17, 180. 10.1186/s12862-017-1019-7

Kang, D.D., Froula, J., Egan, R., Wang, Z., 2015. MetaBAT, an efficient tool for accurately reconstructing single genomes from complex microbial communities. PeerJ 3, e1165. 10.7717/peerj.1165

Kates, H.R., Johnson, M.G., Gardner, E.M., Zerega, N.J.C., Wickett, N.J., 2018. Allele phasing has minimal impact on phylogenetic reconstruction from targeted nuclear gene sequences in a case study of Artocarpus. Am. J. Bot. 105, 404–416. 10.1002/ajb2.1068

Katoh, K., Standley, D.M., 2013. MAFFT Multiple Sequence Alignment Software Version 7: Improvements in Performance and Usability. Mol. Biol. Evol. 30, 772–780. 10.1093/molbev/mst010

Keller, O., Odronitz, F., Stanke, M., Kollmar, M., Waack, S., 2008. Scipio: Using protein sequences to determine the precise exon/intron structures of genes and their orthologs in closely related species. BMC Bioinformatics 9, 278. 10.1186/1471-2105-9-278

Koch, M.A., Haubold, B., Mitchell-Olds, T., 2000. Comparative Evolutionary Analysis of Chalcone Synthase and Alcohol Dehydrogenase Loci in Arabidopsis, Arabis, and Related Genera (Brassicaceae). Mol. Biol. Evol. 17, 1483–1498. 10.1093/oxfordjournals.molbev.a026248

Köster, J., Rahmann, S., 2012. Snakemake—a scalable bioinformatics workflow engine. Bioinformatics 28, 2520–2522. 10.1093/bioinformatics/bts480

Larridon, I., Villaverde, T., Zuntini, A.R., Pokorny, L., Brewer, G.E., Epitawalage, N., Fairlie, I., Hahn, M., Kim, J., Maguilla, E., Maurin, O., Xanthos, M., Hipp, A.L., Forest, F., Baker, W.J., 2020. Tackling Rapid Radiations With Targeted Sequencing. Front. Plant Sci. 10. 10.3389/fpls.2019.01655

Leebens-Mack, J.H., Barker, M.S., Carpenter, E.J., Deyholos, M.K., Gitzendanner, M.A., Graham, S.W., Grosse, I., Li, Z., Melkonian, M., Mirarab, S., Porsch, M., Quint, M., Rensing, S.A., Soltis, D.E., Soltis, P.S., Stevenson, D.W., Ullrich, K.K., Wickett, N.J., DeGironimo, L., Edger, P.P., Jordon-Thaden, I.E., Joya, S., Liu, T., Melkonian, B., Miles, N.W., Pokorny, L., Quigley, C., Thomas, P., Villarreal, J.C., Augustin, M.M., Barrett, M.D., Baucom, R.S., Beerling, D.J., Benstein, R.M., Biffin, E., Brockington, S.F., Burge, D.O., Burris, J.N., Burris, K.P., Burtet-Sarramegna, V., Caicedo, A.L., Cannon, S.B., Çebi, Z., Chang, Y., Chater, C., Cheeseman, J.M., Chen, T., Clarke, N.D., Clayton, H., Covshoff, S., Crandall-Stotler, B.J., Cross, H., dePamphilis, C.W., Der, J.P., Determann, R., Dickson, R.C., Di Stilio, V.S., Ellis, S., Fast, E., Feja, N., Field, K.J., Filatov, D.A., Finnegan, P.M., Floyd, S.K., Fogliani, B., García, N., Gâteblé, G., Godden, G.T., Goh, F. (Qi Y., Greiner, S., Harkess, A., Heaney, J.M., Helliwell, K.E., Heyduk, K., Hibberd, J.M., Hodel, R.G.J., Hollingsworth, P.M., Johnson, M.T.J., Jost, R., Joyce, B., Kapralov, M.V., Kazamia, E., Kellogg, E.A., Koch, M.A., Von Konrat, M., Könyves, K., Kutchan, T.M., Lam, V., Larsson, A., Leitch, A.R., Lentz, R., Li, F.-W., Lowe, A.J., Ludwig, M., Manos, P.S., Mavrodiev, E., McCormick, M.K., McKain, M., McLellan, T., McNeal, J.R., Miller, R.E., Nelson, M.N., Peng, Y., Ralph, P., Real, D., Riggins, C.W., Ruhsam, M., Sage, R.F., Sakai, A.K., Scascitella, M., Schilling, E.E., Schlösser, E.-M., Sederoff, H., Servick, S., Sessa, E.B., Shaw, A.J., Shaw, S.W., Sigel, E.M., Skema, C., Smith, A.G., Smithson, A., Stewart, C.N., Stinchcombe, J.R., Szövényi, P., Tate, J.A., Tiebel, H., Trapnell, D., Villegente, M., Wang, C.-N., Weller, S.G., Wenzel, M., Weststrand, S., Westwood, J.H., Whigham, D.F., Wu, S., Wulff, A.S., Yang, Y., Zhu, D., Zhuang, C., Zuidof, J., Chase, M.W., Pires, J.C., Rothfels, C.J., Yu, J., Chen, C., Chen, L., Cheng, S., Li, J., Li, R., Li, X., Lu, H., Ou, Y., Sun, X., Tan, X., Tang, J., Tian, Z., Wang, F., Wang, J., Wei, X., Xu, X., Yan, Z., Yang, F., Zhong, X., Zhou, F., Zhu, Y., Zhang, Y., Ayyampalayam, S., Barkman, T.J., Nguyen, N., Matasci, N., Nelson, D.R., Sayyari, E., Wafula, E.K., Walls, R.L., Warnow, T., An, H., Arrigo, N., Baniaga, A.E., Galuska, S., Jorgensen, S.A., Kidder, T.I., Kong, H., Lu-Irving, P., Marx, H.E., Qi, X., Reardon, C.R., Sutherland, B.L., Tiley, G.P., Welles, S.R., Yu, R., Zhan, S., Gramzow, L., Theißen, G., Wong, G.K.-S., One Thousand Plant Transcriptomes Initiative, 2019a. One thousand plant transcriptomes and the phylogenomics of green plants. Nature 574, 679–685. 10.1038/s41586-019-1693-2

Leebens-Mack, J.H., Barker, M.S., Carpenter, E.J., Deyholos, M.K., Gitzendanner, M.A., Graham, S.W., Grosse, I., Li, Z., Melkonian, M., Mirarab, S., Porsch, M., Quint, M., Rensing, S.A., Soltis, D.E., Soltis, P.S., Stevenson, D.W., Ullrich, K.K., Wickett, N.J., DeGironimo, L., Edger, P.P., Jordon-Thaden, I.E., Joya, S., Liu, T., Melkonian, B., Miles, N.W., Pokorny, L., Quigley, C., Thomas, P., Villarreal, J.C., Augustin, M.M., Barrett, M.D., Baucom, R.S., Beerling, D.J., Benstein, R.M., Biffin, E., Brockington, S.F., Burge, D.O., Burris, J.N., Burris, K.P., Burtet-Sarramegna, V., Caicedo, A.L., Cannon, S.B., Çebi, Z., Chang, Y., Chater, C., Cheeseman, J.M., Chen, T., Clarke, N.D., Clayton, H., Covshoff, S., Crandall-Stotler, B.J., Cross, H., dePamphilis, C.W., Der, J.P., Determann, R., Dickson, R.C., Di Stilio, V.S., Ellis, S., Fast, E., Feja, N., Field, K.J., Filatov, D.A., Finnegan, P.M., Floyd, S.K., Fogliani, B., García, N., Gâteblé, G., Godden, G.T., Goh, F. (Qi Y., Greiner, S., Harkess, A., Heaney, J.M., Helliwell, K.E., Heyduk, K., Hibberd, J.M., Hodel, R.G.J., Hollingsworth, P.M., Johnson, M.T.J., Jost, R., Joyce, B., Kapralov, M.V., Kazamia, E., Kellogg, E.A., Koch, M.A., Von Konrat, M., Könyves, K., Kutchan, T.M., Lam, V., Larsson, A., Leitch, A.R., Lentz, R., Li, F.-W., Lowe, A.J., Ludwig, M., Manos, P.S., Mavrodiev, E., McCormick, M.K., McKain, M., McLellan, T., McNeal, J.R., Miller, R.E., Nelson, M.N., Peng, Y., Ralph, P., Real, D., Riggins, C.W., Ruhsam, M., Sage, R.F., Sakai, A.K., Scascitella, M., Schilling, E.E., Schlösser, E.-M., Sederoff, H., Servick, S., Sessa, E.B., Shaw, A.J., Shaw, S.W., Sigel, E.M., Skema, C., Smith, A.G., Smithson, A., Stewart, C.N., Stinchcombe, J.R., Szövényi, P., Tate, J.A., Tiebel, H., Trapnell, D., Villegente, M., Wang, C.-N., Weller, S.G., Wenzel, M., Weststrand, S., Westwood, J.H., Whigham, D.F., Wu, S., Wulff, A.S., Yang, Y., Zhu, D., Zhuang, C., Zuidof, J., Chase, M.W., Pires, J.C., Rothfels, C.J., Yu, J., Chen, C., Chen, L., Cheng, S., Li, J., Li, R., Li, X., Lu, H., Ou, Y., Sun, X., Tan, X., Tang, J., Tian, Z., Wang, F., Wang, J., Wei, X., Xu, X., Yan, Z., Yang, F., Zhong, X., Zhou, F., Zhu, Y., Zhang, Y., Ayyampalayam, S., Barkman, T.J., Nguyen, N., Matasci, N., Nelson, D.R., Sayyari, E., Wafula, E.K., Walls, R.L., Warnow, T., An, H., Arrigo, N., Baniaga, A.E., Galuska, S., Jorgensen, S.A., Kidder, T.I., Kong, H., Lu-Irving, P., Marx, H.E., Qi, X., Reardon, C.R., Sutherland, B.L., Tiley, G.P., Welles, S.R., Yu, R., Zhan, S., Gramzow, L., Theißen, G., Wong, G.K.-S., One Thousand Plant Transcriptomes Initiative, 2019b. One thousand plant transcriptomes and the phylogenomics of green plants. Nature 574, 679–685. 10.1038/s41586-019-1693-2

Lemarcis, T., Blin, A., Cariou, M., Derzelle, A., Farhat, S., Fedosov, A., Zaharias, P., Zuccon, D., Puillandre, N., 2025. Too Far From Relatives? Impact of the Genetic Distance on the Success of Exon Capture in Phylogenomics. Mol. Ecol. Resour. 25, e14064. 10.1111/1755-0998.14064

Lemmon, E.M., Lemmon, A.R., 2013. High-Throughput Genomic Data in Systematics and Phylogenetics. Annu. Rev. Ecol. Evol. Syst. 44, 99–121. 10.1146/annurev-ecolsys-110512-135822

Lemoine, F., Gascuel, O., 2021. Gotree/Goalign: toolkit and Go API to facilitate the development of phylogenetic workflows. NAR Genomics Bioinforma. 3, lqab075. 10.1093/nargab/lqab075

Li, C., Hofreiter, M., Straube, N., Corrigan, S., Naylor, G.J.P., 2013. Capturing Protein-Coding Genes Across Highly Divergent Species. BioTechniques 54, 321–326. 10.2144/000114039

Li, D., Liu, C.-M., Luo, R., Sadakane, K., Lam, T.-W., 2015. MEGAHIT: an ultra-fast single-node solution for large and complex metagenomics assembly via succinct de Bruijn graph. Bioinformatics 31, 1674–1676. 10.1093/bioinformatics/btv033

Li, H., 2023. Protein-to-genome alignment with miniprot. Bioinformatics 39, btad014. 10.1093/bioinformatics/btad014

Li, H., 2018. Minimap2: pairwise alignment for nucleotide sequences. Bioinformatics 34, 3094–3100. 10.1093/bioinformatics/bty191

Li, H., Handsaker, B., Wysoker, A., Fennell, T., Ruan, J., Homer, N., Marth, G., Abecasis, G., Durbin, R., 1000 Genome Project Data Processing Subgroup, 2009. The Sequence Alignment/Map format and SAMtools. Bioinformatics 25, 2078–2079. 10.1093/bioinformatics/btp352

Li, Z., McKibben, M.T.W., Finch, G.S., Blischak, P.D., Sutherland, B.L., Barker, M.S., 2021. Patterns and Processes of Diploidization in Land Plants. Annu. Rev. Plant Biol. 72, 387–410. 10.1146/annurev-arplant-050718-100344

Liu, Y., Johnson, M.G., Cox, C.J., Medina, R., Devos, N., Vanderpoorten, A., Hedenäs, L., Bell, N.E., Shevock, J.R., Aguero, B., Quandt, D., Wickett, N.J., Shaw, A.J., Goffinet, B., 2019. Resolution of the ordinal phylogeny of mosses using targeted exons from organellar and nuclear genomes. Nat. Commun. 10, 1485. 10.1038/s41467-019-09454-w

Mai, U., Mirarab, S., 2018. TreeShrink: fast and accurate detection of outlier long branches in collections of phylogenetic trees. BMC Genomics 19, 272. 10.1186/s12864-018-4620-2

Mayer, C., Sann, M., Donath, A., Meixner, M., Podsiadlowski, L., Peters, R.S., Petersen, M., Meusemann, K., Liere, K., Wägele, J.-W., Misof, B., Bleidorn, C., Ohl, M., Niehuis, O., 2016. BaitFisher: A Software Package for Multispecies Target DNA Enrichment Probe Design. Mol. Biol. Evol. 33, 1875–1886. 10.1093/molbev/msw056

McLay, T.G.B., Birch, J.L., Gunn, B.F., Ning, W., Tate, J.A., Nauheimer, L., Joyce, E.M., Simpson, L., Schmidt-Lebuhn, A.N., Baker, W.J., Forest, F., Jackson, C.J., 2021. New targets acquired: Improving locus recovery from the Angiosperms353 probe set. Appl. Plant Sci. 9, aps3.11420. 10.1002/aps3.11420

Mendez-Reneau, J., Gordon Burleigh, J., Sigel, E.M., 2023. Target Capture Methods Offer Insight into the Evolution of Rapidly Diverged Taxa and Resolve Allopolyploid Homeologs in the Fern Genus Polypodium s.s. Syst. Bot. 48, 96–109. 10.1600/036364423X16758873924135

Mitchell, N., Lewis, P.O., Lemmon, E.M., Lemmon, A.R., Holsinger, K.E., 2017. Anchored phylogenomics improves the resolution of evolutionary relationships in the rapid radiation of *Protea* L. Am. J. Bot. 104, 102–115. 10.3732/ajb.1600227

Nauheimer, L., Weigner, N., Joyce, E., Crayn, D., Clarke, C., Nargar, K., 2021. HybPhaser: A workflow for the detection and phasing of hybrids in target capture data sets. Appl. Plant Sci. 9. 10.1002/aps3.11441

Nicholls, J.A., Pennington, R.T., Koenen, E.J., Hughes, C.E., Hearn, J., Bunnefeld, L., Dexter, K.G., Stone, G.N., Kidner, C.A., 2015. Using targeted enrichment of nuclear genes to increase phylogenetic resolution in the neotropical rain forest genus Inga (Leguminosae: Mimosoideae). Front. Plant Sci. 6. 10.3389/fpls.2015.00710

Ning, W., Meudt, H.M., Nicolas, A.N., Plunkett, G.M., Heenan, P.B., Lee, W.G., Tate, J.A., 2026. Resolving reticulate evolutionary histories of polyploid species of *Azorella* (Apiaceae) endemic to New Zealand. Mol. Phylogenet. Evol. 214, 108469. 10.1016/j.ympev.2025.108469

Nurk, S., Meleshko, D., Korobeynikov, A., Pevzner, P.A., 2017. metaSPAdes: a new versatile metagenomic assembler. Genome Res. 27, 824–834. 10.1101/gr.213959.116

Ortiz, E.M., Höwener, A., Shigita, G., Raza, M., Maurin, O., Zuntini, A., Forest, F., Baker, W.J., Schaefer, H., 2026. A Novel Phylogenomics Pipeline Reveals Extensive Topological Conflict in the Evolution of the Angiosperm Order Cucurbitales. Syst. Biol. syag046. 10.1093/sysbio/syag046

Otto, S.P., 2007. The Evolutionary Consequences of Polyploidy. Cell 131, 452–462. 10.1016/j.cell.2007.10.022

Otto, S.P., Whitton, J., 2000. POLYPLOID INCIDENCE AND EVOLUTION. Annu. Rev. Genet. 34, 401–437. 10.1146/annurev.genet.34.1.401

Oxelman, B., Brysting, A.K., Jones, G.R., Marcussen, T., Oberprieler, C., Pfeil, B.E., 2017. Phylogenetics of Allopolyploids. Annu. Rev. Ecol. Evol. Syst. 48, 543–557. 10.1146/annurev-ecolsys-110316-022729

Patel, N., Medina, R., Williams, L.D., Lemieux, O., Goffinet, B., Johnson, M.G., 2023. Frequent allopolyploidy with distant progenitors in the moss genera Physcomitrium and Entosthodon (Funariaceae) identified via subgenome phasing of targeted nuclear genes. Evolution 77, 2561–2575. 10.1093/evolut/qpad171

Piñeiro, C., Pichel, J.C., 2024. Efficient phylogenetic tree inference for massive taxonomic datasets: harnessing the power of a server to analyze 1 million taxa. GigaScience 13, giae055. 10.1093/gigascience/giae055

Portik, D.M., Smith, L.L., Bi, K., 2016. An evaluation of transcriptome-based exon capture for frog phylogenomics across multiple scales of divergence (Class: Amphibia, Order: Anura). Mol. Ecol. Resour. 16, 1069–1083. 10.1111/1755-0998.12541

Ramsey, J., Schemske, D.W., 2002. Neopolyploidy in Flowering Plants. Annu. Rev. Ecol. Evol. Syst. 33, 589–639. 10.1146/annurev.ecolsys.33.010802.150437

Rautiainen, M., Marschall, T., 2020. GraphAligner: rapid and versatile sequence-to-graph alignment. Genome Biol. 21, 253. 10.1186/s13059-020-02157-2

Rognes, T., Flouri, T., Nichols, B., Quince, C., Mahé, F., 2016. VSEARCH: a versatile open source tool for metagenomics. PeerJ 4, e2584. 10.7717/peerj.2584

Rothfels, C.J., 2021. Polyploid phylogenetics. New Phytol. 230, 66–72. 10.1111/nph.17105

Scheunert, A., Lautenschlager, U., Ott, T., Oberprieler, C., 2023. Nano-Strainer: A workflow for the identification of single-copy nuclear loci for plant systematic studies, using target capture kits and Oxford Nanopore long reads. Ecol. Evol. 13, e10190. 10.1002/ece3.10190

Sigel, E.M., Mendez-Reneau, J.I., Sutherland, B.L., Schwartsburd, P.B., Holt, S.D., Beck, J.B., 2025. Being ghosted: determining the progenitor genomes and biogeographic origin of the invasive fern giant salvinia. Biol. Invasions 27, 121. 10.1007/s10530-025-03580-x

Singh, U., Wurtele, E.S., 2021. orfipy: a fast and flexible tool for extracting ORFs. Bioinformatics 37, 3019–3020. 10.1093/bioinformatics/btab090

Šlenker, M., Kantor, A., Marhold, K., Schmickl, R., Mandáková, T., Lysak, M.A., Perný, M., Caboňová, M., Slovák, M., Zozomová-Lihová, J., 2021. Allele Sorting as a Novel Approach to Resolving the Origin of Allotetraploids Using Hyb-Seq Data: A Case Study of the Balkan Mountain Endemic Cardamine barbaraeoides. Front. Plant Sci. 12. 10.3389/fpls.2021.659275

Solís-Lemus, C., Bastide, P., Ané, C., 2017. PhyloNetworks: A Package for Phylogenetic Networks. Mol. Biol. Evol. 34, 3292–3298. 10.1093/molbev/msx235

Souvorov, A., Agarwala, R., 2021. SAUTE: sequence assembly using target enrichment. BMC Bioinformatics 22, 375. 10.1186/s12859-021-04174-9

Spielman, S.J., Wilke, C.O., 2015. Pyvolve: A Flexible Python Module for Simulating Sequences along Phylogenies. PLOS ONE 10, e0139047. 10.1371/journal.pone.0139047

Steenwyk, J.L., Buida, T.J., Li, Y., Shen, X.-X., Rokas, A., 2020. ClipKIT: A multiple sequence alignment trimming software for accurate phylogenomic inference. PLOS Biol. 18, e3001007. 10.1371/journal.pbio.3001007

Sukumaran, J., Holder, M.T., 2010. DendroPy: a Python library for phylogenetic computing. Bioinformatics 26, 1569–1571. 10.1093/bioinformatics/btq228

Thomas, A.E., Igea, J., Meudt, H.M., Albach, D.C., Lee, W.G., Tanentzap, A.J., 2021. Using target sequence capture to improve the phylogenetic resolution of a rapid radiation in New Zealand Veronica. Am. J. Bot. 108, 1289–1306. 10.1002/ajb2.1678

Tiley, G.P., Crowl, A.A., Manos, P.S., Sessa, E.B., Solís-Lemus, C., Yoder, A.D., Burleigh, J.G., 2024. Benefits and Limits of Phasing Alleles for Network Inference of Allopolyploid Complexes. Syst. Biol. 73, 666–682. 10.1093/sysbio/syae024

Tseng, Y.-H., Kuo, L.-Y., Borokini, I., Fawcett, S., 2024. The role of deep hybridization in fern speciation: Examples from the Thelypteridaceae. Am. J. Bot. 111, e16388. 10.1002/ajb2.16388

Tumescheit, C., Firth, A.E., Brown, K., 2022. CIAlign: A highly customisable command line tool to clean, interpret and visualise multiple sequence alignments. PeerJ 10, e12983. 10.7717/peerj.12983

Virtanen, P., Gommers, R., Oliphant, T.E., Haberland, M., Reddy, T., Cournapeau, D., Burovski, E., Peterson, P., Weckesser, W., Bright, J., van der Walt, S.J., Brett, M., Wilson, J., Millman, K.J., Mayorov, N., Nelson, A.R.J., Jones, E., Kern, R., Larson, E., Carey, C.J., Polat, İ., Feng, Y., Moore, E.W., VanderPlas, J., Laxalde, D., Perktold, J., Cimrman, R., Henriksen, I., Quintero, E.A., Harris, C.R., Archibald, A.M., Ribeiro, A.H., Pedregosa, F., van Mulbregt, P., 2020. SciPy 1.0: fundamental algorithms for scientific computing in Python. Nat. Methods 17, 261–272. 10.1038/s41592-019-0686-2

Weitemier, K., Straub, S.C.K., Cronn, R.C., Fishbein, M., Schmickl, R., McDonnell, A., Liston, A., 2014. Hyb-Seq: Combining target enrichment and genome skimming for plant phylogenomics. Appl. Plant Sci. 2, 1400042. 10.3732/apps.1400042

Wood, T.E., Takebayashi, N., Barker, M.S., Mayrose, I., Greenspoon, P.B., Rieseberg, L.H., 2009. The frequency of polyploid speciation in vascular plants. Proc. Natl. Acad. Sci. 106, 13875–13879. 10.1073/pnas.0811575106

Woudstra, Y., Quatela, A.-S., Wagemaker, N.C., Ivanovic, S., Slotte, T., Meirmans, P., Gravendeel, B., Verhoeven, K.J., 2025. “Universal Hyb-Seq kits capture considerable intraspecific variation: Less is more in herbarium-inclusive molecular ecology.” 10.1101/2025.10.14.682325

Yang, Z., Liang, L., Xiang, W., Wu, Q., Wang, L., Ma, Q., 2025. Phylogenomic analyses re-evaluate the backbone of *Corylus* and unravel extensive signals of reticulate evolution. Mol. Phylogenet. Evol. 204, 108293. 10.1016/j.ympev.2025.108293

Zhang, C., Nielsen, R., Mirarab, S., 2025. ASTER: A Package for Large-Scale Phylogenomic Reconstructions. Mol. Biol. Evol. 42, msaf172. 10.1093/molbev/msaf172

