## Additional material and method for "NextPyper: a novel Pipeline for Assembling Target Capture Data in Polyploids"

#### 1. NextPyper benchmarking

The jupyter notebook detailing how the simulated sequences were generated and analyzed is found on Dryad under the name ‘Simulation_notebook’. Below we provide a short description of the benchmarked pipelines and describe the settings we applied. Unless specified, we kept default settings for each pipeline.

##### *1.1. HybPiper (Johnson et al., 2016).*

This true workhorse for analysing target capture data performs reference mapping to preselect reads that match the probes, speeding up de novo assembly with SPAdes. HybPiper uses the package EXONERATE (Slater and Birney, 2005) to identify contigs that align to the translated probe, trims the contigs to the boundaries of the probe, and discards contigs spanning <65% of the length of the target exon. If genes consist of multiple exons, assembled contigs are mapped onto the target gene and concatenated to generate a complete gene sequence called “stitched contig” (formerly called ‘supercontigs’ in HybPiper v. 1; see Jackson et al. 2023). Stitching is only executed in absence of multiple contigs containing long coding sequences that are putative paralogs. However, we could envisage that at low read coverage genes could be covered by partial assemblies from different homoeologs without any contig overlap. In such a case, HybPiper could incorrectly infer a paralogy-free scenario that would justify contig stitching. We investigated this potential effect on the production of chimeric scaffolds by comparing the assemblies with and without activating the stitching function (--no_stitched_contig). The HybPiper v2.3.2 ‘assemble’ module was run using BLASTx (Camacho et al., 2009) to map reads to the translated target sequences. The mapped reads were assembled de novo using SPAdes, with a coverage cutoff (--cov_cutoff) of 6× for single-allele datasets instead of the default threshold of 8× in order to cope with the lowest coverage simulations. We kept the sequence identity threshold for the EXONERATE alignment to the default value of 55 %, which in real data would guarantee the report of many off-target paralogous sequences. The modules ‘stats’, ‘retrieve_sequences’ and ‘paralog_retriever’ were run with default settings. The ‘paralog_retriever’ command was used to recover putatively paralogous sequences that have a high similarity to the probe, which could also be used to retrieve ohno/homoeologs. The ‘paralogs_all’ folder generated with this command contains all contigs at least 75% in length of the reference sequence. Supercontigs and paralogs were retrieved for the benchmarking.

##### *1.2. Captus (Ortiz et al., 2026).*

This pipeline is designed to analyse and integrate a range of high-throughput sequencing data types, including sequences generated from target capture, RNA-Seq, genome skimming, and high-depth whole genome sequencing. It is composed of four modules controlling read cleaning and assembling, scaffold to loci assignment, paralog filtering and alignment building. Raw reads cleaning is performed by BBDUK from BBTOOLS (https://bbmap.org), which removes adaptors, low quality reads and leading and trailing bases with low PHRED scores. The clean reads are assembled with MEGAHIT (Li et al., 2015), a de novo assembler designed for large and complex metagenomics data. Captus uses the package Scipio (Hatje et al., 2011) to perform protein extraction from the scaffolds against the probes either as amino acid sequences or as coding sequences in nucleotides. Scipio corrects frameshifts and analyses splice patterns in order to predict the exon-intron boundaries and can cope with loci assembled over multiple contigs in fragmented assemblies. Scaffolds that match the probe sequences above user-defined minimum identity and sequencing depth threshold are all retrieved. If several matches are found for a single target locus, they are ranked from most to least similar and complete as compared to the probe sequence. In default settings, Captus concatenates partial matches to a target probe that are scattered across multiple contigs if their structure and overlap are compatible and if they share the same rank. Finally, alignments are performed with MAFFT (Katoh and Standley, 2013). When running Captus, we modified the default Scipio settings in order to maximise homoeolog retrieval: minimum identity percentage to the reference proteins of 60% (--nuc_min_identity) and increased paralog tolerance to 1000 (--paralog_tolerance) which should disable paralog filtering based on similarity to the probe. We did not execute the last step of the pipeline that gathers all the extracted sequence across the samples and builds a FASTA file per marker by disabling features that generate alignments (--collect_only) and remove paralogs (--max_paralogs -1). We tested the effect of joining distinct contigs on the production of chimeric sequences by turning on and off the --disable_stitching flag. To the best of our knowledge, Captus has never been applied in the frame of polyploidy studies. From an analytical point of view, Captus and HybPiper workflows largely overlap, although they deploy distinct technical solutions. Both pipelines have been compared on their ability in recovering complete HybSeq sequences obtained with custom probes for samples from the genus *Thladiantha* (Cucurbitaceae) (Ortiz et al., 2026) and on simulated data (Raza et al., 2023). Captus showed superior performances in terms of number of recovered loci and sequence recovery length. Moreover, when dealing with supernumerary copies, Captus seems to return all copies that pass its filters, whereas in HybPiper some of the SPAdes scaffolds are apparently removed even when asked to retrieve all paralogs. Consequently, Captus could be an improvement over HybPiper for obtaining a large complement of ohno/homoeologs in target capture data and therefore was included in our benchmark. Among the possible outcomes of the pipeline, we included the concatenation of exons, introns and flanking regions (genes_flanked) in the benchmark.

##### *1.3. HybPhaser (Nauheimer et al., 2021).*

Built as an extension to the de novo assembly of HybPiper, HybPhaser v2.0 consists of a collection of Bash and R scripts arranged into a workflow that aims to detect hybrids in target capture data sets and phase reads into parental lineages. Several modules compute the following steps: (1) assessment of heterozygous sites in assembled sequences from HybPiper to remove paralogs and detect putative hybrid accessions; (2) selection of representative samples of major clades that could be involved in hybridisation; (3) phasing of potential hybrids identified in (1) by mapping their reads against the potential unphased parental samples; (4) de novo assembly of phased reads using HybPiper.

The pipeline starts by performing reference mapping with BWA (Li and Durbin, 2009) and flags a locus as containing paralogs when it displays an unusually high proportion of SNPs compared to other loci. Reads from paralog free loci that show the highest heterozygosity are identified as candidate hybrids. Hybrid/allopolyploid samples contain reads from divergent parental clades, which can be detected by mapping sequence reads to multiple references simultaneously. If the references are chosen carefully, reads from hybrid/allopolyploid samples will associate with parental clades. The onus is on the user to select suitable reference for phasing. BBSplit (BBMap; https://sourceforge.net/projects/bbmap/) is used to map reads simultaneously to the indicated reference clades and record the proportion of reads matching them. Reads of diploid samples with non-hybrid origin are expected to map to a single clade reference, whereas the reads of hybrid/allopolyploids samples should map to one or several clades, depending on the parental divergence levels. Phasing is performed by separating the reads associated with different clades. Phased reads sets are then passed to HybPiper for de novo assembly and exon extraction in order to construct sequences resembling parental haplotypes. The shortcomings of this approach have been highlighted in the original publication. In brief, phasing is expected to be effective when the dataset contains samples closely related to the parental lineages, that would enable efficient read mapping. Conversely, phasing would be impaired if the reference accessions for mapping were poorly assembled, which would result in shorter sequences and low locus coverage. By design, HybPhaser is not capable of recovering ohnologs. It has been successfully applied to infer the parentage of allotetraploid species (e.g. Masters et al. 2024; Mohn and Yang 2026). Because HybPhaser requires decisions from the investigator during runtime, it is not amenable to batch computing, and thus could not be included in our grid test for ploidy, reference-target divergence and sequencing depth in simulated data. Consequently, we have evaluated it at the tree depth that would be relevant in many biological applications — i.e., for a tree depth of 10 Myr and a read depth of 100×. We assembled the sequences from the simulated reads with HybPiper, selecting all polyploids as putative hybrids and all diploids as putative parental lineages.

##### *1.4. SORTER2 (SORTER2-Toolkit v2.0, Mendez-Reneau et al. 2023).*

This pipeline aims to resolve multiple gene copies (paralogs, homoeologs or introgressed alleles) from target capture datasets with an allele phasing approach. In case of allopolyploids, it attempts to assign the phased copies to their putative progenitors, if these putative parents are present in the dataset. The pipeline consists of three stages: (1) Raw paired-end reads are trimmed with TrimGalore (https://github.com/FelixKrueger/TrimGalore) and assembled de novo with SPAdes. Scaffolds-locus correspondence is identified by mapping the assembled sequences to the probes with BWA. For each locus/sample combination, scaffolds are clustered with USEARCH (Edgar, 2010) at 99% identity in order to collapse heterozygous variants into a single consensus sequence that might originate from allelic variants, highly similar paralogs and sequencing errors. At each locus, consensus sequences are further clustered across accessions at a lower identity (i.e., 70-90%), in order to identify sets of sequences that correspond to the same paralog/homoeolog/contaminant group. (2) It processes diploid accessions separately in order to resolve bi-allelic haplotypes. Trimmed reads are mapped with BWA to the consensus sequences and alleles are phased with SAMtools phase. (3) It focuses on the allopolyploids and performs allele phasing as in the second stage. The phased sequences are then assigned to the diploid alleles (putative progenitors) using the USEARCH algorithm at a 90% minimum similarity threshold. The pipeline was designed to be applicable to allopolyploids of high-level ploidy, but has so far only been applied to tetraploid samples. It has been instrumental in separating the homoeologous sequences and identifying putative extant and extinct parental lineages in allotetraploids ferns (Mendez-Reneau et al., 2023; Sigel et al., 2025). Phased orthologs obtained after running the *stage2* script were included in the benchmark.

*NextPyper.—* Parameters in SAUTE (Souvorov and Agarwala, 2021) were set differently in the simulated and empirical data (see main text). When running NextPyper on the simulated data, we set the depth filter to *absolute* mode (see the *Depth filtering of sequences* section below), with a threshold of 4. The default mode uses a dynamic depth filter that automatically calculates the depth threshold from the structure of the dataset. Such an approach is not suitable for simulated data where the uniform coverage tends to produce very narrow distributions; this filters out an excessive amount of sequences. Additionally, since the simulated dataset does not include off-target reads, we set “filter_low_dp_comps” to false, which disables a depth-based heuristic that detects and filters off-target components during SAUTE Assembly Targets (SATs) assembly.

#### 2. Building the *Azorella* subgenome tree

The jupyter notebook detailing most of the steps of the empirical analysis is found on Dryad under the name ‘Azorella_notebook’.

The target enrichment sequencing data were downloaded from the NCBI BioProject PRJNA885464 (https://www.ncbi.nlm.nih.gov/bioproject/PRJNA885464/) and processed with NextPyper using default parameter settings. Exonic alignments generated by NextPyper for the small set (see main manuscript) were processed by filtering out small scaffolds that spanned less than a fifth of the length of the alignment or were less than 100 nucleotides (nt) in length. Following this filtering, we preserved alignments containing more than 30 sequences and aligned them with MAFFT using parameters suited for fragmented assemblies (‘--ep 0 --genafpair --maxiterate 1000 --reorder’). We further cropped poorly aligned sequence ends and removed sequences that were too divergent or too short with CIAlign (Tumescheit et al., 2022) (‘-crop_ends --crop_divergent --remove_short’). We then trimmed gappy sites with ClipKit (‘-m smart-gap’) (Steenwyk et al., 2020) and built preliminary multi-labelled bifurcating gene trees (MUL-trees) with VeryFastTree (Piñeiro and Pichel, 2024) (‘-nt -pseudo -gtr -gamma -nosupport’). Abnormal long branches within ingroups were detected with TreeShrink (Mai and Mirarab, 2018) with centroid rerooting (‘--centroid’) and their corresponding sequences were removed from the Multiple sequence alignments (MSAs). Postprocessed MSAs were realigned and their gene tree constructed as before. The root of a MUL-tree was temporarily set with toytree (Eaton, 2020) on the most divergent outgroup sequence within each alignment; in absence of outgroup we used the most divergent ingroup sequence. Divergence was computed as the sequences pair-wise distances using the K2p model in Goalign (Lemoine and Gascuel, 2021). We detected outparalogs, i.e., copies that emerged from a duplication that predated the ingroup diversification (Sonnhammer and Koonin, 2002), by implementing a procedure inspired by TreSpEx (Struck, 2014) that split the MUL-tree at internal branches that were longer than a user defined threshold. At a given tree, we first computed the minimum distance between the leaves and the selected outgroup and defined the length threshold as three times the minimum distance. Internal branches longer than the threshold were pruned using toytree, creating one or several subtrees. The corresponding sequences were grouped according to subtree membership. When a group ended up without an outgroup sequence, it received an outgroup copy from a different group, if the outgroup sequence was present. In case of several outgroup sequences, we passed the least distant sequences as measured with the K2p distance. After outparalogy inference, alignments could still contain inparalogs that originated from duplications that happened after the clade’s diversification (Sonnhammer and Koonin, 2002), alleles and multiple variants due to sequencing errors. Supernumerary copies were randomly discarded in order to adjust the number of homoeologs in each alignment to the known ploidal levels.

We obtained 283 alignments containing at least 20 sequences that were longer than 100 nt. After realignment, the phasing of gene copies across loci into subgenomes was performed within the Bayesian framework with the homologizer (Freyman et al., 2023) method in RevBayes (Höhna et al., 2016). As convergence of the Markov chain Monte Carlo (MCMC) chain was not achievable in a reasonable number of generations with the full dataset, we analysed batches of 53 alignments. We needed to include common reference alignments in each batch that could link the subgenome assignment between batches. The minimum number of alignments that covered all expected homoeologs was four. In order to establish correspondences between batches, these four alignments were always included. We used the template available from github.com/wf8/homeolog_phasing to prepare a RevBayes control file containing prior associations between homoeolog sequences and subgenomes for each sample, proposal frequencies for swapping homoeologs between subgenomes, and standard priors for a general time-reversible substitution model. The MCMC was run for 100,000 generations. We varied the burn-in value for each individual analysis by visually confirming chains’ convergence in Tracer (Rambaut et al., 2018) and checking that for each batch the effective sample sizes exceeded 200. At least 25% of the samples were discarded, but in some instances the chain found a local optimum late in the run. In such a case, we visually identified the plateau and set the burn-in value accordingly. When a batch did not read convergence, the MCMC was re-run for 200,000 generations and checked again for convergence. Using the common alignments of the first batch as a phasing reference, we could rename all homoeolog sequences in order to consistently follow the same subgenome across batches. For each gene copy, we computed the joint maximum a posteriori (MAP) phase assignment and discarded genes with MAP score below 0.7. From the phased alignments, the final MUL-trees were constructed with IQ-TREE 2 (Minh et al., 2020) with automatic model detection via ModelFinder (Kalyaanamoorthy et al., 2017), exhaustive tree search mode (‘--allnni’) and 1000 ultrafast bootstrap (Hoang et al., 2018) replicates (‘-B 1000’) with the ‘-bnni’ option activate in order to reduce the risk of overestimating branch supports. A final round of site cleaning was performed during the IQ-TREE using the trimmed log-likelihood method (Liu et al., 2025) to remove the 2% of sites with the lowest log-likelihood values (‘--robust-phy 0.98 -wsl’). Gene trees were rooted on the outgroup using GNU parallel (Tange, 2011) and the root_tree function of PhyKIT (Steenwyk et al., 2021). The subgenome tree was inferred with ASTRAL-Pro 3 (Zhang et al., 2025). We calculated both the number of concordant and discordant bipartitions on each node of the subgenome tree and visualized concordance and conflict with phypartspiecharts.py and minorityreport.py (github.com/mossmatters/phyloscripts).

#### 3. K-mer selection heuristic for the SAUTE assembly

At shallow read coverages, only a small fraction of all the possible k-mers that are present in a locus is actually generated. With such a limitation in place, the small fraction does not enable all the k-mer reads to overlap with their adjoining k-mer in the locus by $k - 1$. Consequently, reads from the same locus fail to create connections in the De Bruijn graph, which in turn results in a fragmented assembly. The common solution to the fragmentation issue is to use a smaller k-mer size, which allows the resulting smaller k-mer set to represent all possible k-mers that are present in the locus.

Thus, we devised a heuristic that computes the k-mer sizes to use, targeting a given k-mer coverage for both SAUTE’s primary and secondary kmers. From the classic k-mer coverage formula, where $C$ is the mean coverage, $L$ is the mean read size, and $k$ is the k-mer size:

$$C_{k-mer} = C_{reads} \left( \frac{L - k + 1}{L} \right) \quad (1)$$



6

If we solve (1) for $k$, we obtain:

$$k = 1 + L\left(1 - \frac{C_{k-mer}}{C_{reads}}\right) (2)$$

Given a target k-mer coverage for both primary and secondary k-mers (by default 15 and 30), NextPyper uses equation (2) to compute the k-mer sizes to use, considering the observed mean read length and read coverage of the sample. The resulting k-mer sizes are adjusted to fulfill the following conditions: i) they are odd values; ii) they are bigger than a minimum size (by default, 49 for primary and 21 for secondary k-mers); and iii) they are contained within a range of the mean read length (by default, 0.35L - 0.6L for primary and 0.1L - 0.2L for secondary k-mers).

#### 4. Depth filtering of sequences

NextPyper’s depth filter, used at SATs and homologs filtering steps, provides 3 modes for filtering sequences based on observed coverage information: Absolute, Relative, and Dynamic.

1. *Absolute mode*: Sequences are filtered if their mean coverage is below a fixed minimum threshold that can be modified by the user.
2. *Relative mode*: A given proportion of the least covered sequences is filtered. The proportion can be changed by the user.
3. *Dynamic mode*: A hard threshold is computed from the sequences’ depth distribution as follows: $median(depths) - \beta * std(depths)$, where $\beta$ controls the stringency of the filter (by default 2). To make the filter more robust to outliers, the top and bottom 5% of the depth distribution are excluded from the computation. Then, sequences with a depth below the computed threshold are filtered out.

#### References


Bertrand, Y.J.K., Scheen, A.-C., Marcussen, T., Pfeil, B.E., De Sousa, F., Oxelman, B., 2015. Assignment of Homoeologs to Parental Genomes in Allopolyploids for Species Tree Inference, with an Example from Fumaria (Papaveraceae). Syst. Biol. 64, 448–471. https://doi.org/10.1093/sysbio/syv004

Camacho, C., Coulouris, G., Avagyan, V., Ma, N., Papadopoulos, J., Bealer, K., Madden, T.L., 2009. BLAST+: architecture and applications. BMC Bioinformatics 10, 421. https://doi.org/10.1186/1471-2105-10-421

Eaton, D.A.R., 2020. Toytree: A minimalist tree visualization and manipulation library for Python. Methods Ecol. Evol. 11, 187–191. https://doi.org/10.1111/2041-210X.13313

Edgar, R.C., 2010. Search and clustering orders of magnitude faster than BLAST. Bioinformatics 26, 2460–2461. https://doi.org/10.1093/bioinformatics/btq461

Freyman, W.A., Johnson, M.G., Rothfels, C.J., 2023. homologizer: Phylogenetic phasing of gene copies into polyploid subgenomes. Methods Ecol. Evol. 14, 1230–1244. https://doi.org/10.1111/2041-210X.14072

Hatje, K., Keller, O., Hammesfahr, B., Pillmann, H., Waack, S., Kollmar, M., 2011. Cross-species protein sequence and gene structure prediction with fine-tuned Webscipio 2.0 and Scipio. BMC Res. Notes 4, 265. https://doi.org/10.1186/1756-0500-4-265

Hoang, D.T., Chernomor, O., von Haeseler, A., Minh, B.Q., Vinh, L.S., 2018. UFBoot2: Improving the Ultrafast Bootstrap Approximation. Mol. Biol. Evol. 35, 518–522. https://doi.org/10.1093/molbev/msx281

Höhna, S., Landis, M.J., Heath, T.A., Boussau, B., Lartillot, N., Moore, B.R., Huelsenbeck, J.P., Ronquist, F., 2016. RevBayes: Bayesian Phylogenetic Inference Using Graphical Models and an Interactive Model-Specification Language. Syst. Biol. 65, 726–736. https://doi.org/10.1093/sysbio/syw021

Jackson, C., McLay, T., Schmidt-Lebuhn, A.N., 2023. hybpiper-nf and paragone-nf: Containerization and additional options for target capture assembly and paralog resolution. Appl. Plant Sci. 11, e11532. https://doi.org/10.1002/aps3.11532

Johnson, M.G., Gardner, E.M., Liu, Y., Medina, R., Goffinet, B., Shaw, A.J., Zerega, N.J.C., Wickett, N.J., 2016. HybPiper: Extracting coding sequence and introns for phylogenetics from high-throughput sequencing reads using target enrichment. Appl. Plant Sci. 4, 1600016. https://doi.org/10.3732/apps.1600016

Kalyaanamoorthy, S., Minh, B.Q., Wong, T.K.F., von Haeseler, A., Jermiin, L.S., 2017. ModelFinder: fast model selection for accurate phylogenetic estimates. Nat. Methods 14, 587–589. https://doi.org/10.1038/nmeth.4285

Katoh, K., Standley, D.M., 2013. MAFFT Multiple Sequence Alignment Software Version 7: Improvements in Performance and Usability. Mol. Biol. Evol. 30, 772–780. https://doi.org/10.1093/molbev/mst010

Köster, J., Rahmann, S., 2012. Snakemake—a scalable bioinformatics workflow engine. Bioinformatics 28, 2520–2522. https://doi.org/10.1093/bioinformatics/bts480

Lemoine, F., Gascuel, O., 2021. Gotree/Goalign: toolkit and Go API to facilitate the development of phylogenetic workflows. NAR Genomics Bioinforma. 3, lqab075. https://doi.org/10.1093/nargab/lqab075

Li, D., Liu, C.-M., Luo, R., Sadakane, K., Lam, T.-W., 2015. MEGAHIT: an ultra-fast single-node solution for large and complex metagenomics assembly via succinct de Bruijn graph. Bioinformatics 31, 1674–1676. https://doi.org/10.1093/bioinformatics/btv033

Li, H., Durbin, R., 2009. Fast and accurate short read alignment with Burrows–Wheeler transform. Bioinformatics 25, 1754–1760. https://doi.org/10.1093/bioinformatics/btp324

Liu, Q., Minh, B.Q., Lanfear, R., Charleston, M.A., Richards, S.A., Holland, B.R., 2025. Robust Phylogenetics. https://doi.org/10.1101/2025.04.01.646540

Mai, U., Mirarab, S., 2018. TreeShrink: fast and accurate detection of outlier long branches in collections of phylogenetic trees. BMC Genomics 19, 272. https://doi.org/10.1186/s12864-018-4620-2

Masters, L.E., Tomaszewska, P., Schwarzacher, T., Hackel, J., Zuntini, A.R., Heslop-Harrison, P., Vorontsova, M.S., 2024. Phylogenomic analysis reveals five independently evolved African forage grass clades in the genus Urochloa. Ann. Bot. 133, 725–742. https://doi.org/10.1093/aob/mcae022

Mendez-Reneau, J., Gordon Burleigh, J., Sigel, E.M., 2023. Target Capture Methods Offer Insight into the Evolution of Rapidly Diverged Taxa and Resolve Allopolyploid Homeologs in the Fern Genus Polypodium s.s. Syst. Bot. 48, 96–109. https://doi.org/10.1600/036364423X16758873924135

Mikheenko, A., Saveliev, V., Hirsch, P., Gurevich, A., 2023. WebQUAST: online evaluation of genome assemblies. Nucleic Acids Res. 51, W601–W606. https://doi.org/10.1093/nar/gkad406

Minh, B.Q., Schmidt, H.A., Chernomor, O., Schrempf, D., Woodhams, M.D., von Haeseler, A., Lanfear, R., 2020. IQ-TREE 2: New Models and Efficient Methods for Phylogenetic Inference in the Genomic Era. Mol. Biol. Evol. 37, 1530–1534. https://doi.org/10.1093/molbev/msaa015

Mohn, R.A., Yang, Y., 2026. Origin of subgenomes in the circumboreal, allopolyploid, carnivorous plant Drosera anglica. Am. J. Bot. 113, e70170. https://doi.org/10.1002/ajb2.70170

Nauheimer, L., Weigner, N., Joyce, E., Crayn, D., Clarke, C., Nargar, K., 2021. HybPhaser: A workflow for the detection and phasing of hybrids in target capture data sets. Appl. Plant Sci. 9. https://doi.org/10.1002/aps3.11441

Nurk, S., Meleshko, D., Korobeynikov, A., Pevzner, P.A., 2017. metaSPAdes: a new versatile metagenomic assembler. Genome Res. 27, 824–834. https://doi.org/10.1101/gr.213959.116

Ortiz, E.M., Höwener, A., Shigita, G., Raza, M., Maurin, O., Zuntini, A., Forest, F., Baker, W.J., Schaefer, H., 2026. A Novel Phylogenomics Pipeline Reveals Extensive Topological Conflict in the Evolution of the Angiosperm Order Cucurbitales. Syst. Biol. syag046. https://doi.org/10.1093/sysbio/syag046

Piñeiro, C., Pichel, J.C., 2024. Efficient phylogenetic tree inference for massive taxonomic datasets: harnessing the power of a server to analyze 1 million taxa. GigaScience 13, giae055. https://doi.org/10.1093/gigascience/giae055

Rambaut, A., Drummond, A.J., Xie, D., Baele, G., Suchard, M.A., 2018. Posterior Summarization in Bayesian Phylogenetics Using Tracer 1.7. Syst. Biol. 67, 901–904. https://doi.org/10.1093/sysbio/syy032

Raza, M., Ortiz, E.M., Schwung, L., Shigita, G., Schaefer, H., 2023. Resolving the phylogeny of Thladiantha (Cucurbitaceae) with three different target capture pipelines. BMC Ecol. Evol. 23, 75. https://doi.org/10.1186/s12862-023-02185-z

Sigel, E.M., Mendez-Reneau, J.I., Sutherland, B.L., Schwartsburd, P.B., Holt, S.D., Beck, J.B., 2025. Being ghosted: determining the progenitor genomes and biogeographic origin of the invasive fern giant salvinia. Biol. Invasions 27, 121. https://doi.org/10.1007/s10530-025-03580-x

Slater, G.S.C., Birney, E., 2005. Automated generation of heuristics for biological sequence comparison. BMC Bioinformatics 6, 31. https://doi.org/10.1186/1471-2105-6-31

Sonnhammer, E.L.L., Koonin, E.V., 2002. Orthology, paralogy and proposed classification for paralog subtypes. Trends Genet. 18, 619–620. https://doi.org/10.1016/S0168-9525(02)02793-2

Souvorov, A., Agarwala, R., 2021. SAUTE: sequence assembly using target enrichment. BMC Bioinformatics 22, 375. https://doi.org/10.1186/s12859-021-04174-9

Steenwyk, J.L., Buida, T.J., III, Labella, A.L., Li, Y., Shen, X.-X., Rokas, A., 2021. PhyKIT: a broadly applicable UNIX shell toolkit for processing and analyzing phylogenomic data. Bioinformatics 37, 2325–2331. https://doi.org/10.1093/bioinformatics/btab096

Steenwyk, J.L., Buida, T.J., Li, Y., Shen, X.-X., Rokas, A., 2020. ClipKIT: A multiple sequence alignment trimming software for accurate phylogenomic inference. PLOS Biol. 18, e3001007. https://doi.org/10.1371/journal.pbio.3001007

Struck, T.H., 2014. TreSpEx—Detection of Misleading Signal in Phylogenetic Reconstructions Based on Tree Information. Evol. Bioinforma. 10, EBO.S14239. https://doi.org/10.4137/EBO.S14239

Tange, O., 2011. GNU Parallel: The Command-Line Power Tool. Login USENIX Mag. 36.

Tumescheit, C., Firth, A.E., Brown, K., 2022. CIAlign: A highly customisable command line tool to clean, interpret and visualise multiple sequence alignments. PeerJ 10, e12983. https://doi.org/10.7717/peerj.12983

Wick, R.R., Schultz, M.B., Zobel, J., Holt, K.E., 2015. Bandage: interactive visualization of de novo genome assemblies. Bioinformatics 31, 3350–3352. https://doi.org/10.1093/bioinformatics/btv383

Zhang, C., Nielsen, R., Mirarab, S., 2025. ASTER: A Package for Large-Scale Phylogenomic Reconstructions. Mol. Biol. Evol. 42, msaf172. https://doi.org/10.1093/molbev/msaf172


### Supplementary Tables

**Table S1.** Programs used in NextPyper’s workflow v.1.0. For each program we indicate the SnakeMake (Köster and Rahmann, 2012) rule(s) that rely on it, the program’s version and the URL.

**Table S2.** Software used for the benchmarking and the evaluation of NextPyper on empirical data. For each program we indicate the program’s version and the URL.

**Tables S3-S8.** Comparison of MetaSPades (Nurk et al., 2017) and MEGAHIT (Li et al., 2015) on their abilities to assemble polyploid simulated data (see main text for a description of the simulation) across five read coverages (6×, 10×, 20×, 30×, 50×). We compared the assemblies against the gold standard sequences (from which the reads had been simulated) using QUAST (Mikheenko et al., 2023). We selected a single representative of each ploidal level (always the ‘A’ taxon). We report QUAST metrics for a diploid (S3), a tetraploid (S4), an hexaploid (S5), an octoploid (S6), a decaploid (S7) and a dodecaploid (S8)

**Table S9.** Pearson’s $r$ between gene length and NextPyper recovery rate for the single dodecaploid accession across all simulated read coverages and tree depths**.**

**Table S10.** Impact of reassembly and SAUTE assembly parameters on tribbles and recovery using the *Azorella* small empirical dataset. We report for each sample its ploidy, the number of recovered sequences, their N50, the number of recovered loci, the number of loci affected by tribbles, and the total tribble count. We evaluated different combinations of parameters, including the SAT coverage threshold in the initial assembly ($t$), and at reassembly ($t'$), and the ratio of primary k-mer between both assemblies ($k = k_{reasm} / k_{initial\,asm}$). Subtables labelled with ‘no-reassembly’ were performed without doing a second assembly step to handle the tribbles. **A** In the $t=0.2$ experiment, SAT coverage threshold was lowered to 20%. **B** The $t=0.5$ reports the results for the default SAT coverage threshold of 50%. The other two subtables report the results of experiments that tested the reassembly strategy: **C** making the reassembly more stringent, with lowering SAT coverage to 20% in the initial assembly, keeping constant the coverage at 50% during reassembly, while decreasing the k-mer size to 70% of the starting value ($t=0.2, t'=0.5, k=0.7$). **D** Making the assembly stringent from the start, using an SAT coverage threshold of 50% for both the initial assembly and the reassembly, and keeping the same k-mer size ($t=0.5, t'=0.5, k=1$). Here, we report the number of tribble-affected loci and total tribble count separately for the initial assembly and the re-assembly.

**Table S11.** Table presenting the results of a NextPyper run on the *Azorella* empirical dataset, using either the complete set of samples (large dataset including 112 samples), or a subset of 20 samples (small dataset). We report for each sample common to both datasets, its ploidy, the number of recovered sequences, their N50, the number of covered loci, the number of loci that are affected by tribbles and the total tribble count.

**Table S12.** Table presenting the results of a NextPyper run on the large *Azorella* empirical dataset (112 samples), using either the default settings that cap the number of variants originating from the same assembly graph component to 10 or using ploidal information. In the latter case, the threshold was set to half the ploidy, e.g., a maximum of five variants was kept for a given component in a decaploid. The selected variants have the highest k-mer coverage. Variants of the same length are not counted as different sequences, despite having different k-mer coverages, and are deemed allelic variants instead. Allelic variant sets are typically downsized to a single single per set during the allele collapse step. We report for each sample common to both datasets, its ploidy, the number of recovered sequences, their N50, the number of covered loci, the number of loci that are affected by tribbles and the total tribble count.

#### Supplementary Figures

**Fig. S1. A** Bandage (Wick et al., 2015) representation of two components from two assembly graphs of an Azorella decaploid individual matching the same probe. The component on the left-hand side was assembled by SAUTE with default parameters. It co-assembled a multitude of on- and off-target reads, producing a swarm of bubbles and dead-ends characteristic of a tribble. The component on the right-hand side was re-assembled from the same data with more stringent parameters. In line with the ploidal level, SAUTE resolved the component into five scaffolds.

**Fig. S2**. An empirical example of a component that produces chimeric scaffolds. The component originates from a SAUTE assembly of a decaploid sample from the *Azorella* dataset. It is resolved into five bona fide sequences (green paths) and four chimeric sequences (red paths). Each scaffold is produced by combining a short and a long node. Chimera are induced by the creation of three spurious nodes (in yellow) that force the combination of short and long nodes from different homoeologs. K-mer coverage and node length are indicated above the nodes.

**Fig. S3.** Genome tree from (Bertrand et al., 2015) used as template for gene tree simulation. Tip names indicate the ploidy of the sample and the copy index of the subgenome. The scale bar is in year units.

**Fig. S4.** Simulation results for the benchmarked pipelines at a low tree-depth of 1.0 Myr for the continuous dataset.

**Fig. S5.** Simulation results for the benchmarked pipelines at a low tree-depth of 1.5 Myr for the continuous dataset.

**Fig. S6.** Simulation results for the benchmarked pipelines at an intermediate tree-depth of 5.0 Myr for the continuous dataset.

**Fig. S7.** Simulation results for the benchmarked pipelines at an intermediate tree-depth of 7.0 Myr for the continuous dataset.

**Fig. S8.** Simulation results for the benchmarked pipelines at an intermediate tree-depth of 15.0 Myr for the continuous dataset.

**Fig. S9.** Simulation results for the benchmarked pipelines at a high tree-depth of 20.0 Myr for the continuous dataset.

**Fig. S10.** Simulation results for the benchmarked pipelines at a very high tree-depth of 40.0 Myr for the continuous dataset.

**Fig. S11.** Simulation results for the benchmarked pipelines at a very high tree-depth of 50.0 Myr for the continuous dataset.

**Fig. S12.** A heatmap depicting the comparative performance of HybPiper in recovering simulated loci across different ploidal levels, read coverages and tree-depths. We report the sum of the successful categories (unique, duplicated, fragmented success, i.e., the most relevant categories for a phylogenetic analysis).

**Fig. S13.** A heatmap depicting the comparative performance of Captus (see Fig. S12 for details) in recovering simulated loci across different ploidal levels, read coverages and tree-depths.

**Fig. S14.** A heatmap depicting the comparative performance of SORTER2 (see Fig. S12 for details) in recovering simulated loci across different ploidal levels, read coverages and tree-depths.

**Fig. S15.** A heatmap depicting the comparative performance of NextPyper (see Fig. S12 for details) in recovering simulated loci across different ploidal levels, read coverages and tree-depths.

**Fig. S16.** Simulation results for the benchmarked pipelines at a shallow tree-depth of 0.5 Myr for the single-split dataset.

**Fig. S17.** Simulation results for the benchmarked pipelines at a low tree-depth of 1.0 Myr for the single-split dataset.

**Fig. S18.** Simulation results for the benchmarked pipelines at a low tree-depth of 1.5 Myr for the single-split dataset. Hybpiper did not finish successfully.

**Fig. S19.** Simulation results for the benchmarked pipelines at an intermediate tree-depth of 3.0 Myr for the single-split dataset. Notice that the 3.0 Myr benchmark has moved from the low tree-depth category in the continuous simulation to the intermediate depth category for the single and double-split simulations. The reason is that the additional simulations do not model higher substitution rate introns and the template gene trees are therefore shorter.

**Fig. S20.** Simulation results for the benchmarked pipelines at an intermediate tree-depth of 5.0 Myr for the single-split dataset.

**Fig. S21.** Simulation results for the benchmarked pipelines at an intermediate tree-depth of 7.0 Myr for the single-split dataset.

**Fig. S22.** Simulation results for the benchmarked pipelines at an intermediate tree-depth of 10.0 Myr for the single-split dataset.

**Fig. S23.** Simulation results for the benchmarked pipelines at an intermediate tree-depth of 15.0 Myr for the single-split dataset.

**Fig. S24.** Simulation results for the benchmarked pipelines at a high tree-depth of 20.0 Myr for the single-split dataset.

**Fig. S25.** Simulation results for the benchmarked pipelines at a high tree-depth of 30.0 Myr for the single-split dataset.

**Fig. S26.** Simulation results for the benchmarked pipelines at a very high tree-depth of 40.0 Myr for the single-split dataset.



14

**Fig. S27.** Simulation results for the benchmarked pipelines at a very high tree-depth of 50.0 Myr for the single-split dataset.

**Fig. S28.** Simulation results for the benchmarked pipelines at a shallow tree-depth of 0.5 Myr for the double-split dataset.

**Fig. S29.** Simulation results for the benchmarked pipelines at a low tree-depth of 1.0 Myr for the double-split dataset.

**Fig. S30.** Simulation results for the benchmarked pipelines at a low tree-depth of 1.5 Myr for the double-split dataset.

**Fig. S31.** Simulation results for the benchmarked pipelines at an intermediate tree-depth of 3.0 Myr for the double-split dataset.

**Fig. S32.** Simulation results for the benchmarked pipelines at an intermediate tree-depth of 5.0 Myr for the double-split dataset. SORTER2 did not finish successfully.

**Fig. S33.** Simulation results for the benchmarked pipelines at an intermediate tree-depth of 7.0 Myr for the double-split dataset.

**Fig. S34.** Simulation results for the benchmarked pipelines at an intermediate tree-depth of 10.0 Myr for the double-split dataset.

**Fig. S35.** Simulation results for the benchmarked pipelines at an intermediate tree-depth of 15.0 Myr for the double-split dataset.

**Fig. S36.** Simulation results for the benchmarked pipelines at a high tree-depth of 20.0 Myr for the double-split dataset.

**Fig. S37.** Simulation results for the benchmarked pipelines at a high tree-depth of 30.0 Myr for the double-split dataset.

**Fig. S38.** Simulation results for the benchmarked pipelines at a very high tree-depth of 40.0 Myr for the double-split dataset.

**Fig. S39.** Simulation results for the benchmarked pipelines at a very high tree-depth of 50.0 Myr for the single-split dataset.
