## Supplementary figures for "NextPyper: a novel Pipeline for Assembling Target Capture Data in Polyploids"

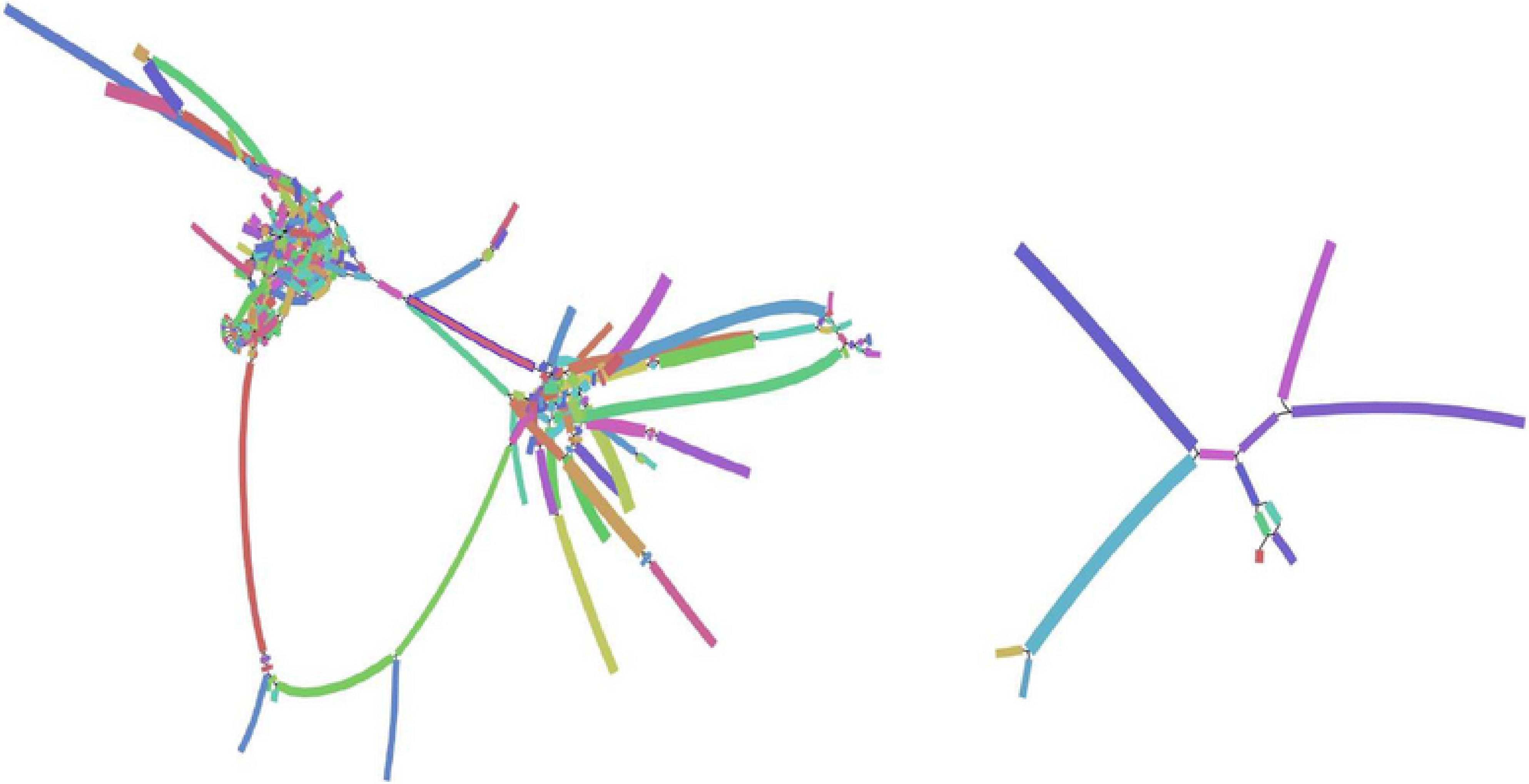

Figure S1

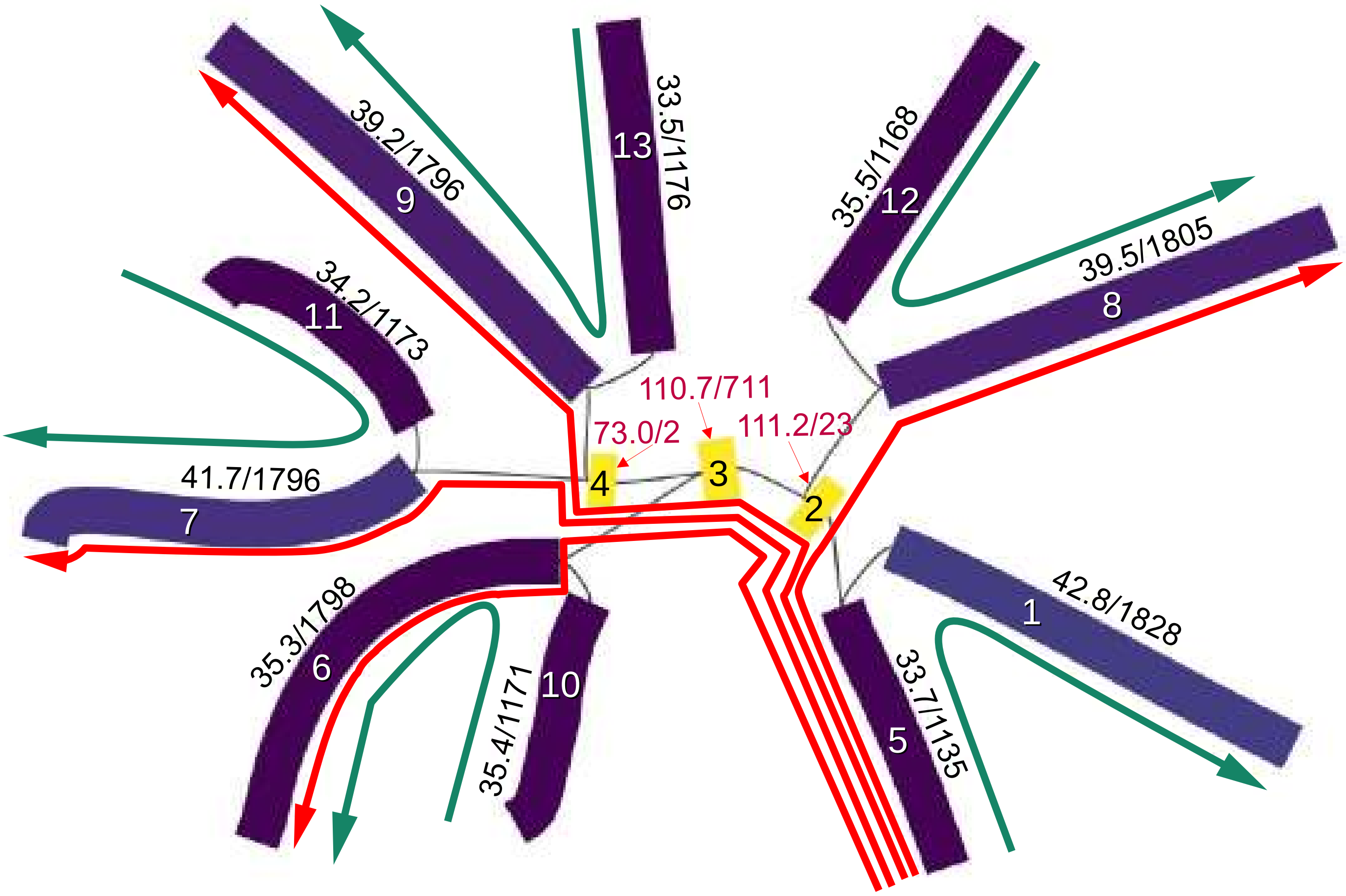

39.2/1796
9
33.5/1176
13
35.5/1168
12
39.5/1805
8
34.2/1173
11
41.7/1796
7
110.7/711
3
73.0/2
4
111.2/23
2
42.8/1828
1
33.7/1135
5
35.3/1798
6
35.4/1171
10


Figure S2

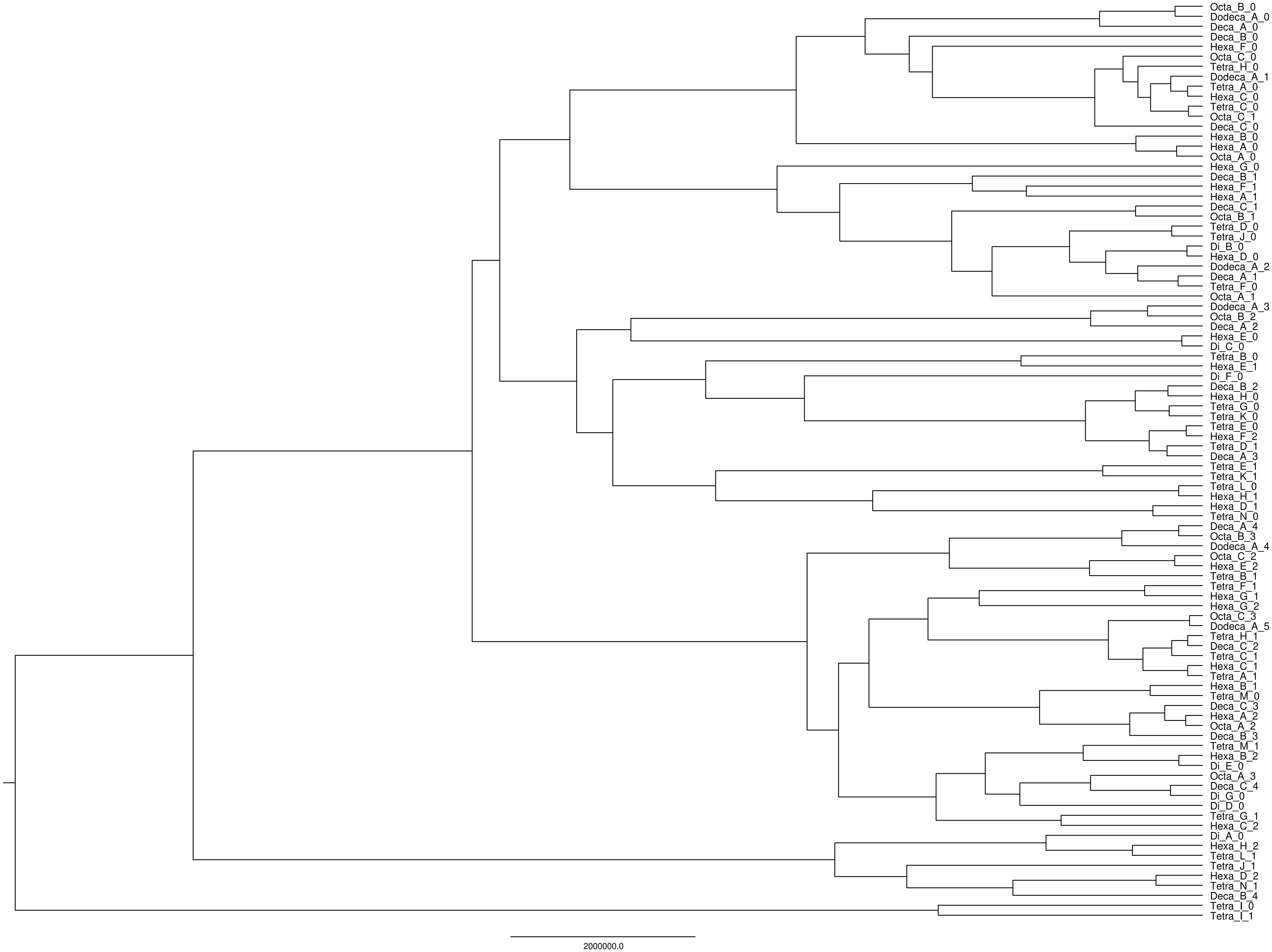

Octa_B_0
Dodeca_A_0
Deca_A_0
Deca_B_0
Hexa_F_0
Octa_C_0
Tetra_H_0
Dodeca_A_1
Tetra_A_0
Hexa_C_0
Tetra_C_0
Octa_C_1
Deca_C_0
Hexa_B_0
Hexa_A_0
Octa_A_0
Hexa_G_0
Deca_B_1
Hexa_F_1
Hexa_A_1
Deca_C_1
Octa_B_1
Tetra_D_0
Tetra_J_0
Di_B_0
Hexa_D_0
Dodeca_A_2
Deca_A_1
Tetra_F_0
Octa_A_1
Dodeca_A_3
Octa_B_2
Deca_A_2
Hexa_E_0
Di_C_0
Tetra_B_0
Hexa_E_1
Di_F_0
Deca_B_2
Hexa_H_0
Tetra_G_0
Tetra_K_0
Tetra_E_0
Hexa_F_2
Tetra_D_1
Deca_A_3
Tetra_E_1
Tetra_K_1
Tetra_L_0
Hexa_H_1
Hexa_D_1
Tetra_N_0
Deca_A_4
Octa_B_3
Dodeca_A_4
Octa_C_2
Hexa_E_2
Tetra_B_1
Tetra_F_1
Hexa_G_1
Hexa_G_2
Octa_C_3
Dodeca_A_5
Tetra_H_1
Deca_C_2
Tetra_C_1
Hexa_C_1
Tetra_A_1
Hexa_B_1
Tetra_M_0
Deca_C_3
Hexa_A_2
Octa_A_2
Deca_B_3
Tetra_M_1
Hexa_B_2
Di_E_0
Octa_A_3
Deca_C_4
Di_G_0
Di_D_0
Tetra_G_1
Hexa_C_2
Di_A_0
Hexa_H_2
Tetra_L_1
Tetra_J_1
Hexa_D_2
Tetra_N_1
Deca_B_4
Tetra_I_0
Tetra_I_1
2000000.0


Figure S3

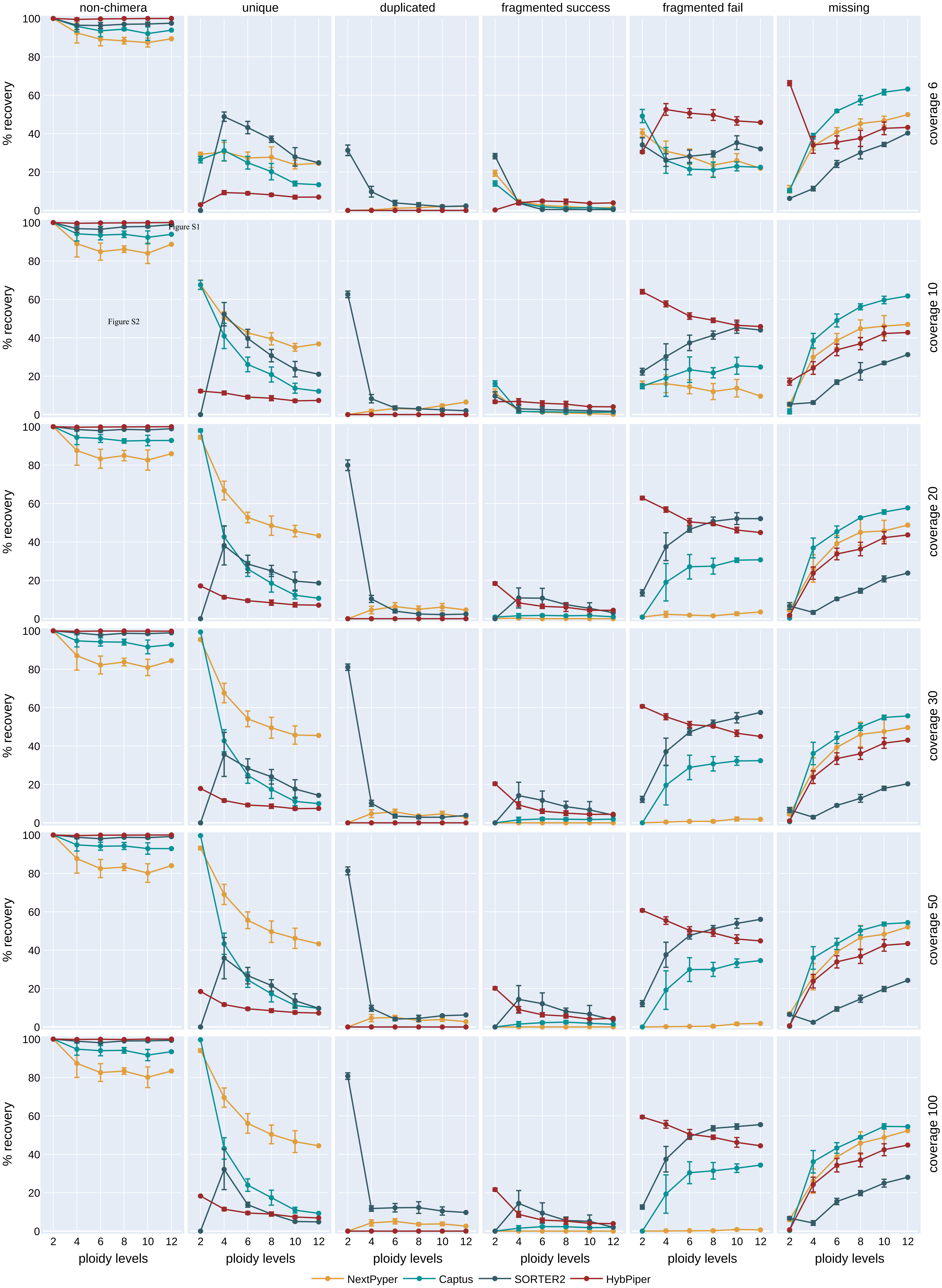

non-chimera
unique
duplicated
fragmented success
fragmented fail
missing
% recovery
100
80
60
40
20
0
coverage 6
coverage 10
coverage 20
coverage 30
coverage 50
coverage 100
Figure S1
Figure S2
2 4 6 8 10 12
ploidy levels
NextPyper
Captus
SORTER2
HybPiper


Figure S4

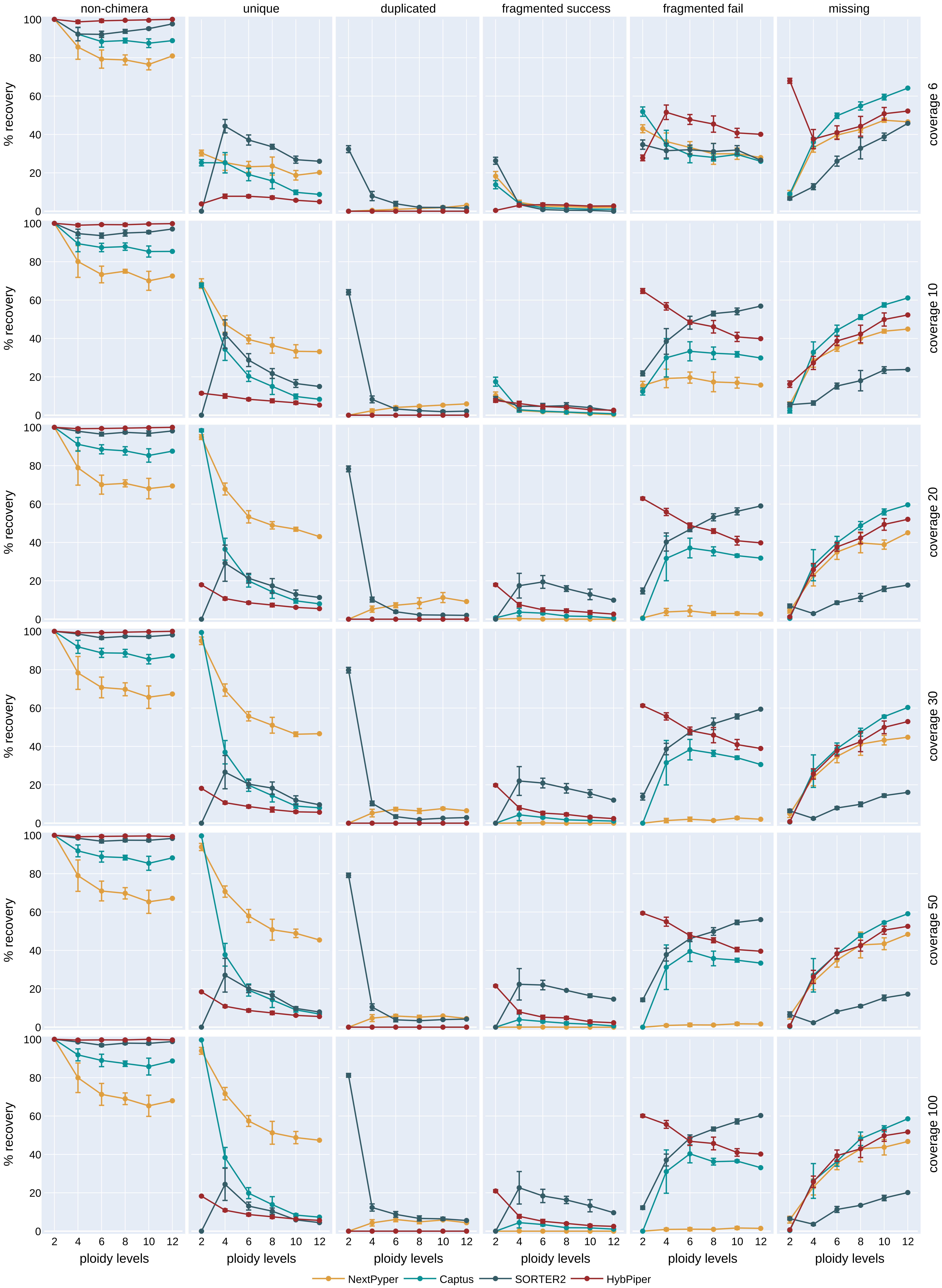

non-chimera
unique
duplicated
fragmented success
fragmented fail
missing
% recovery
100
80
60
40
20
0
coverage 6
% recovery
100
80
60
40
20
0
coverage 10
% recovery
100
80
60
40
20
0
coverage 20
% recovery
100
80
60
40
20
0
coverage 30
% recovery
100
80
60
40
20
0
coverage 50
% recovery
100
80
60
40
20
0
coverage 100
2 4 6 8 10 12
ploidy levels
2 4 6 8 10 12
ploidy levels
2 4 6 8 10 12
ploidy levels
2 4 6 8 10 12
ploidy levels
2 4 6 8 10 12
ploidy levels
2 4 6 8 10 12
ploidy levels
NextPyper
Captus
SORTER2
HybPiper


Figure S5

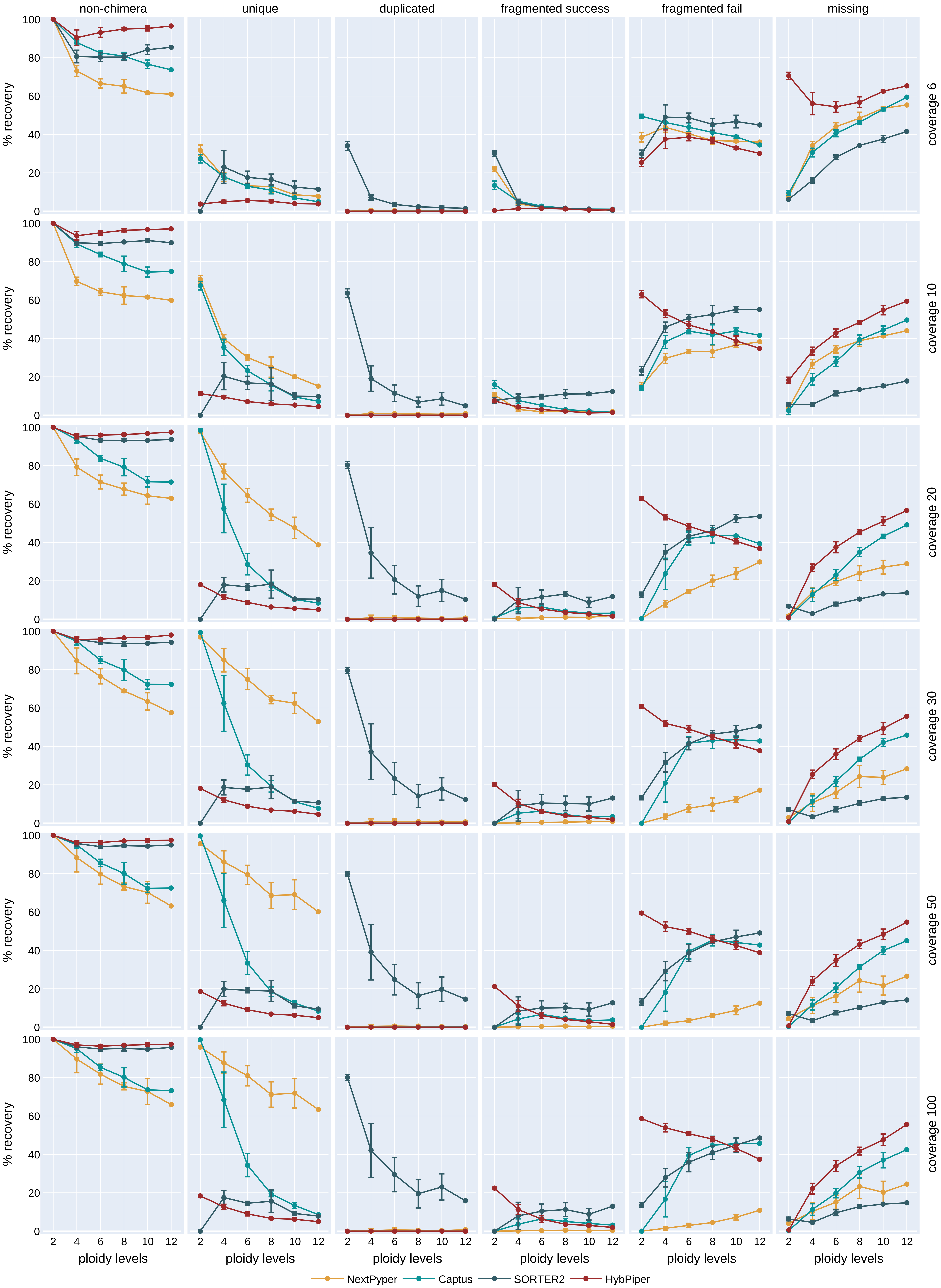

non-chimera
unique
duplicated
fragmented success
fragmented fail
missing
% recovery
100
80
60
40
20
0
coverage 6
% recovery
100
80
60
40
20
0
coverage 10
% recovery
100
80
60
40
20
0
coverage 20
% recovery
100
80
60
40
20
0
coverage 30
% recovery
100
80
60
40
20
0
coverage 50
% recovery
100
80
60
40
20
0
coverage 100
2 4 6 8 10 12
ploidy levels
2 4 6 8 10 12
ploidy levels
2 4 6 8 10 12
ploidy levels
2 4 6 8 10 12
ploidy levels
2 4 6 8 10 12
ploidy levels
2 4 6 8 10 12
ploidy levels
NextPyper
Captus
SORTER2
HybPiper


Figure S6

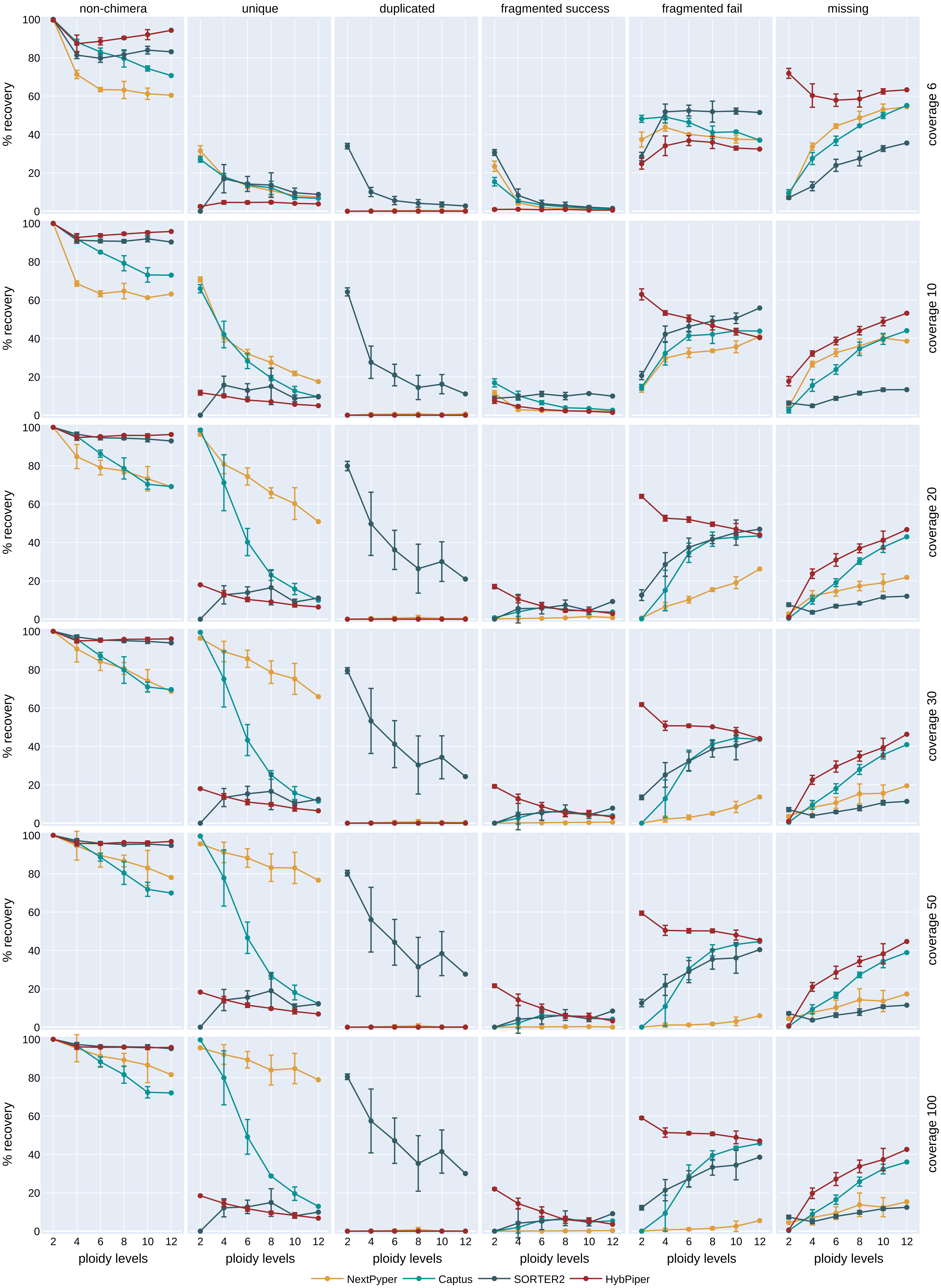

non-chimera
unique
duplicated
fragmented success
fragmented fail
missing
% recovery
100
80
60
40
20
0
coverage 6
% recovery
100
80
60
40
20
0
coverage 10
% recovery
100
80
60
40
20
0
coverage 20
% recovery
100
80
60
40
20
0
coverage 30
% recovery
100
80
60
40
20
0
coverage 50
% recovery
100
80
60
40
20
0
coverage 100
2 4 6 8 10 12
ploidy levels
2 4 6 8 10 12
ploidy levels
2 4 6 8 10 12
ploidy levels
2 4 6 8 10 12
ploidy levels
2 4 6 8 10 12
ploidy levels
2 4 6 8 10 12
ploidy levels
NextPyper
Captus
SORTER2
HybPiper


Figure S7

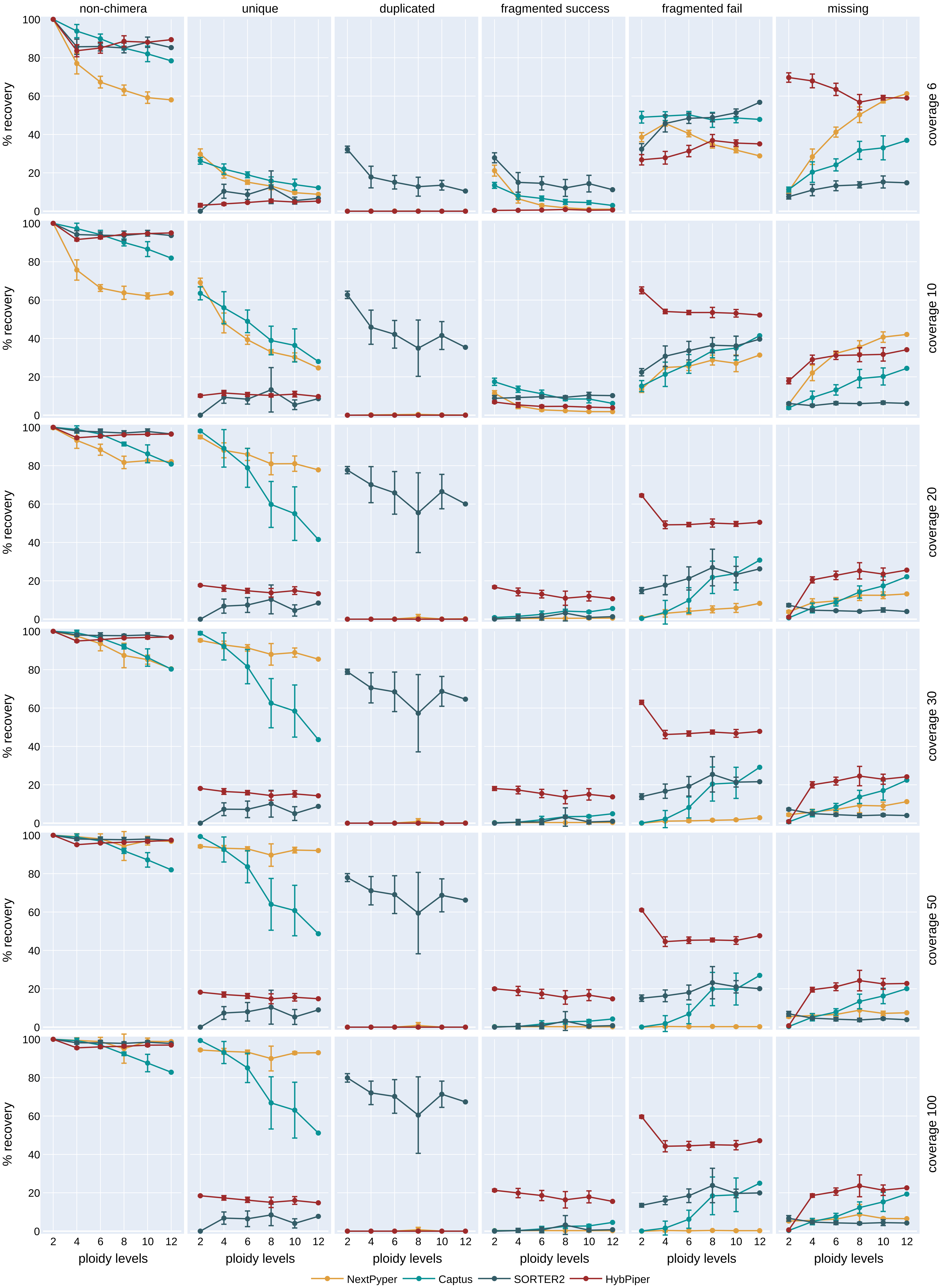

non-chimera
unique
duplicated
fragmented success
fragmented fail
missing
% recovery
0
20
40
60
80
100
coverage 6
% recovery
0
20
40
60
80
100
coverage 10
% recovery
0
20
40
60
80
100
coverage 20
% recovery
0
20
40
60
80
100
coverage 30
% recovery
0
20
40
60
80
100
coverage 50
% recovery
0
20
40
60
80
100
coverage 100
2 4 6 8 10 12
ploidy levels
2 4 6 8 10 12
ploidy levels
2 4 6 8 10 12
ploidy levels
2 4 6 8 10 12
ploidy levels
2 4 6 8 10 12
ploidy levels
2 4 6 8 10 12
ploidy levels
NextPyper
Captus
SORTER2
HybPiper


Figure S8

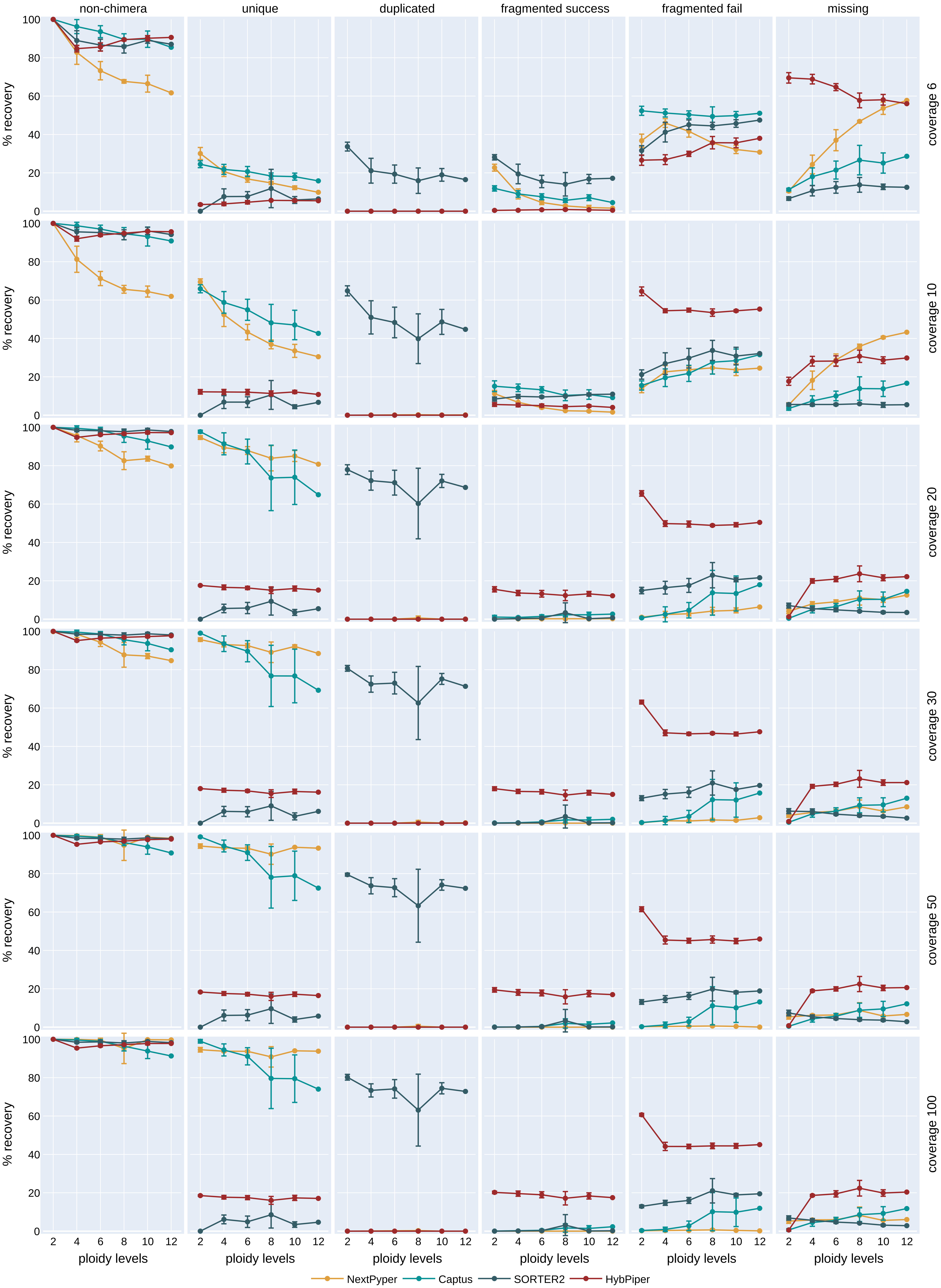

non-chimera
unique
duplicated
fragmented success
fragmented fail
missing
% recovery
100
80
60
40
20
0
coverage 6
% recovery
100
80
60
40
20
0
coverage 10
% recovery
100
80
60
40
20
0
coverage 20
% recovery
100
80
60
40
20
0
coverage 30
% recovery
100
80
60
40
20
0
coverage 50
% recovery
100
80
60
40
20
0
coverage 100
2 4 6 8 10 12
ploidy levels
2 4 6 8 10 12
ploidy levels
2 4 6 8 10 12
ploidy levels
2 4 6 8 10 12
ploidy levels
2 4 6 8 10 12
ploidy levels
2 4 6 8 10 12
ploidy levels
NextPyper
Captus
SORTER2
HybPiper


Figure S9

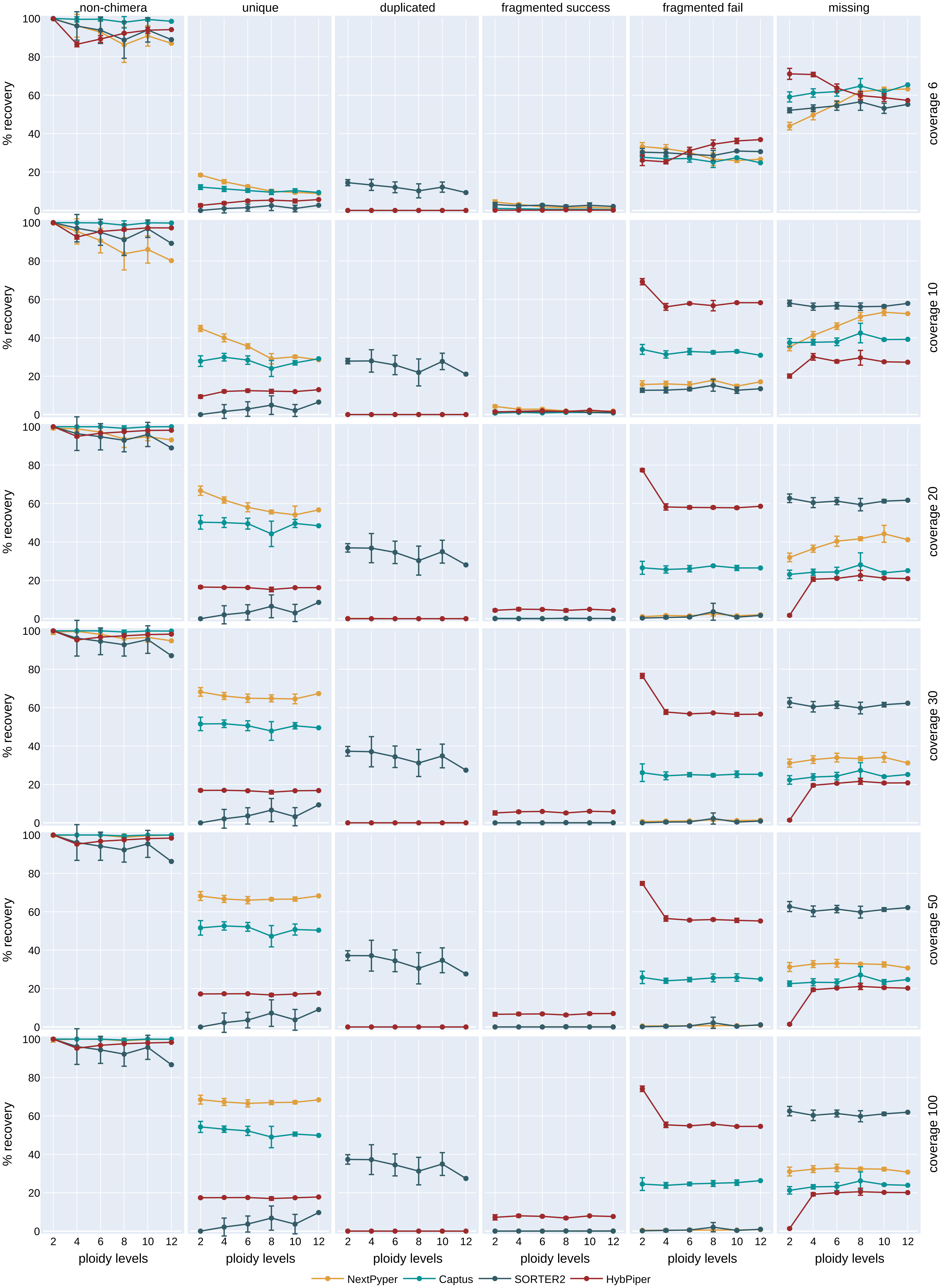

non-chimera
unique
duplicated
fragmented success
fragmented fail
missing
% recovery
0 20 40 60 80 100
coverage 6
coverage 10
coverage 20
coverage 30
coverage 50
coverage 100
2 4 6 8 10 12
ploidy levels
NextPyper
Captus
SORTER2
HybPiper


Figure S10

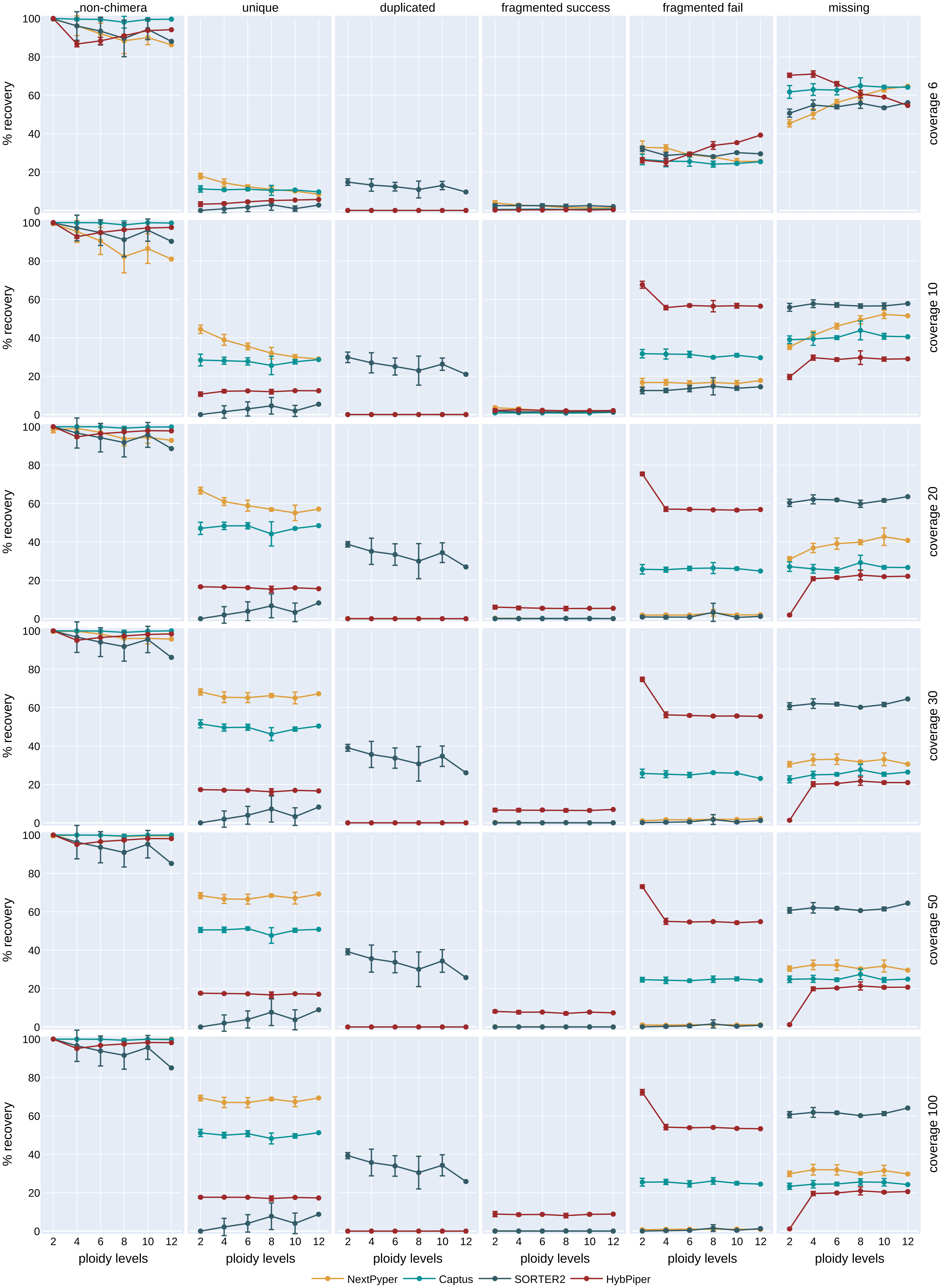

non-chimera
unique
duplicated
fragmented success
fragmented fail
missing
% recovery
100 80 60 40 20 0
coverage 6
% recovery
100 80 60 40 20 0
coverage 10
% recovery
100 80 60 40 20 0
coverage 20
% recovery
100 80 60 40 20 0
coverage 30
% recovery
100 80 60 40 20 0
coverage 50
% recovery
100 80 60 40 20 0
coverage 100
2 4 6 8 10 12
ploidy levels
2 4 6 8 10 12
ploidy levels
2 4 6 8 10 12
ploidy levels
2 4 6 8 10 12
ploidy levels
2 4 6 8 10 12
ploidy levels
2 4 6 8 10 12
ploidy levels
NextPyper
Captus
SORTER2
HybPiper


Figure S11

| | ploidy | | | | | | | | | | | | | | | | | |
|---|---|---|---|---|---|---|---|---|---|---|---|---|---|---|---|---|---|---|
| cov | 2 | 4 | 6 | 8 | 10 | 12 | 2 | 4 | 6 | 8 | 10 | 12 | 2 | 4 | 6 | 8 | 10 | 12 |
| | Myr 0.5 | | | | | | Myr 1.0 | | | | | | Myr 1.5 | | | | | |
| 6 | 3.4 | 15.7 | 19.0 | 19.6 | 18.2 | 18.4 | 3.3 | 13.3 | 13.8 | 12.7 | 10.6 | 10.9 | 4.2 | 10.9 | 11.2 | 10.3 | 8.4 | 7.7 |
| 10 | 18.3 | 21.4 | 20.6 | 20.6 | 19.4 | 20.0 | 18.9 | 18.1 | 15.0 | 14.0 | 11.3 | 11.4 | 19.1 | 16.0 | 12.8 | 11.6 | 9.3 | 7.9 |
| 20 | 36.0 | 24.0 | 21.6 | 21.0 | 19.7 | 19.9 | 35.4 | 19.4 | 15.8 | 14.3 | 11.6 | 11.5 | 35.9 | 18.3 | 13.5 | 11.8 | 9.7 | 8.2 |
| 30 | 37.9 | 24.1 | 21.9 | 20.6 | 19.1 | 20.2 | 38.3 | 21.0 | 15.4 | 13.7 | 11.8 | 12.0 | 37.9 | 18.7 | 13.9 | 11.6 | 9.1 | 8.1 |
| 50 | 40.0 | 24.0 | 21.6 | 20.8 | 19.6 | 20.1 | 38.7 | 20.8 | 15.8 | 14.2 | 11.7 | 11.7 | 39.9 | 18.8 | 13.9 | 12.2 | 9.0 | 7.9 |
| 100 | 40.5 | 23.8 | 21.6 | 20.8 | 19.1 | 19.1 | 39.9 | 20.2 | 15.2 | 14.1 | 11.4 | 10.8 | 39.2 | 18.6 | 13.8 | 11.4 | 9.2 | 8.1 |
| | Myr 3.0 | | | | | | Myr 5.0 | | | | | | Myr 7.0 | | | | | |
| 6 | 4.4 | 8.7 | 8.3 | 7.9 | 5.9 | 4.8 | 4.0 | 6.4 | 7.0 | 6.3 | 4.5 | 4.6 | 3.4 | 5.6 | 5.3 | 5.6 | 4.7 | 4.4 |
| 10 | 18.5 | 14.2 | 9.9 | 8.6 | 6.9 | 6.2 | 18.7 | 13.7 | 10.1 | 8.1 | 6.5 | 5.8 | 19.3 | 14.6 | 10.9 | 9.3 | 7.7 | 6.4 |
| 20 | 35.1 | 17.0 | 11.6 | 9.3 | 7.1 | 6.2 | 36.1 | 20.2 | 14.1 | 9.9 | 8.3 | 6.6 | 34.9 | 23.7 | 17.2 | 13.6 | 11.8 | 9.3 |
| 30 | 38.0 | 17.9 | 12.0 | 9.8 | 7.2 | 5.7 | 38.2 | 22.5 | 15.0 | 10.8 | 9.3 | 6.6 | 37.2 | 26.7 | 19.8 | 14.9 | 12.8 | 9.6 |
| 50 | 39.9 | 18.9 | 12.4 | 9.4 | 7.3 | 6.2 | 39.9 | 23.6 | 15.2 | 10.9 | 9.0 | 6.5 | 39.9 | 28.6 | 21.3 | 15.6 | 13.8 | 10.1 |
| 100 | 40.6 | 18.5 | 12.3 | 9.7 | 7.2 | 6.2 | 40.8 | 23.9 | 15.2 | 10.3 | 9.2 | 6.9 | 40.4 | 28.9 | 21.8 | 15.5 | 13.8 | 10.4 |
| | Myr 10.0 | | | | | | Myr 15.0 | | | | | | Myr 20.0 | | | | | |
| 6 | 4.7 | 5.2 | 5.3 | 5.8 | 4.9 | 4.6 | 3.5 | 4.2 | 5.1 | 6.3 | 5.3 | 5.9 | 3.9 | 4.3 | 5.4 | 6.5 | 6.3 | 6.0 |
| 10 | 19.3 | 15.4 | 13.1 | 11.4 | 10.7 | 7.9 | 17.0 | 16.9 | 15.4 | 14.9 | 15.2 | 13.7 | 17.8 | 17.4 | 17.0 | 15.8 | 16.9 | 14.9 |
| 20 | 34.5 | 27.2 | 23.2 | 18.7 | 18.8 | 14.7 | 34.4 | 30.3 | 27.9 | 24.7 | 26.8 | 23.9 | 33.2 | 30.2 | 29.5 | 27.5 | 29.2 | 27.4 |
| 30 | 37.2 | 31.4 | 26.5 | 21.1 | 21.4 | 16.5 | 36.2 | 33.8 | 31.4 | 28.0 | 30.3 | 28.0 | 36.0 | 33.7 | 33.2 | 30.0 | 32.4 | 31.2 |
| 50 | 39.3 | 33.1 | 28.1 | 22.8 | 23.1 | 17.8 | 38.2 | 35.9 | 33.6 | 30.3 | 32.3 | 29.6 | 37.8 | 35.7 | 35.0 | 31.9 | 34.7 | 33.4 |
| 100 | 40.4 | 34.4 | 28.9 | 23.2 | 23.8 | 18.6 | 39.7 | 37.2 | 34.9 | 31.4 | 33.9 | 30.3 | 38.7 | 37.2 | 36.4 | 33.2 | 35.7 | 34.5 |
| | Myr 30.0 | | | | | | Myr 40.0 | | | | | | Myr 50.0 | | | | | |
| 6 | 4.4 | 4.4 | 5.9 | 6.5 | 5.4 | 6.4 | 2.7 | 3.9 | 5.1 | 5.7 | 5.1 | 5.8 | 3.5 | 3.9 | 4.7 | 5.5 | 5.7 | 6.1 |
| 10 | 16.4 | 17.1 | 17.1 | 16.2 | 17.2 | 16.8 | 10.7 | 13.9 | 14.4 | 13.7 | 14.2 | 14.5 | 12.8 | 14.7 | 14.5 | 13.9 | 14.5 | 14.5 |
| 20 | 28.7 | 28.1 | 27.6 | 25.4 | 27.4 | 27.1 | 20.8 | 21.2 | 21.0 | 19.5 | 21.1 | 20.6 | 22.7 | 22.1 | 21.6 | 20.6 | 21.5 | 21.0 |
| 30 | 31.4 | 30.6 | 29.6 | 28.4 | 30.5 | 29.2 | 22.1 | 22.7 | 22.6 | 21.1 | 22.7 | 22.6 | 23.9 | 23.6 | 23.6 | 22.6 | 23.4 | 23.6 |
| 50 | 32.8 | 32.7 | 32.0 | 30.3 | 32.4 | 31.3 | 23.8 | 24.1 | 24.1 | 22.9 | 24.0 | 24.6 | 25.7 | 25.1 | 25.0 | 23.7 | 25.0 | 24.4 |
| 100 | 34.4 | 33.9 | 33.4 | 31.4 | 33.8 | 33.2 | 24.5 | 25.5 | 25.2 | 23.8 | 25.3 | 25.4 | 26.5 | 26.3 | 26.3 | 25.1 | 26.3 | 26.1 |

Figure S12

| | ploidy | | | | | | | | | | | | | | | | | |
|---|---|---|---|---|---|---|---|---|---|---|---|---|---|---|---|---|---|---|
| cov | 2 | 4 | 6 | 8 | 10 | 12 | 2 | 4 | 6 | 8 | 10 | 12 | 2 | 4 | 6 | 8 | 10 | 12 |
| | Myr 0.5 | | | | | | Myr 1.0 | | | | | | Myr 1.5 | | | | | |
| 6 | 41.9 | 44.0 | 37.0 | 30.7 | 25.1 | 22.6 | 40.5 | 35.3 | 26.7 | 21.4 | 15.5 | 14.3 | 39.1 | 29.3 | 21.0 | 17.1 | 10.9 | 9.8 |
| 10 | 79.8 | 51.7 | 37.2 | 30.7 | 25.1 | 21.4 | 83.6 | 42.6 | 27.6 | 22.1 | 14.9 | 13.5 | 85.2 | 37.2 | 22.4 | 16.6 | 10.8 | 9.1 |
| 20 | 98.9 | 52.2 | 36.6 | 30.5 | 23.5 | 21.5 | 98.9 | 44.2 | 27.6 | 20.0 | 13.9 | 11.6 | 99.1 | 40.2 | 23.1 | 15.9 | 11.0 | 8.6 |
| 30 | 99.4 | 53.1 | 37.1 | 28.5 | 22.0 | 20.1 | 99.4 | 44.3 | 26.8 | 19.3 | 12.9 | 11.9 | 99.4 | 41.4 | 22.8 | 16.2 | 10.4 | 9.1 |
| 50 | 99.7 | 52.7 | 36.2 | 28.0 | 21.1 | 19.8 | 99.7 | 44.9 | 26.8 | 19.8 | 13.2 | 11.1 | 99.7 | 41.7 | 22.3 | 16.4 | 10.6 | 7.5 |
| 100 | 99.7 | 53.1 | 34.8 | 27.3 | 20.5 | 19.3 | 99.7 | 44.6 | 26.3 | 19.7 | 12.7 | 11.2 | 99.7 | 42.8 | 23.3 | 15.6 | 10.1 | 8.4 |
| | Myr 3.0 | | | | | | Myr 5.0 | | | | | | Myr 7.0 | | | | | |
| 6 | 41.7 | 23.4 | 15.5 | 13.3 | 8.6 | 7.0 | 40.9 | 23.1 | 15.7 | 12.6 | 8.1 | 6.0 | 42.3 | 23.4 | 17.0 | 14.4 | 8.7 | 7.9 |
| 10 | 83.2 | 36.4 | 21.8 | 15.5 | 10.4 | 7.9 | 83.5 | 43.1 | 28.3 | 18.8 | 11.7 | 8.8 | 82.8 | 52.2 | 34.8 | 23.3 | 16.2 | 12.1 |
| 20 | 99.0 | 48.2 | 24.7 | 16.2 | 10.3 | 7.1 | 99.1 | 63.6 | 34.9 | 21.4 | 13.4 | 11.5 | 99.4 | 75.0 | 46.4 | 28.0 | 19.8 | 13.6 |
| 30 | 99.4 | 52.5 | 26.2 | 16.2 | 11.1 | 7.9 | 99.4 | 67.6 | 36.6 | 23.6 | 14.4 | 11.3 | 99.5 | 77.7 | 49.4 | 30.8 | 20.0 | 15.4 |
| 50 | 99.7 | 54.0 | 27.7 | 17.6 | 12.0 | 8.8 | 99.7 | 70.3 | 40.1 | 23.3 | 15.9 | 12.2 | 99.6 | 79.9 | 52.9 | 32.7 | 22.6 | 16.5 |
| 100 | 99.7 | 56.3 | 28.9 | 18.8 | 12.8 | 9.7 | 99.7 | 72.1 | 40.8 | 24.5 | 17.4 | 11.8 | 99.7 | 81.9 | 54.9 | 34.8 | 24.3 | 18.3 |
| | Myr 10.0 | | | | | | Myr 15.0 | | | | | | Myr 20.0 | | | | | |
| 6 | 40.4 | 26.5 | 19.9 | 15.3 | 11.9 | 8.9 | 39.7 | 30.0 | 25.6 | 20.7 | 18.4 | 15.2 | 36.4 | 30.8 | 28.2 | 24.0 | 25.1 | 20.3 |
| 10 | 82.7 | 61.7 | 44.9 | 29.8 | 24.0 | 18.0 | 81.0 | 69.5 | 60.1 | 47.4 | 44.8 | 34.1 | 81.0 | 73.0 | 68.2 | 58.5 | 57.8 | 51.8 |
| 20 | 98.5 | 84.6 | 63.6 | 40.7 | 31.4 | 21.6 | 98.9 | 90.5 | 81.4 | 64.0 | 58.8 | 47.1 | 98.8 | 92.3 | 88.8 | 75.9 | 76.3 | 67.5 |
| 30 | 99.7 | 86.6 | 66.3 | 43.0 | 33.9 | 23.8 | 99.2 | 92.7 | 83.4 | 65.9 | 62.0 | 48.4 | 99.2 | 93.8 | 90.3 | 78.5 | 78.4 | 71.3 |
| 50 | 99.7 | 88.0 | 68.7 | 45.0 | 36.2 | 25.9 | 99.6 | 93.0 | 85.2 | 66.7 | 63.9 | 53.0 | 99.3 | 94.5 | 91.4 | 80.1 | 80.4 | 74.7 |
| 100 | 99.7 | 88.9 | 70.2 | 47.3 | 38.0 | 27.5 | 99.6 | 93.4 | 86.3 | 69.3 | 65.8 | 55.7 | 99.0 | 94.6 | 91.6 | 81.3 | 80.9 | 76.3 |
| | Myr 30.0 | | | | | | Myr 40.0 | | | | | | Myr 50.0 | | | | | |
| 6 | 31.5 | 29.0 | 27.0 | 25.5 | 25.7 | 27.4 | 13.2 | 11.9 | 11.1 | 10.0 | 11.0 | 9.8 | 11.7 | 11.4 | 11.8 | 10.9 | 11.3 | 10.5 |
| 10 | 70.6 | 67.9 | 64.9 | 60.0 | 65.2 | 62.6 | 28.6 | 31.0 | 29.3 | 25.1 | 28.0 | 29.9 | 29.3 | 29.1 | 28.6 | 26.4 | 28.3 | 29.8 |
| 20 | 92.6 | 90.3 | 88.1 | 80.5 | 85.5 | 86.4 | 50.4 | 50.2 | 49.6 | 44.4 | 49.7 | 48.5 | 47.1 | 48.5 | 48.5 | 44.4 | 47.2 | 48.5 |
| 30 | 92.5 | 90.9 | 89.4 | 82.5 | 87.8 | 88.3 | 51.5 | 51.6 | 50.6 | 47.9 | 50.6 | 49.5 | 51.6 | 49.7 | 49.8 | 46.2 | 48.8 | 50.5 |
| 50 | 93.7 | 92.1 | 90.4 | 82.6 | 88.2 | 88.3 | 51.6 | 52.6 | 52.2 | 47.3 | 50.8 | 50.4 | 50.5 | 50.7 | 51.3 | 47.7 | 50.5 | 50.9 |
| 100 | 93.1 | 91.7 | 90.3 | 84.4 | 88.3 | 88.1 | 54.3 | 53.1 | 52.2 | 49.0 | 50.6 | 49.8 | 51.2 | 50.0 | 50.8 | 48.3 | 49.6 | 51.3 |

Figure S13

| | ploidy | | | | | | | | | | | | | | | | | |
|---|---|---|---|---|---|---|---|---|---|---|---|---|---|---|---|---|---|---|
| cov | 2 | 4 | 6 | 8 | 10 | 12 | 2 | 4 | 6 | 8 | 10 | 12 | 2 | 4 | 6 | 8 | 10 | 12 |
| | Myr 0.5 | | | | | | Myr 1.0 | | | | | | Myr 1.5 | | | | | |
| 6 | 60.3 | 67.1 | 57.1 | 47.4 | 39.5 | 38.0 | 59.6 | 62.4 | 47.6 | 40.5 | 30.4 | 27.6 | 58.6 | 55.7 | 41.9 | 36.1 | 29.3 | 27.6 |
| 10 | 70.7 | 72.5 | 56.1 | 48.3 | 39.7 | 37.1 | 72.2 | 63.5 | 45.8 | 36.1 | 27.8 | 24.7 | 72.7 | 55.2 | 36.6 | 29.1 | 22.3 | 19.3 |
| 20 | 77.7 | 70.6 | 54.3 | 49.6 | 40.1 | 36.9 | 79.9 | 59.2 | 43.2 | 34.7 | 27.1 | 24.1 | 78.4 | 56.9 | 44.6 | 35.6 | 28.0 | 23.2 |
| 30 | 79.8 | 69.9 | 53.8 | 45.7 | 37.6 | 36.7 | 81.1 | 60.0 | 43.7 | 35.4 | 27.3 | 22.2 | 79.8 | 58.9 | 44.7 | 38.4 | 30.0 | 24.5 |
| 50 | 78.5 | 71.0 | 53.3 | 45.9 | 35.6 | 28.8 | 81.3 | 60.0 | 43.0 | 34.2 | 26.3 | 19.7 | 79.2 | 59.9 | 45.8 | 39.2 | 30.1 | 26.7 |
| 100 | 80.4 | 68.7 | 40.4 | 32.4 | 27.1 | 25.6 | 80.7 | 58.3 | 35.3 | 26.7 | 20.6 | 16.5 | 81.2 | 59.3 | 40.2 | 33.3 | 25.5 | 19.6 |
| | Myr 3.0 | | | | | | Myr 5.0 | | | | | | Myr 7.0 | | | | | |
| 6 | 63.3 | 43.2 | 31.0 | 27.9 | 20.3 | 18.6 | 64.0 | 34.8 | 23.2 | 20.4 | 15.6 | 13.5 | 64.5 | 35.2 | 23.7 | 20.7 | 15.2 | 13.0 |
| 10 | 73.4 | 47.6 | 34.2 | 29.0 | 23.7 | 23.5 | 71.4 | 48.5 | 38.0 | 34.1 | 29.6 | 27.1 | 73.0 | 52.9 | 45.0 | 39.5 | 36.2 | 30.8 |
| 20 | 79.3 | 57.2 | 44.7 | 38.9 | 29.1 | 30.5 | 80.4 | 62.2 | 48.9 | 43.4 | 34.3 | 32.6 | 79.9 | 67.9 | 55.7 | 50.1 | 43.4 | 41.1 |
| 30 | 80.2 | 60.6 | 45.7 | 40.3 | 29.8 | 21.3 | 79.6 | 65.0 | 51.4 | 43.3 | 39.3 | 36.1 | 79.5 | 71.0 | 61.9 | 53.4 | 49.0 | 44.5 |
| 50 | 81.2 | 62.3 | 47.8 | 38.5 | 31.2 | 32.5 | 79.8 | 67.4 | 53.9 | 45.3 | 40.0 | 36.7 | 80.3 | 74.3 | 64.8 | 56.8 | 53.2 | 48.1 |
| 100 | 81.4 | 63.1 | 45.7 | 35.8 | 28.9 | 26.9 | 80.1 | 67.6 | 54.5 | 46.3 | 41.0 | 36.7 | 80.5 | 73.7 | 65.0 | 56.9 | 53.9 | 49.0 |
| | Myr 10.0 | | | | | | Myr 15.0 | | | | | | Myr 20.0 | | | | | |
| 6 | 63.3 | 40.3 | 28.6 | 26.1 | 21.9 | 14.7 | 60.1 | 43.2 | 38.3 | 37.4 | 33.5 | 28.4 | 61.8 | 48.1 | 42.5 | 41.8 | 41.6 | 40.0 |
| 10 | 71.3 | 58.1 | 51.7 | 45.9 | 45.3 | 40.1 | 71.5 | 64.3 | 60.1 | 57.5 | 57.4 | 54.2 | 73.2 | 67.6 | 64.7 | 60.3 | 63.8 | 62.4 |
| 20 | 79.6 | 73.2 | 66.4 | 59.1 | 58.7 | 53.1 | 77.8 | 77.6 | 74.3 | 69.0 | 71.9 | 69.8 | 78.0 | 78.1 | 77.6 | 72.9 | 75.8 | 74.9 |
| 30 | 79.8 | 75.7 | 70.5 | 63.3 | 63.5 | 58.5 | 78.9 | 78.3 | 76.3 | 70.6 | 74.3 | 74.4 | 80.7 | 78.8 | 79.2 | 75.1 | 78.9 | 77.7 |
| 50 | 80.9 | 77.0 | 72.9 | 66.6 | 66.8 | 63.0 | 77.9 | 79.0 | 77.8 | 73.1 | 74.5 | 76.0 | 79.5 | 79.9 | 79.2 | 76.3 | 78.2 | 78.3 |
| 100 | 81.0 | 77.4 | 72.5 | 65.8 | 67.4 | 63.3 | 79.9 | 79.3 | 77.2 | 72.1 | 75.9 | 75.8 | 80.2 | 79.6 | 79.3 | 74.8 | 78.0 | 77.7 |
| | Myr 30.0 | | | | | | Myr 40.0 | | | | | | Myr 50.0 | | | | | |
| 6 | 59.8 | 51.4 | 48.6 | 48.2 | 48.1 | 47.5 | 17.5 | 16.8 | 16.2 | 14.8 | 15.9 | 14.1 | 17.2 | 16.5 | 16.6 | 16.1 | 16.4 | 14.4 |
| 10 | 74.2 | 72.2 | 69.8 | 65.2 | 70.5 | 68.4 | 29.3 | 31.0 | 30.1 | 28.6 | 31.0 | 28.6 | 31.6 | 29.7 | 29.4 | 28.7 | 29.7 | 27.7 |
| 20 | 81.5 | 82.2 | 80.6 | 78.2 | 80.5 | 80.5 | 36.9 | 38.8 | 37.9 | 37.0 | 37.9 | 36.6 | 38.7 | 37.1 | 37.3 | 36.8 | 37.7 | 35.2 |
| 30 | 81.9 | 81.9 | 81.6 | 79.6 | 82.0 | 82.7 | 37.3 | 39.1 | 38.0 | 38.0 | 38.0 | 36.8 | 39.1 | 37.6 | 37.7 | 38.1 | 38.0 | 34.3 |
| 50 | 81.9 | 82.4 | 82.5 | 79.7 | 82.8 | 82.0 | 37.2 | 39.4 | 38.1 | 38.0 | 38.5 | 36.7 | 39.2 | 37.7 | 37.6 | 37.8 | 38.1 | 34.7 |
| 100 | 82.4 | 82.6 | 81.9 | 80.1 | 82.4 | 83.6 | 37.3 | 39.4 | 38.2 | 38.1 | 38.6 | 37.1 | 39.3 | 37.9 | 38.0 | 38.3 | 38.3 | 34.6 |

Figure S14

| | ploidy | | | | | | | | | | | | | | | | | |
|---|---|---|---|---|---|---|---|---|---|---|---|---|---|---|---|---|---|---|
| cov | 2 | 4 | 6 | 8 | 10 | 12 | 2 | 4 | 6 | 8 | 10 | 12 | 2 | 4 | 6 | 8 | 10 | 12 |
| | Myr 0.5 | | | | | | Myr 1.0 | | | | | | Myr 1.5 | | | | | |
| 6 | 43.3 | 37.7 | 32.3 | 29.7 | 26.2 | 23.3 | 48.5 | 35.6 | 31.1 | 31.2 | 27.3 | 28.1 | 48.6 | 30.5 | 27.1 | 27.5 | 22.6 | 25.4 |
| 10 | 72.8 | 50.2 | 40.5 | 31.2 | 27.5 | 25.8 | 79.1 | 54.1 | 46.9 | 43.2 | 40.2 | 43.4 | 78.9 | 52.3 | 45.3 | 42.6 | 39.3 | 39.4 |
| 20 | 89.9 | 54.7 | 42.8 | 35.3 | 31.0 | 26.4 | 94.6 | 71.5 | 59.0 | 53.5 | 51.7 | 47.7 | 95.0 | 73.4 | 60.7 | 57.3 | 58.2 | 52.3 |
| 30 | 90.0 | 56.3 | 42.3 | 34.4 | 31.2 | 25.6 | 95.5 | 72.4 | 59.9 | 53.2 | 50.4 | 48.5 | 95.1 | 74.8 | 63.2 | 57.4 | 54.0 | 53.2 |
| 50 | 89.0 | 57.8 | 42.2 | 33.9 | 30.4 | 25.7 | 93.1 | 73.6 | 60.6 | 53.1 | 50.1 | 46.0 | 93.9 | 75.5 | 63.9 | 56.0 | 54.8 | 49.9 |
| 100 | 89.1 | 57.9 | 42.8 | 34.7 | 30.4 | 26.2 | 94.0 | 73.8 | 61.2 | 54.0 | 50.4 | 47.0 | 94.0 | 76.1 | 63.5 | 56.1 | 54.6 | 51.8 |
| | Myr 3.0 | | | | | | Myr 5.0 | | | | | | Myr 7.0 | | | | | |
| 6 | 51.8 | 24.7 | 18.0 | 17.1 | 12.8 | 11.3 | 53.8 | 22.0 | 15.5 | 14.7 | 9.9 | 8.6 | 54.9 | 22.6 | 15.6 | 12.5 | 9.5 | 8.4 |
| 10 | 82.1 | 44.6 | 34.7 | 32.1 | 25.1 | 27.0 | 81.3 | 43.7 | 32.6 | 27.9 | 22.1 | 17.8 | 82.1 | 43.7 | 34.9 | 30.4 | 24.2 | 20.3 |
| 20 | 96.3 | 73.7 | 59.3 | 49.7 | 46.0 | 41.9 | 97.9 | 78.2 | 66.1 | 56.0 | 49.0 | 41.3 | 96.6 | 81.4 | 75.3 | 67.3 | 62.0 | 52.1 |
| 30 | 95.7 | 78.5 | 64.0 | 55.1 | 55.2 | 46.1 | 97.0 | 85.9 | 76.4 | 65.9 | 63.8 | 54.5 | 96.4 | 89.7 | 86.3 | 79.6 | 76.0 | 66.9 |
| 50 | 94.8 | 79.9 | 68.6 | 57.2 | 56.9 | 51.1 | 95.6 | 86.8 | 80.4 | 69.7 | 69.6 | 60.9 | 95.5 | 91.2 | 88.6 | 84.1 | 83.4 | 76.8 |
| 100 | 95.3 | 81.2 | 69.2 | 58.6 | 58.3 | 50.7 | 95.9 | 88.3 | 81.9 | 72.2 | 72.5 | 64.6 | 95.5 | 92.2 | 89.6 | 84.8 | 84.9 | 79.2 |
| | Myr 10.0 | | | | | | Myr 15.0 | | | | | | Myr 20.0 | | | | | |
| 6 | 53.4 | 21.8 | 15.2 | 13.8 | 9.4 | 7.6 | 50.9 | 25.9 | 18.3 | 14.9 | 10.7 | 9.9 | 52.8 | 29.7 | 21.4 | 17.6 | 14.2 | 11.5 |
| 10 | 80.2 | 47.7 | 36.6 | 32.7 | 27.0 | 22.2 | 80.5 | 53.1 | 42.3 | 35.7 | 32.3 | 26.6 | 80.7 | 59.2 | 47.5 | 39.5 | 35.8 | 32.2 |
| 20 | 96.3 | 85.6 | 81.4 | 77.0 | 74.7 | 68.5 | 95.3 | 88.4 | 86.4 | 82.4 | 81.7 | 78.6 | 94.9 | 89.6 | 88.1 | 84.7 | 85.2 | 81.1 |
| 30 | 96.5 | 92.4 | 89.6 | 85.9 | 85.4 | 79.1 | 95.6 | 93.2 | 91.7 | 89.2 | 89.2 | 85.9 | 95.7 | 93.1 | 92.6 | 89.8 | 92.2 | 88.6 |
| 50 | 95.2 | 93.4 | 92.2 | 89.1 | 91.3 | 88.2 | 94.5 | 93.5 | 93.1 | 90.8 | 92.6 | 92.2 | 94.4 | 93.4 | 93.2 | 90.7 | 93.8 | 93.3 |
| 100 | 95.8 | 94.0 | 93.0 | 89.4 | 92.4 | 90.3 | 94.7 | 94.0 | 93.6 | 90.9 | 93.1 | 93.2 | 94.6 | 93.8 | 93.7 | 91.1 | 94.0 | 93.8 |
| | Myr 30.0 | | | | | | Myr 40.0 | | | | | | Myr 50.0 | | | | | |
| 6 | 46.6 | 32.4 | 25.4 | 21.2 | 18.0 | 16.8 | 22.8 | 18.1 | 14.4 | 11.4 | 11.1 | 10.1 | 21.8 | 17.1 | 14.7 | 12.4 | 11.4 | 9.7 |
| 10 | 75.9 | 62.5 | 54.2 | 47.1 | 44.8 | 40.1 | 49.1 | 42.7 | 38.4 | 31.1 | 31.9 | 30.4 | 48.0 | 42.0 | 37.7 | 33.9 | 31.7 | 30.8 |
| 20 | 91.4 | 87.4 | 86.8 | 84.3 | 85.1 | 85.2 | 67.0 | 61.9 | 58.2 | 55.7 | 54.2 | 56.8 | 67.1 | 61.2 | 59.0 | 57.1 | 55.3 | 57.2 |
| 30 | 92.6 | 91.5 | 91.1 | 88.3 | 90.1 | 90.3 | 68.2 | 66.1 | 65.0 | 64.9 | 64.7 | 67.5 | 68.4 | 65.5 | 65.3 | 66.4 | 65.1 | 67.3 |
| 50 | 91.8 | 91.4 | 91.1 | 88.7 | 90.7 | 90.6 | 68.3 | 66.7 | 66.1 | 66.5 | 66.7 | 68.4 | 68.5 | 66.7 | 66.7 | 68.5 | 67.2 | 69.3 |
| 100 | 91.5 | 91.7 | 91.5 | 88.9 | 91.2 | 91.0 | 68.6 | 67.3 | 66.5 | 67.0 | 67.1 | 68.5 | 69.4 | 67.1 | 67.1 | 68.9 | 67.4 | 69.4 |

Figure S15

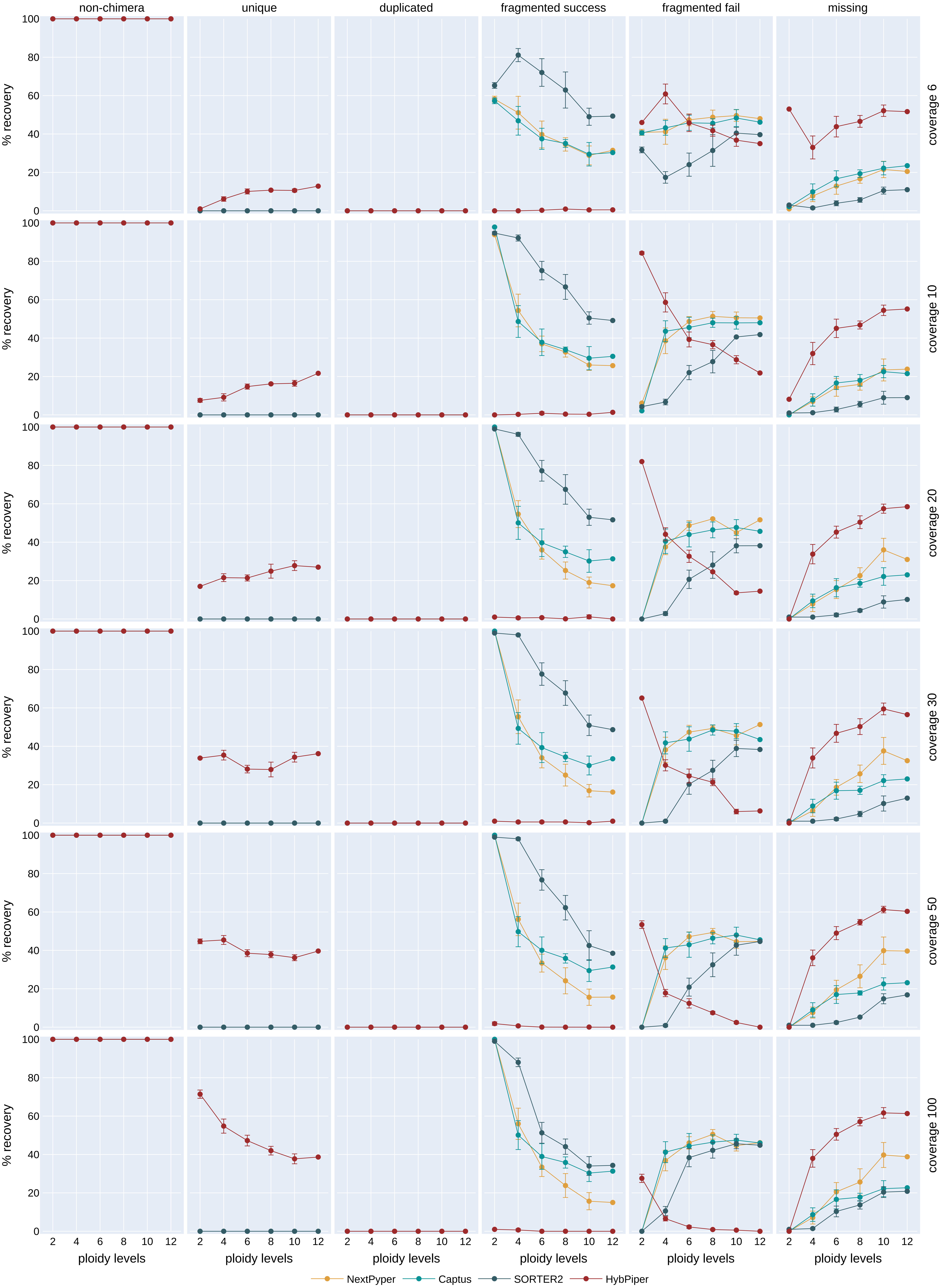

non-chimera
unique
duplicated
fragmented success
fragmented fail
missing
% recovery
0 20 40 60 80 100
coverage 6
% recovery
0 20 40 60 80 100
coverage 10
% recovery
0 20 40 60 80 100
coverage 20
% recovery
0 20 40 60 80 100
coverage 30
% recovery
0 20 40 60 80 100
coverage 50
% recovery
0 20 40 60 80 100
coverage 100
2 4 6 8 10 12
ploidy levels
2 4 6 8 10 12
ploidy levels
2 4 6 8 10 12
ploidy levels
2 4 6 8 10 12
ploidy levels
2 4 6 8 10 12
ploidy levels
2 4 6 8 10 12
ploidy levels
NextPyper
Captus
SORTER2
HybPiper


Figure S16

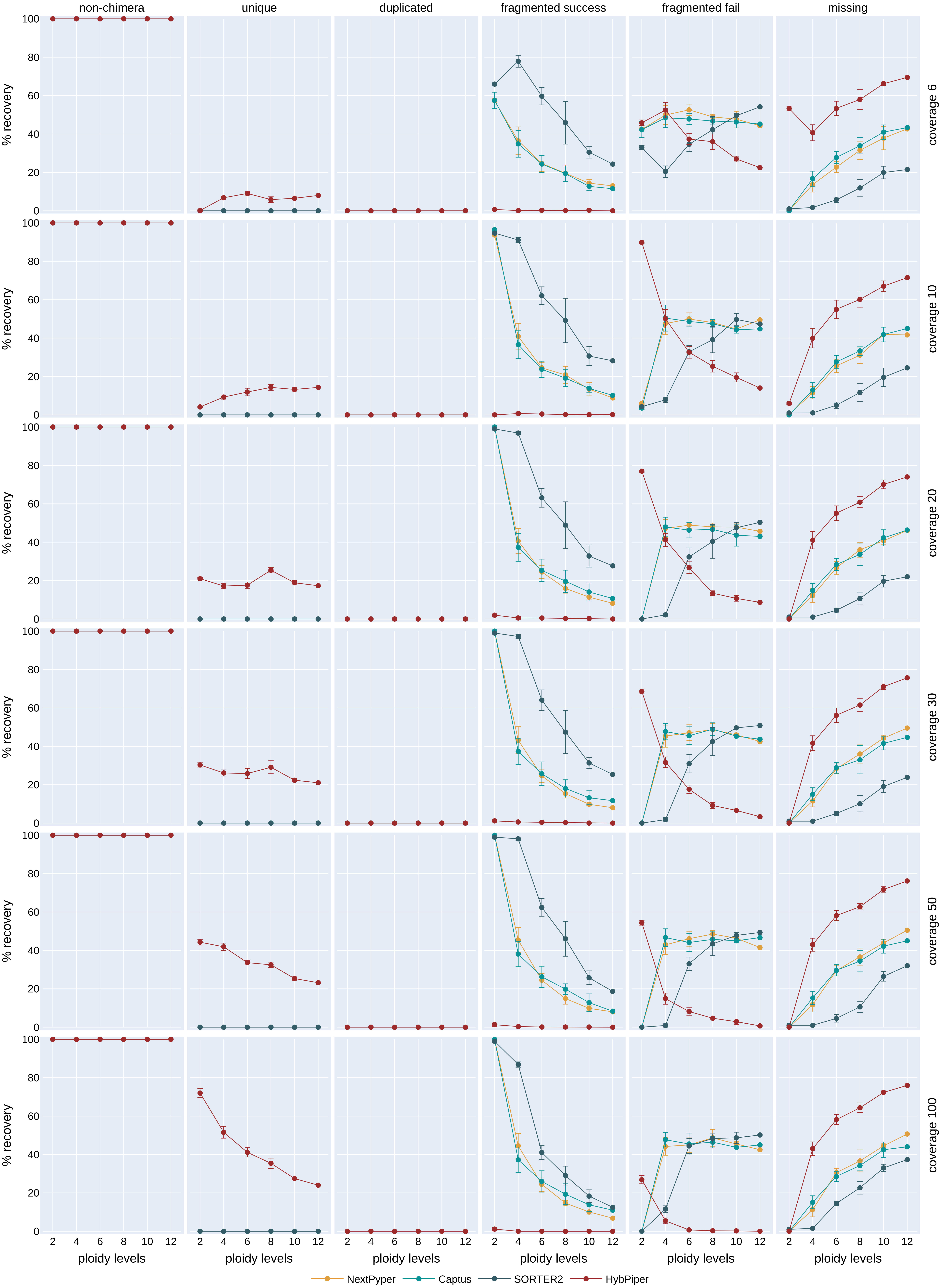

non-chimera
unique
duplicated
fragmented success
fragmented fail
missing
% recovery
0 20 40 60 80 100
coverage 6
% recovery
0 20 40 60 80 100
coverage 10
% recovery
0 20 40 60 80 100
coverage 20
% recovery
0 20 40 60 80 100
coverage 30
% recovery
0 20 40 60 80 100
coverage 50
% recovery
0 20 40 60 80 100
coverage 100
2 4 6 8 10 12
ploidy levels
2 4 6 8 10 12
ploidy levels
2 4 6 8 10 12
ploidy levels
2 4 6 8 10 12
ploidy levels
2 4 6 8 10 12
ploidy levels
2 4 6 8 10 12
ploidy levels
NextPyper
Captus
SORTER2
HybPiper


Figure S17

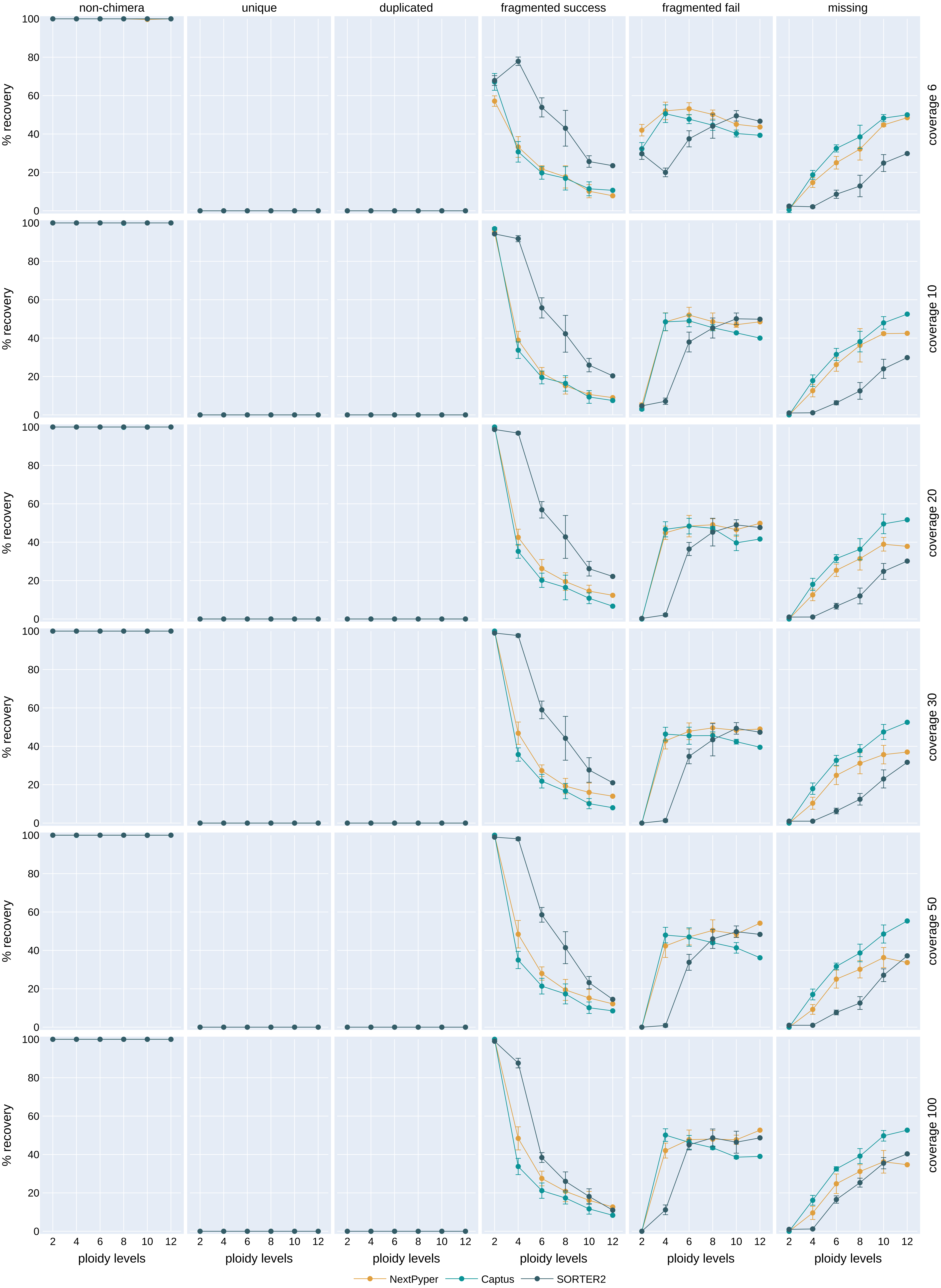

non-chimera
unique
duplicated
fragmented success
fragmented fail
missing
% recovery
100
80
60
40
20
0
coverage 6
% recovery
100
80
60
40
20
0
coverage 10
% recovery
100
80
60
40
20
0
coverage 20
% recovery
100
80
60
40
20
0
coverage 30
% recovery
100
80
60
40
20
0
coverage 50
% recovery
100
80
60
40
20
0
coverage 100
2 4 6 8 10 12
ploidy levels
2 4 6 8 10 12
ploidy levels
2 4 6 8 10 12
ploidy levels
2 4 6 8 10 12
ploidy levels
2 4 6 8 10 12
ploidy levels
2 4 6 8 10 12
ploidy levels
NextPyper
Captus
SORTER2


Figure S18

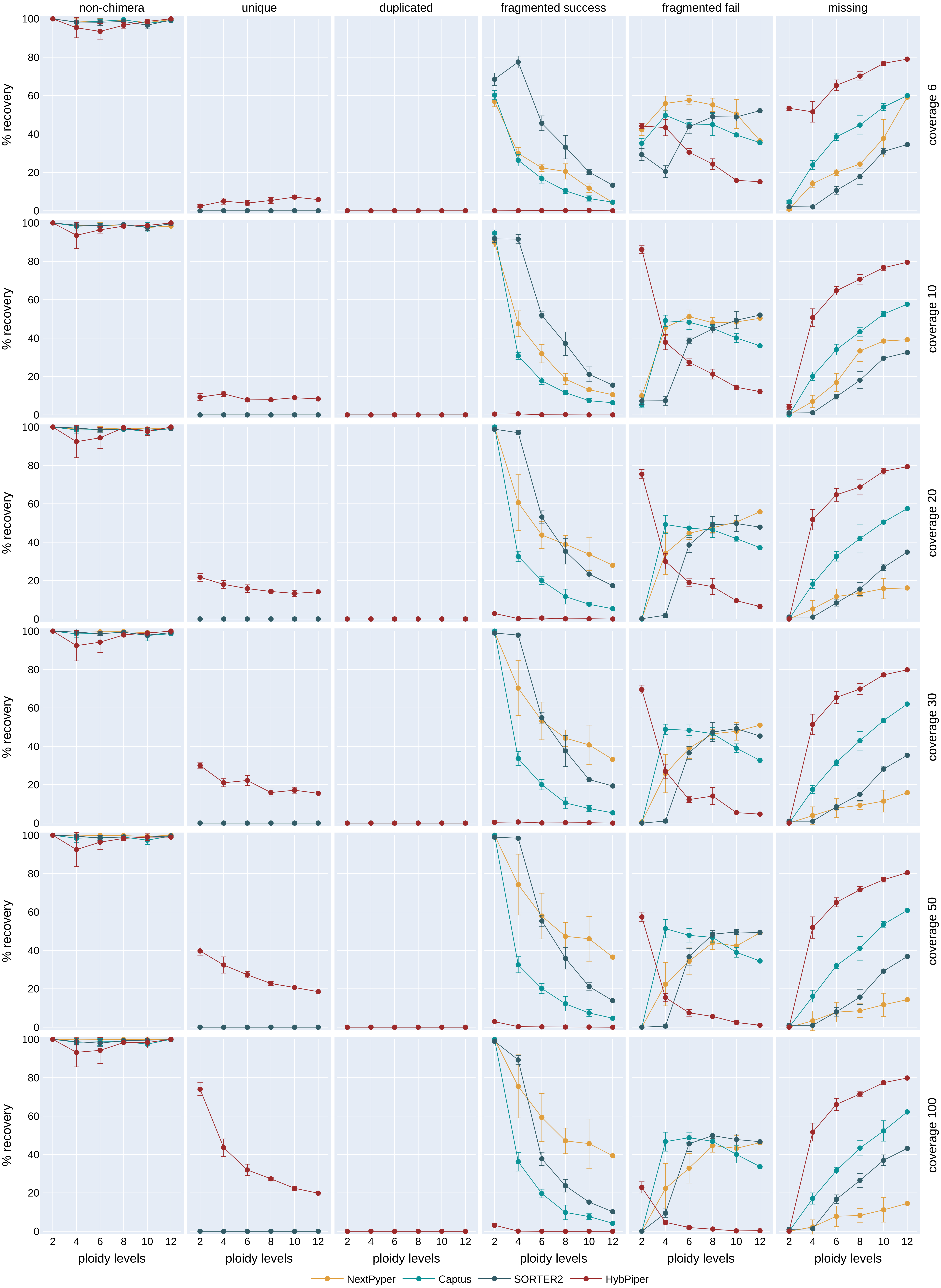

non-chimera
unique
duplicated
fragmented success
fragmented fail
missing
% recovery
100
80
60
40
20
0
coverage 6
% recovery
100
80
60
40
20
0
coverage 10
% recovery
100
80
60
40
20
0
coverage 20
% recovery
100
80
60
40
20
0
coverage 30
% recovery
100
80
60
40
20
0
coverage 50
% recovery
100
80
60
40
20
0
coverage 100
2 4 6 8 10 12
ploidy levels
2 4 6 8 10 12
ploidy levels
2 4 6 8 10 12
ploidy levels
2 4 6 8 10 12
ploidy levels
2 4 6 8 10 12
ploidy levels
2 4 6 8 10 12
ploidy levels
NextPyper
Captus
SORTER2
HybPiper


Figure S19

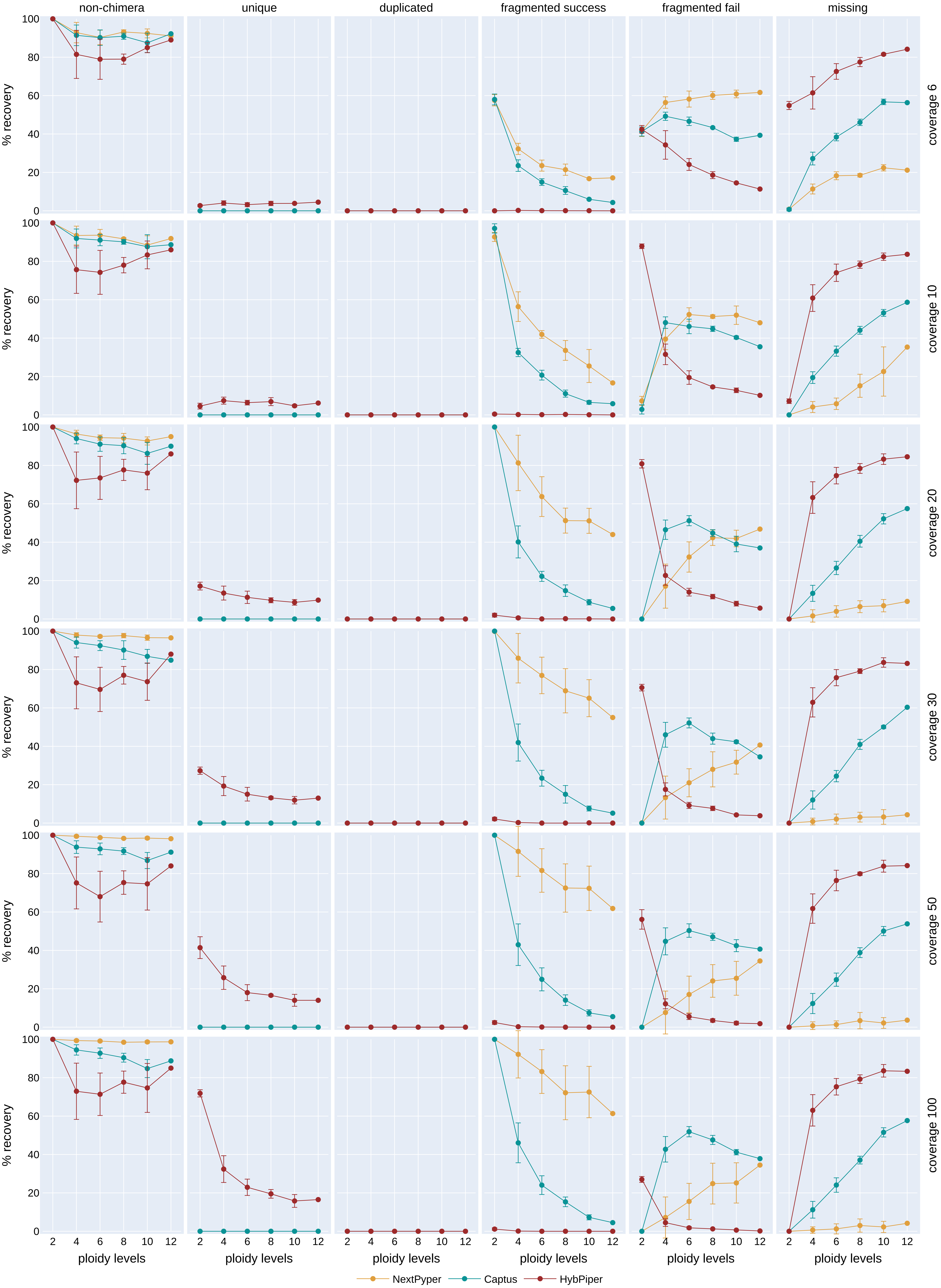

non-chimera
unique
duplicated
fragmented success
fragmented fail
missing
% recovery
100
80
60
40
20
0
coverage 6
% recovery
100
80
60
40
20
0
coverage 10
% recovery
100
80
60
40
20
0
coverage 20
% recovery
100
80
60
40
20
0
coverage 30
% recovery
100
80
60
40
20
0
coverage 50
% recovery
100
80
60
40
20
0
coverage 100
2 4 6 8 10 12
2 4 6 8 10 12
2 4 6 8 10 12
2 4 6 8 10 12
2 4 6 8 10 12
2 4 6 8 10 12
ploidy levels
ploidy levels
ploidy levels
ploidy levels
ploidy levels
ploidy levels
NextPyper
Captus
HybPiper


Figure S20

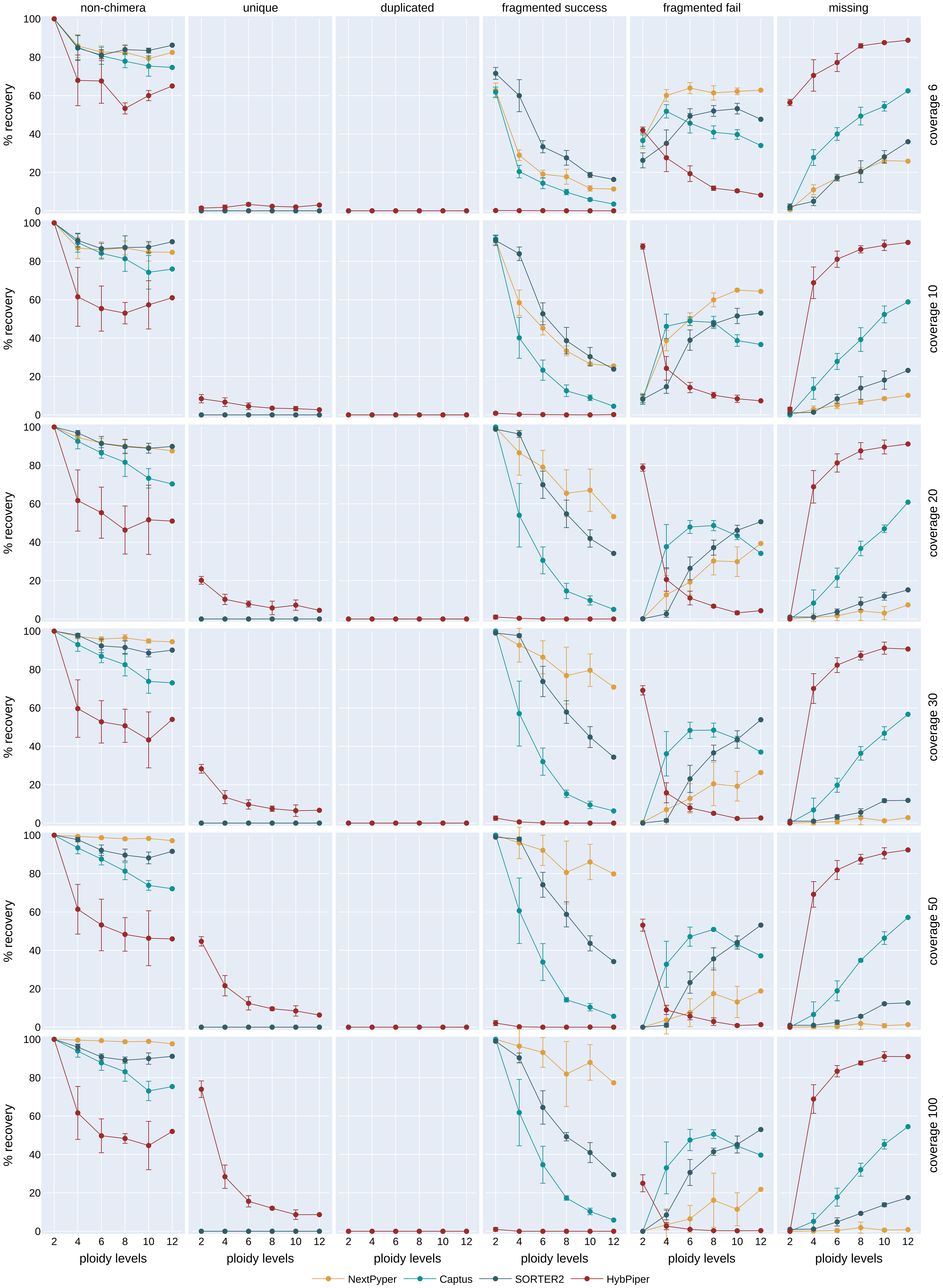

non-chimera
unique
duplicated
fragmented success
fragmented fail
missing
% recovery
100
80
60
40
20
0
coverage 6
% recovery
100
80
60
40
20
0
coverage 10
% recovery
100
80
60
40
20
0
coverage 20
% recovery
100
80
60
40
20
0
coverage 30
% recovery
100
80
60
40
20
0
coverage 50
% recovery
100
80
60
40
20
0
coverage 100
2 4 6 8 10 12
ploidy levels
2 4 6 8 10 12
ploidy levels
2 4 6 8 10 12
ploidy levels
2 4 6 8 10 12
ploidy levels
2 4 6 8 10 12
ploidy levels
2 4 6 8 10 12
ploidy levels
NextPyper
Captus
SORTER2
HybPiper


Figure S21

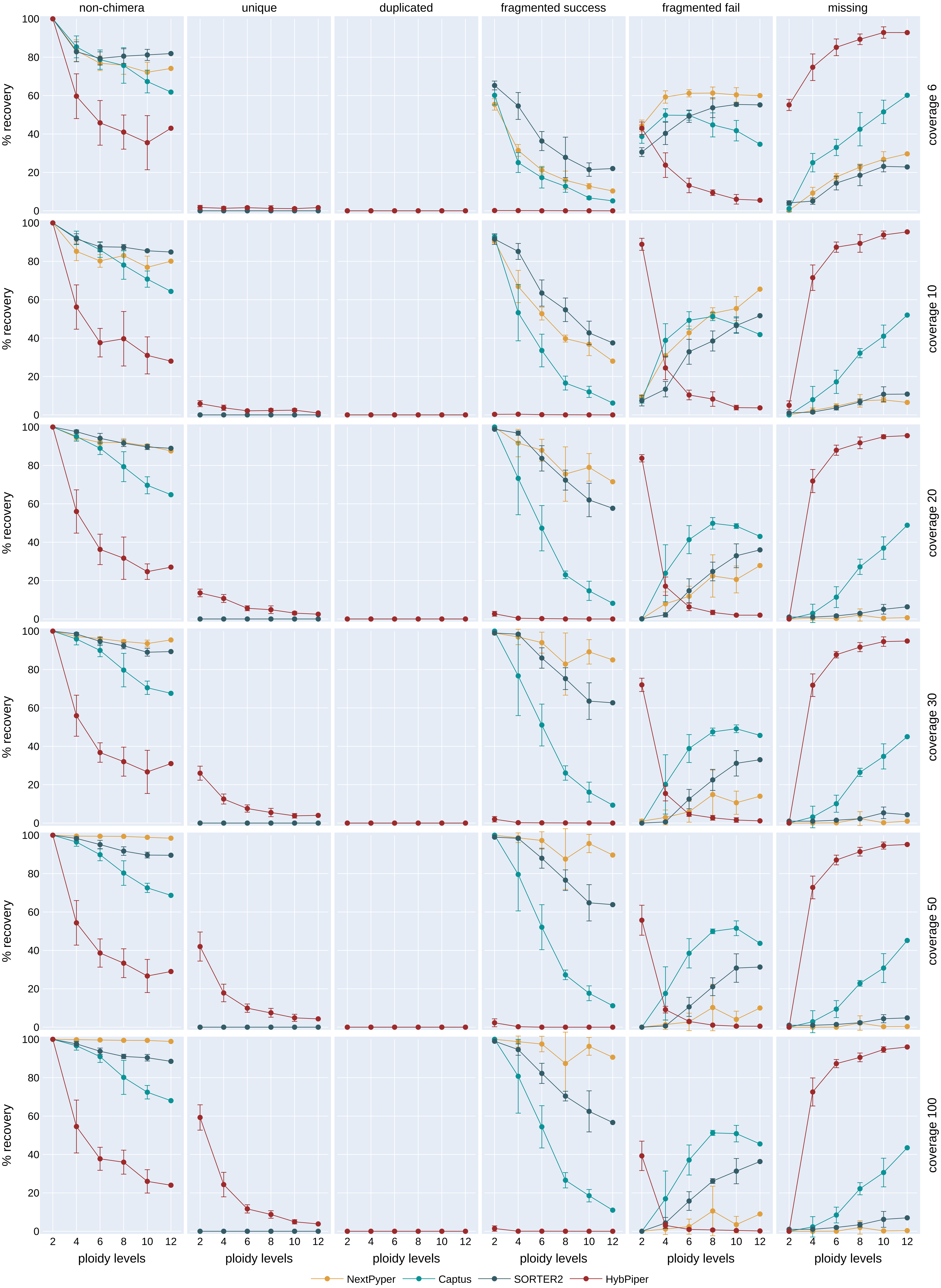

non-chimera
unique
duplicated
fragmented success
fragmented fail
missing
% recovery
100
80
60
40
20
0
coverage 6
% recovery
100
80
60
40
20
0
coverage 10
% recovery
100
80
60
40
20
0
coverage 20
% recovery
100
80
60
40
20
0
coverage 30
% recovery
100
80
60
40
20
0
coverage 50
% recovery
100
80
60
40
20
0
coverage 100
2 4 6 8 10 12
ploidy levels
2 4 6 8 10 12
ploidy levels
2 4 6 8 10 12
ploidy levels
2 4 6 8 10 12
ploidy levels
2 4 6 8 10 12
ploidy levels
2 4 6 8 10 12
ploidy levels
NextPyper
Captus
SORTER2
HybPiper


Figure S22

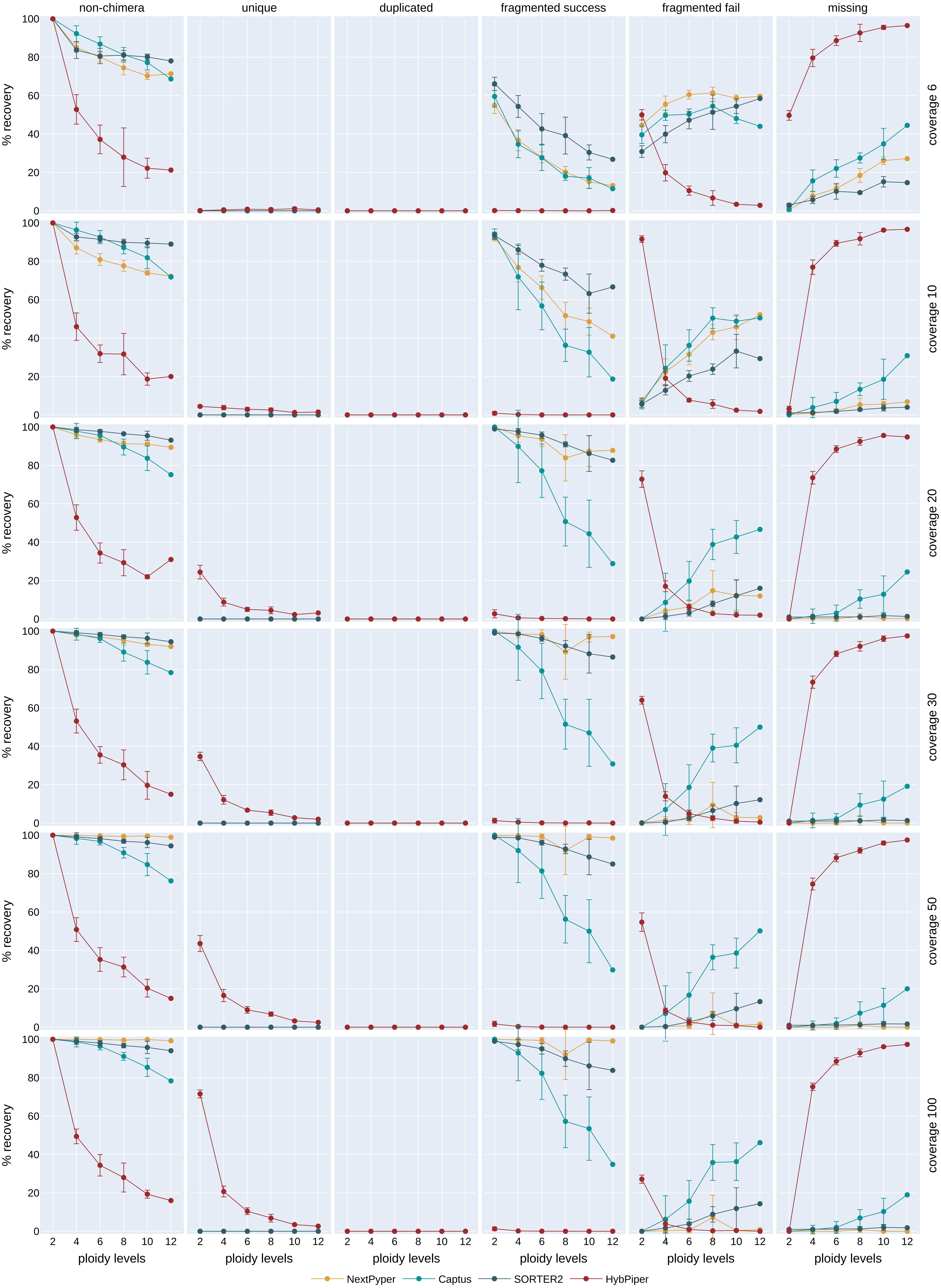

non-chimera
unique
duplicated
fragmented success
fragmented fail
missing
% recovery
0 20 40 60 80 100
coverage 6
% recovery
0 20 40 60 80 100
coverage 10
% recovery
0 20 40 60 80 100
coverage 20
% recovery
0 20 40 60 80 100
coverage 30
% recovery
0 20 40 60 80 100
coverage 50
% recovery
0 20 40 60 80 100
coverage 100
2 4 6 8 10 12
ploidy levels
2 4 6 8 10 12
ploidy levels
2 4 6 8 10 12
ploidy levels
2 4 6 8 10 12
ploidy levels
2 4 6 8 10 12
ploidy levels
2 4 6 8 10 12
ploidy levels
NextPyper
Captus
SORTER2
HybPiper


Figure S23

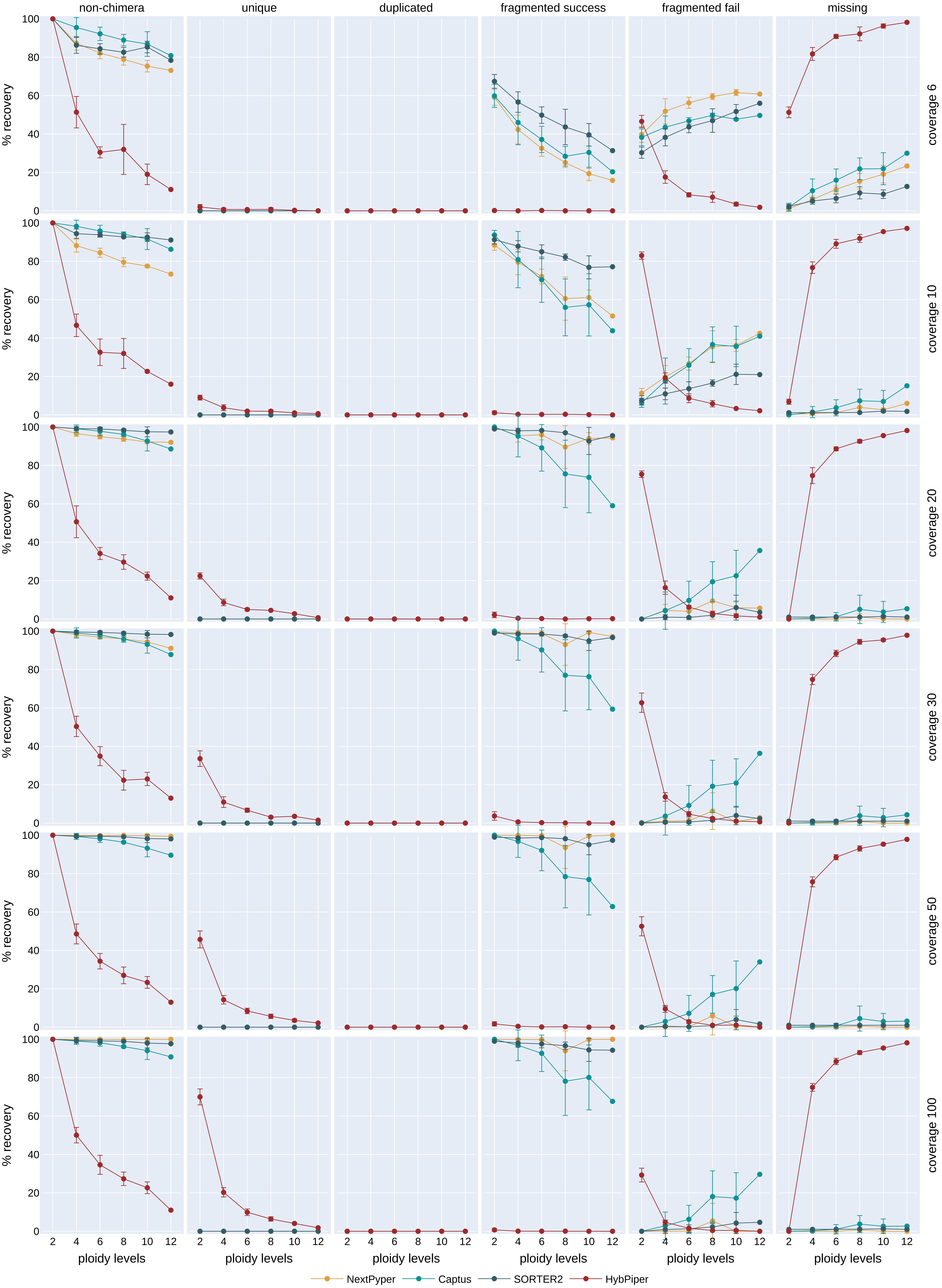

non-chimera
unique
duplicated
fragmented success
fragmented fail
missing
% recovery
100
80
60
40
20
0
coverage 6
% recovery
100
80
60
40
20
0
coverage 10
% recovery
100
80
60
40
20
0
coverage 20
% recovery
100
80
60
40
20
0
coverage 30
% recovery
100
80
60
40
20
0
coverage 50
% recovery
100
80
60
40
20
0
coverage 100
2 4 6 8 10 12
ploidy levels
2 4 6 8 10 12
ploidy levels
2 4 6 8 10 12
ploidy levels
2 4 6 8 10 12
ploidy levels
2 4 6 8 10 12
ploidy levels
2 4 6 8 10 12
ploidy levels
NextPyper
Captus
SORTER2
HybPiper


Figure S24

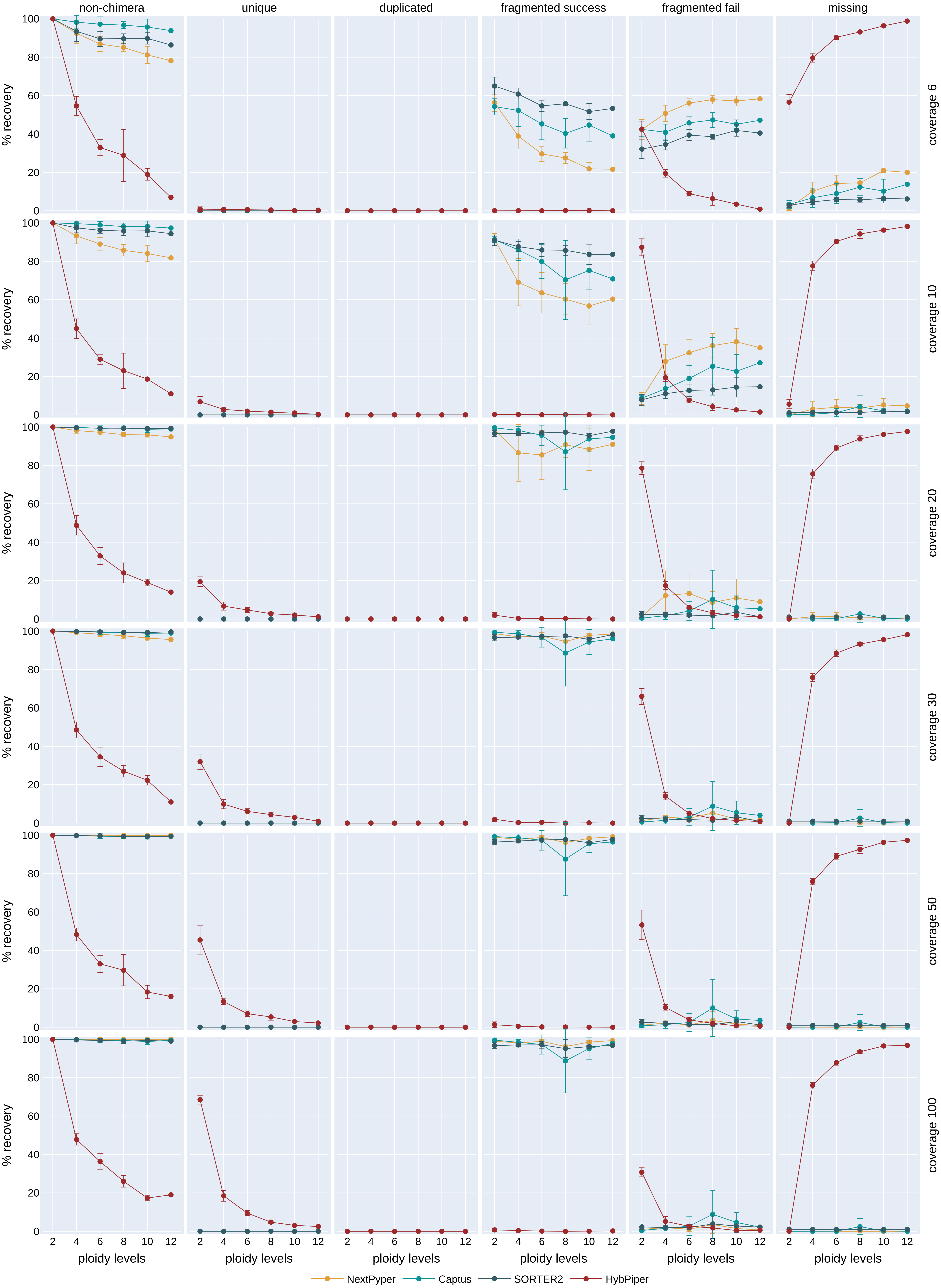


non-chimera
unique
duplicated
fragmented success
fragmented fail
missing
% recovery
100
80
60
40
20
0
coverage 6
% recovery
100
80
60
40
20
0
coverage 10
% recovery
100
80
60
40
20
0
coverage 20
% recovery
100
80
60
40
20
0
coverage 30
% recovery
100
80
60
40
20
0
coverage 50
% recovery
100
80
60
40
20
0
coverage 100
2 4 6 8 10 12
ploidy levels
2 4 6 8 10 12
ploidy levels
2 4 6 8 10 12
ploidy levels
2 4 6 8 10 12
ploidy levels
2 4 6 8 10 12
ploidy levels
2 4 6 8 10 12
ploidy levels
NextPyper
Captus
SORTER2
HybPiper


Figure S25

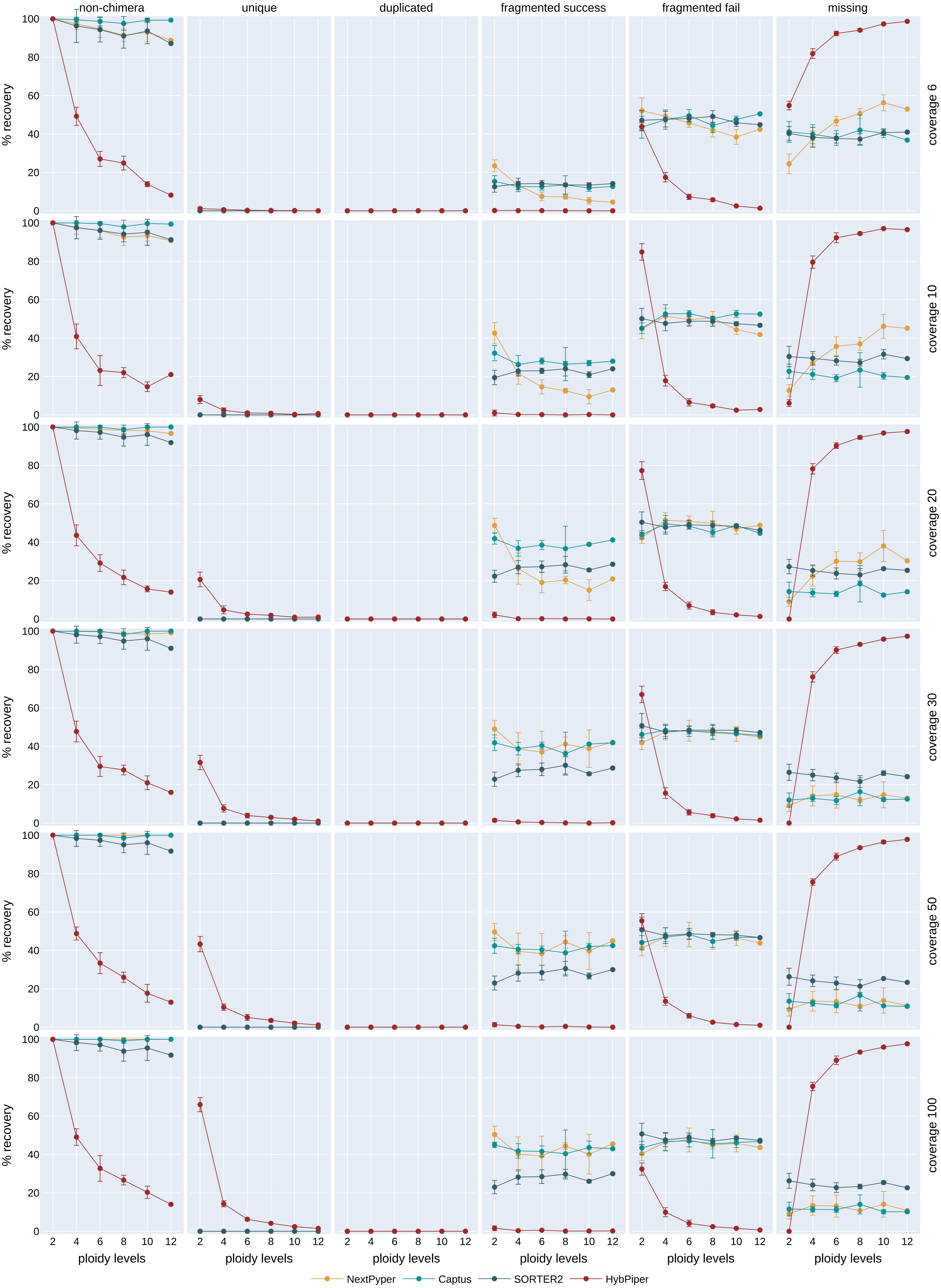

non-chimera
unique
duplicated
fragmented success
fragmented fail
missing
% recovery
0 20 40 60 80 100
coverage 6
% recovery
0 20 40 60 80 100
coverage 10
% recovery
0 20 40 60 80 100
coverage 20
% recovery
0 20 40 60 80 100
coverage 30
% recovery
0 20 40 60 80 100
coverage 50
% recovery
0 20 40 60 80 100
coverage 100
2 4 6 8 10 12
ploidy levels
2 4 6 8 10 12
ploidy levels
2 4 6 8 10 12
ploidy levels
2 4 6 8 10 12
ploidy levels
2 4 6 8 10 12
ploidy levels
2 4 6 8 10 12
ploidy levels
NextPyper
Captus
SORTER2
HybPiper


Figure S26

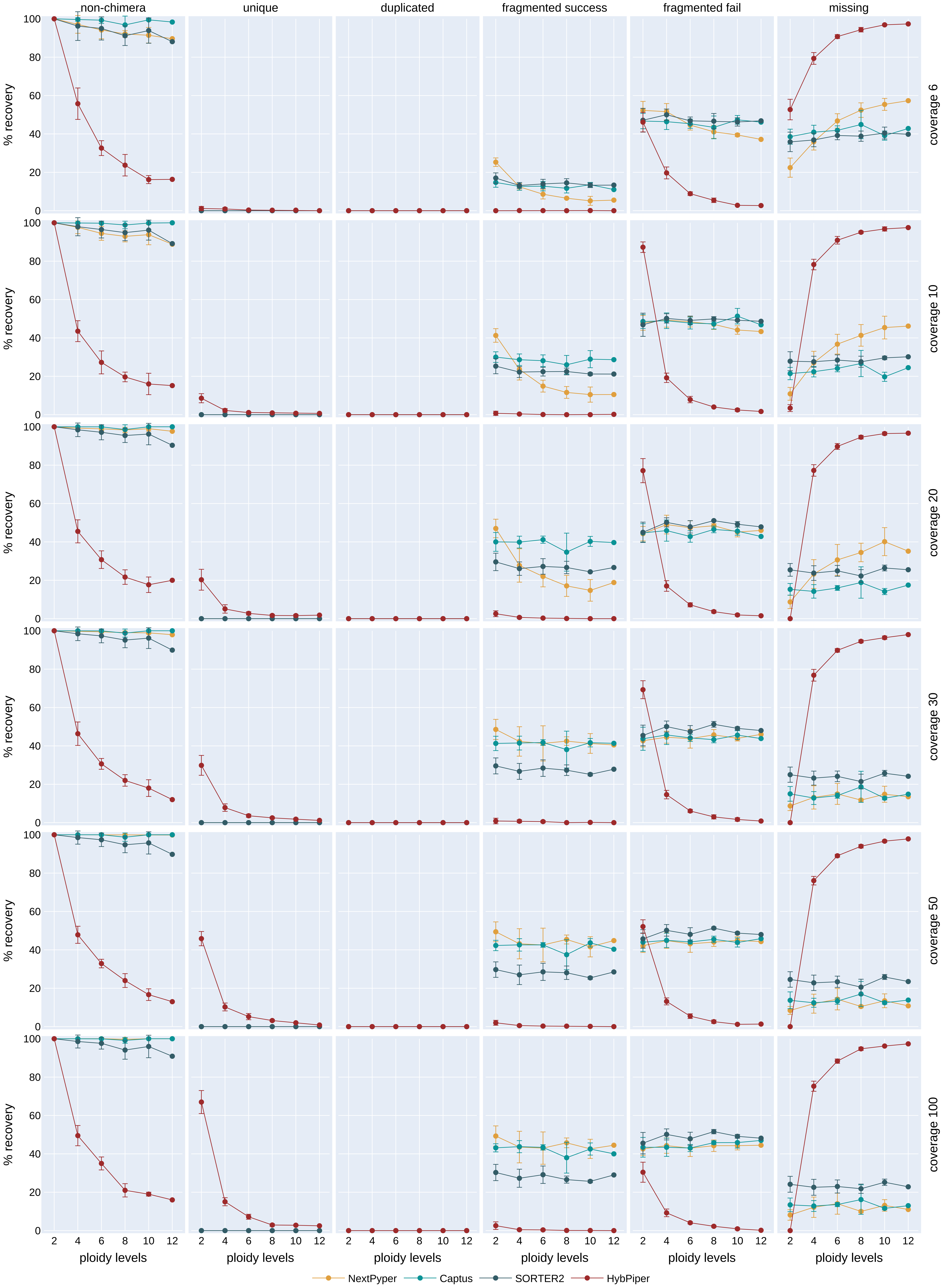


non-chimera
unique
duplicated
fragmented success
fragmented fail
missing
% recovery
0 20 40 60 80 100
coverage 6
% recovery
0 20 40 60 80 100
coverage 10
% recovery
0 20 40 60 80 100
coverage 20
% recovery
0 20 40 60 80 100
coverage 30
% recovery
0 20 40 60 80 100
coverage 50
% recovery
0 20 40 60 80 100
coverage 100
2 4 6 8 10 12
ploidy levels
2 4 6 8 10 12
ploidy levels
2 4 6 8 10 12
ploidy levels
2 4 6 8 10 12
ploidy levels
2 4 6 8 10 12
ploidy levels
2 4 6 8 10 12
ploidy levels
NextPyper
Captus
SORTER2
HybPiper


Figure S27

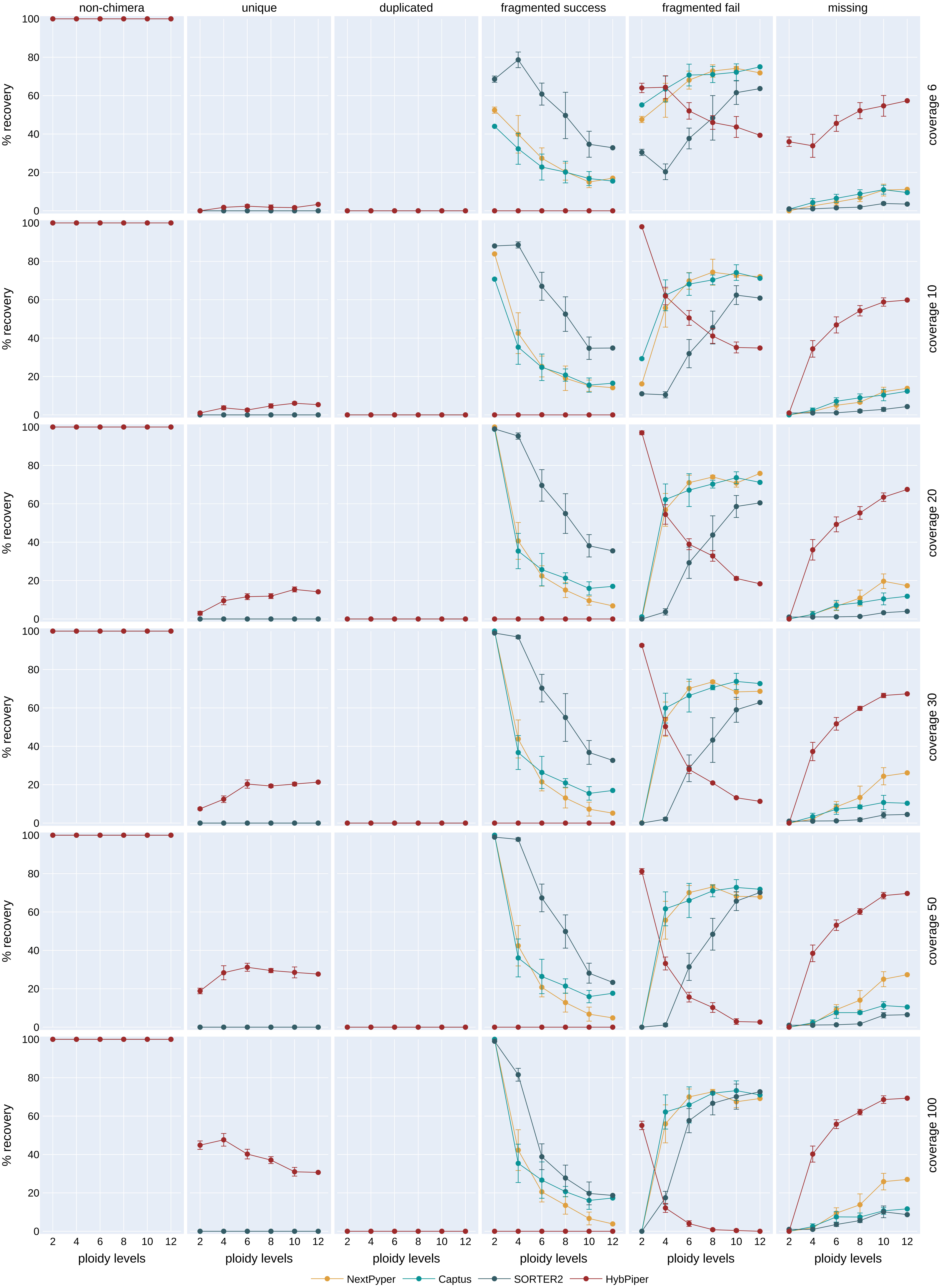

non-chimera
unique
duplicated
fragmented success
fragmented fail
missing
% recovery
100
80
60
40
20
0
coverage 6
% recovery
100
80
60
40
20
0
coverage 10
% recovery
100
80
60
40
20
0
coverage 20
% recovery
100
80
60
40
20
0
coverage 30
% recovery
100
80
60
40
20
0
coverage 50
% recovery
100
80
60
40
20
0
coverage 100
2 4 6 8 10 12
2 4 6 8 10 12
2 4 6 8 10 12
2 4 6 8 10 12
2 4 6 8 10 12
2 4 6 8 10 12
ploidy levels
ploidy levels
ploidy levels
ploidy levels
ploidy levels
ploidy levels
NextPyper
Captus
SORTER2
HybPiper


Figure S28

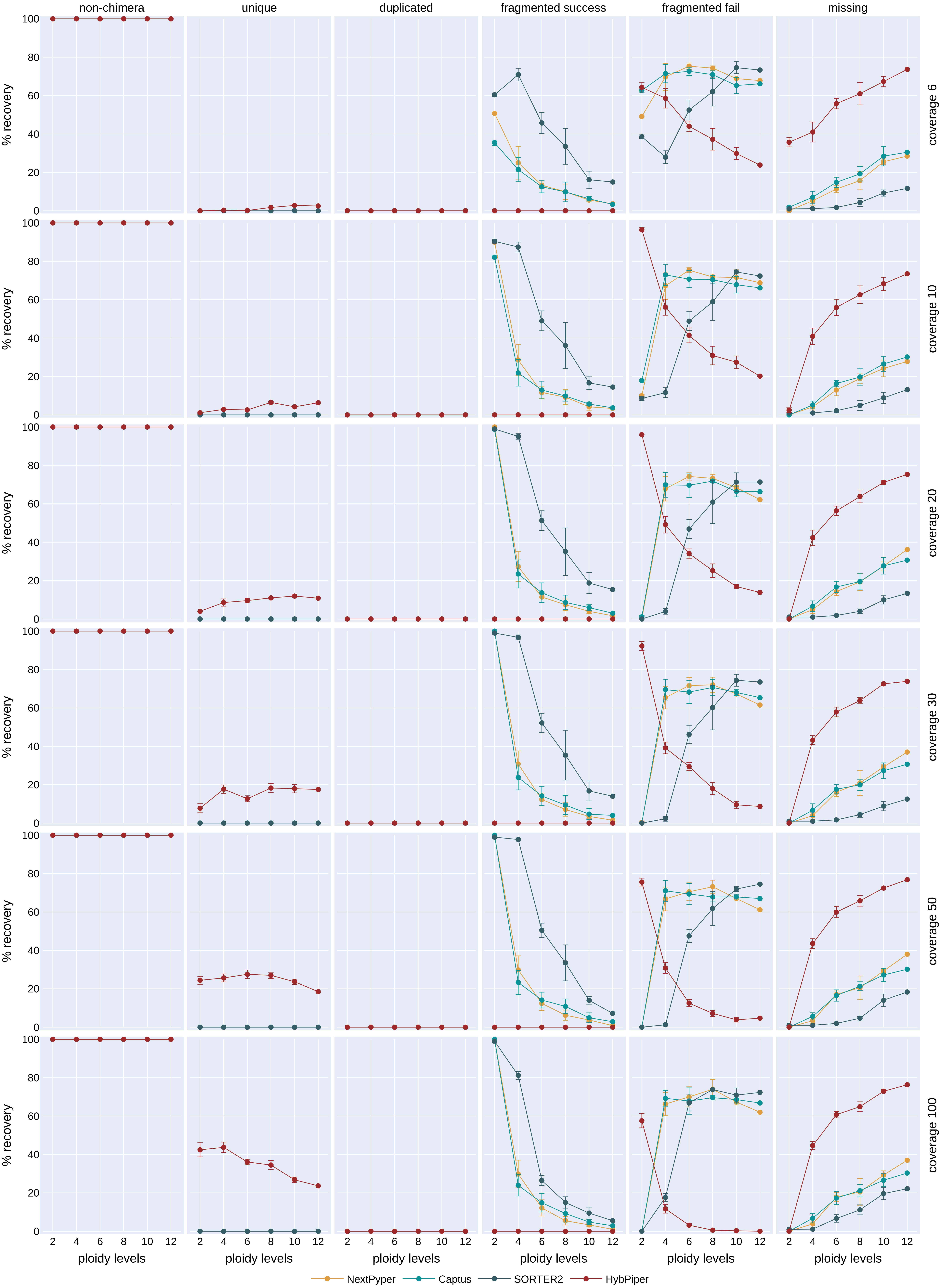

non-chimera
unique
duplicated
fragmented success
fragmented fail
missing
% recovery
100
80
60
40
20
0
coverage 6
% recovery
100
80
60
40
20
0
coverage 10
% recovery
100
80
60
40
20
0
coverage 20
% recovery
100
80
60
40
20
0
coverage 30
% recovery
100
80
60
40
20
0
coverage 50
% recovery
100
80
60
40
20
0
coverage 100
2 4 6 8 10 12
ploidy levels
2 4 6 8 10 12
ploidy levels
2 4 6 8 10 12
ploidy levels
2 4 6 8 10 12
ploidy levels
2 4 6 8 10 12
ploidy levels
2 4 6 8 10 12
ploidy levels
NextPyper
Captus
SORTER2
HybPiper


Figure S29

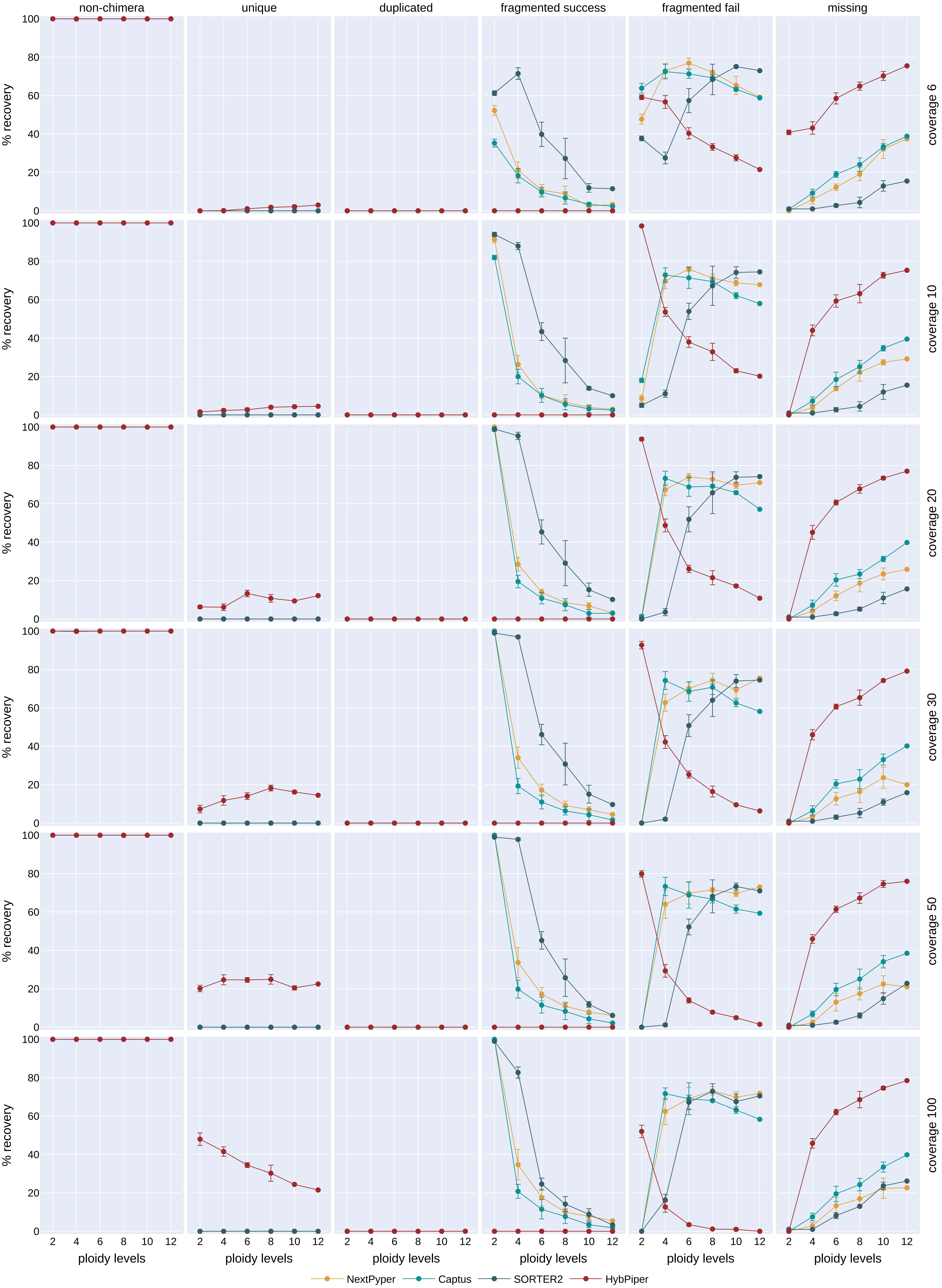

non-chimera
unique
duplicated
fragmented success
fragmented fail
missing
% recovery
0 20 40 60 80 100
coverage 6
% recovery
0 20 40 60 80 100
coverage 10
% recovery
0 20 40 60 80 100
coverage 20
% recovery
0 20 40 60 80 100
coverage 30
% recovery
0 20 40 60 80 100
coverage 50
% recovery
0 20 40 60 80 100
coverage 100
2 4 6 8 10 12
ploidy levels
2 4 6 8 10 12
ploidy levels
2 4 6 8 10 12
ploidy levels
2 4 6 8 10 12
ploidy levels
2 4 6 8 10 12
ploidy levels
2 4 6 8 10 12
ploidy levels
NextPyper
Captus
SORTER2
HybPiper


Figure S30

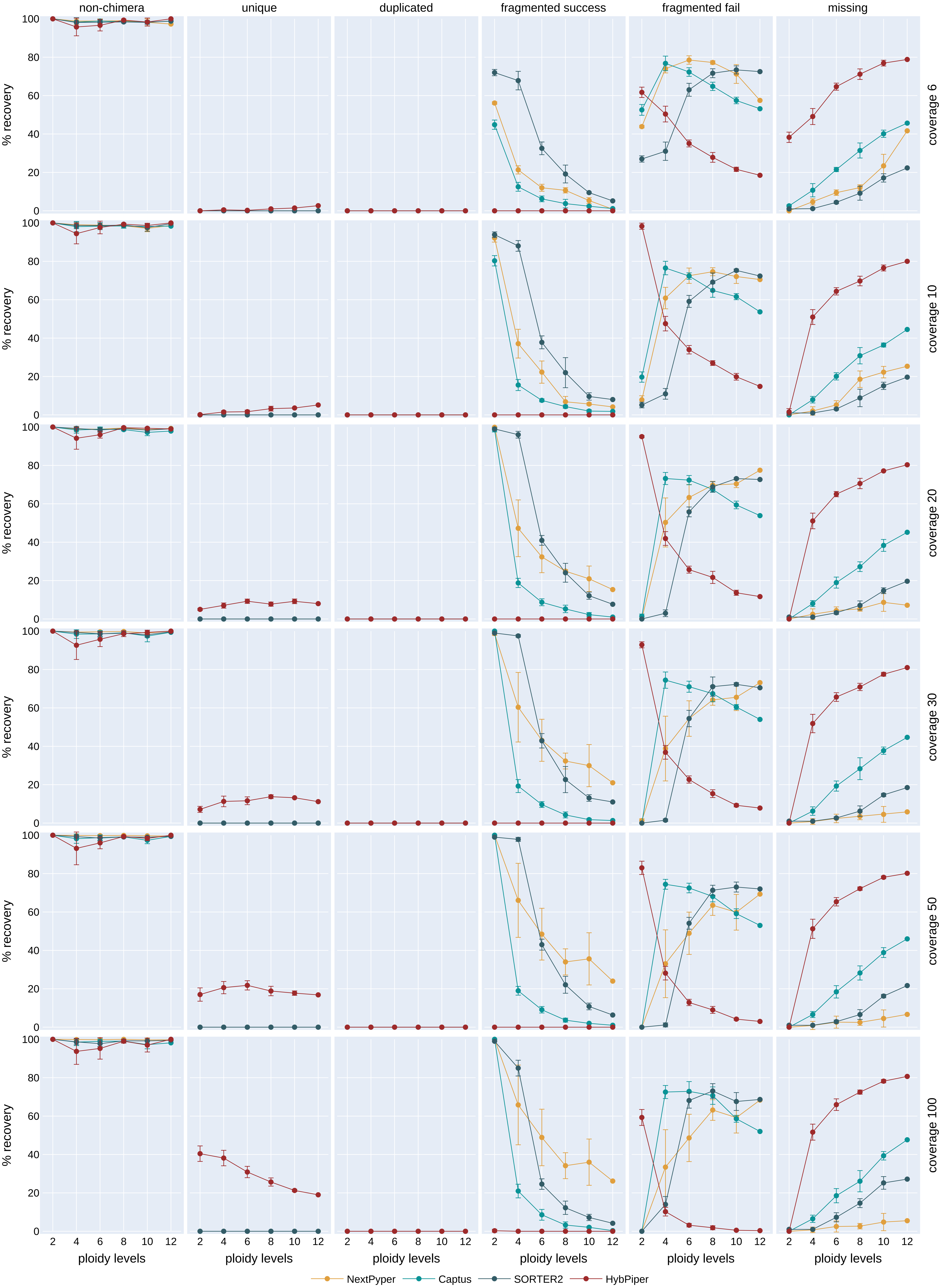

non-chimera
unique
duplicated
fragmented success
fragmented fail
missing
% recovery
0 20 40 60 80 100
coverage 6
% recovery
0 20 40 60 80 100
coverage 10
% recovery
0 20 40 60 80 100
coverage 20
% recovery
0 20 40 60 80 100
coverage 30
% recovery
0 20 40 60 80 100
coverage 50
% recovery
0 20 40 60 80 100
coverage 100
2 4 6 8 10 12
ploidy levels
2 4 6 8 10 12
ploidy levels
2 4 6 8 10 12
ploidy levels
2 4 6 8 10 12
ploidy levels
2 4 6 8 10 12
ploidy levels
2 4 6 8 10 12
ploidy levels
NextPyper
Captus
SORTER2
HybPiper


Figure S31

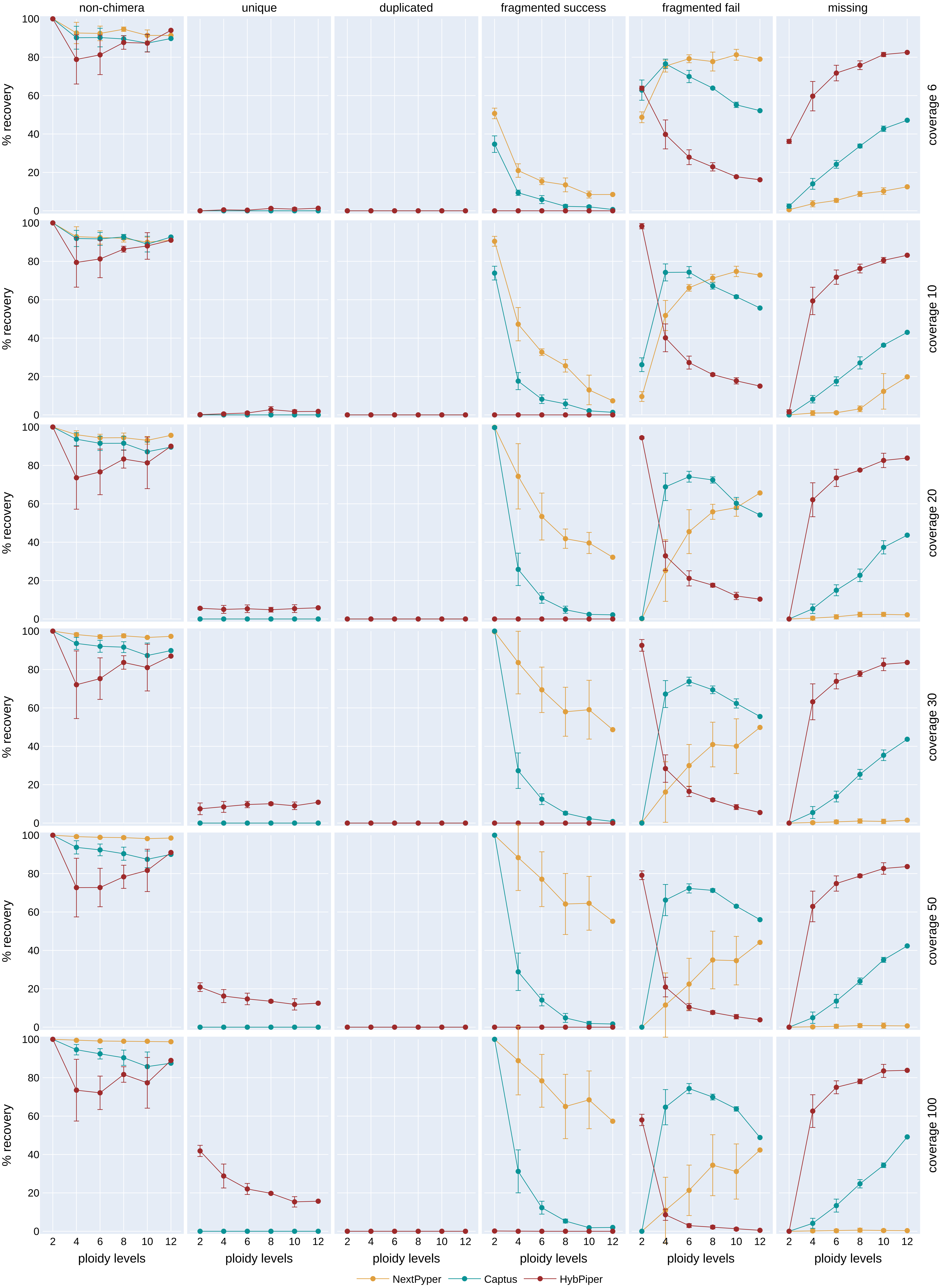

non-chimera
unique
duplicated
fragmented success
fragmented fail
missing
% recovery
100
80
60
40
20
0
coverage 6
% recovery
100
80
60
40
20
0
coverage 10
% recovery
100
80
60
40
20
0
coverage 20
% recovery
100
80
60
40
20
0
coverage 30
% recovery
100
80
60
40
20
0
coverage 50
% recovery
100
80
60
40
20
0
coverage 100
2 4 6 8 10 12
2 4 6 8 10 12
2 4 6 8 10 12
2 4 6 8 10 12
2 4 6 8 10 12
2 4 6 8 10 12
ploidy levels
ploidy levels
ploidy levels
ploidy levels
ploidy levels
ploidy levels
NextPyper
Captus
HybPiper


Figure S32

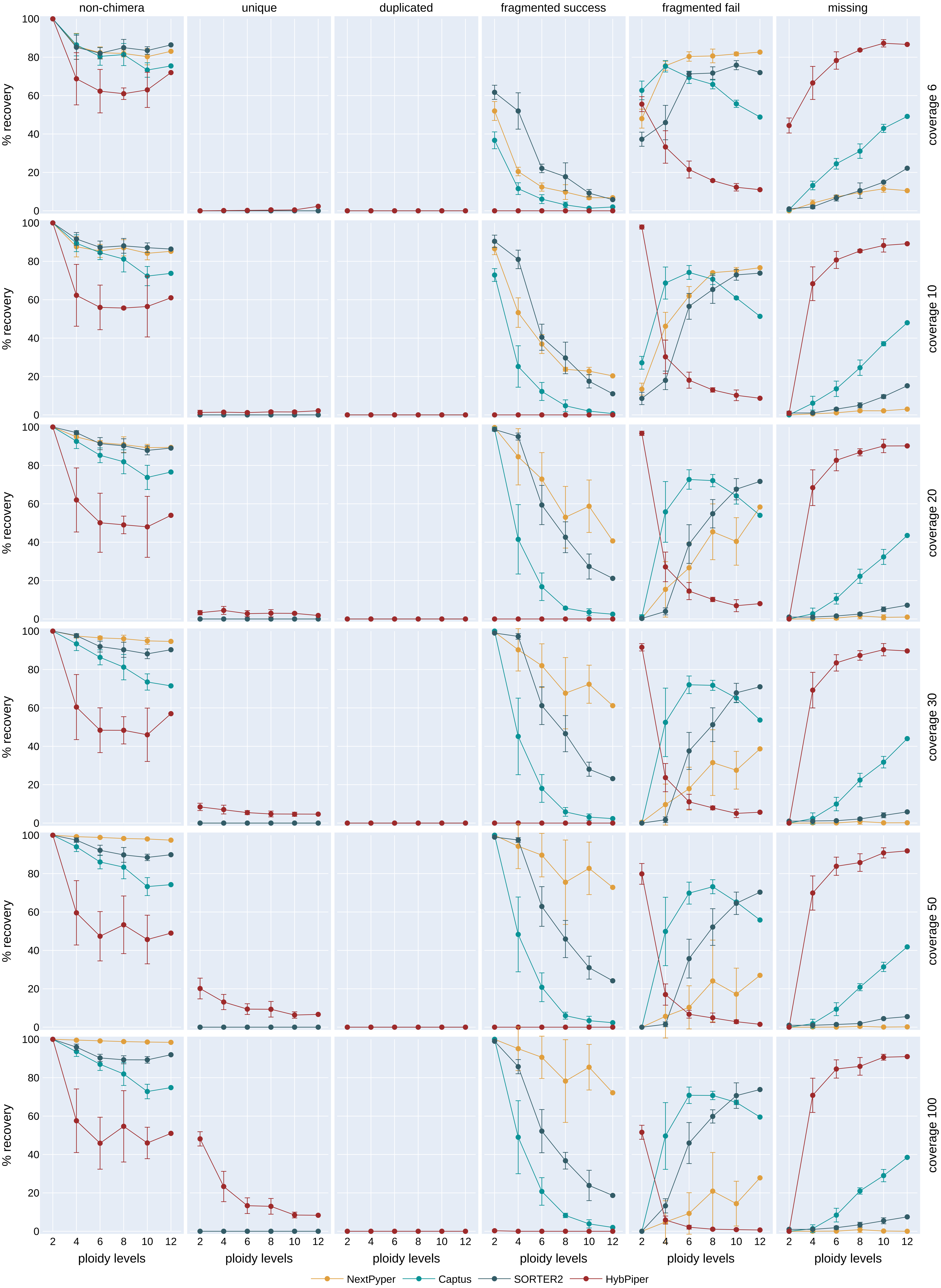

non-chimera
unique
duplicated
fragmented success
fragmented fail
missing
% recovery
100
80
60
40
20
0
coverage 6
% recovery
100
80
60
40
20
0
coverage 10
% recovery
100
80
60
40
20
0
coverage 20
% recovery
100
80
60
40
20
0
coverage 30
% recovery
100
80
60
40
20
0
coverage 50
% recovery
100
80
60
40
20
0
coverage 100
2 4 6 8 10 12
ploidy levels
2 4 6 8 10 12
ploidy levels
2 4 6 8 10 12
ploidy levels
2 4 6 8 10 12
ploidy levels
2 4 6 8 10 12
ploidy levels
2 4 6 8 10 12
ploidy levels
NextPyper
Captus
SORTER2
HybPiper


Figure S33

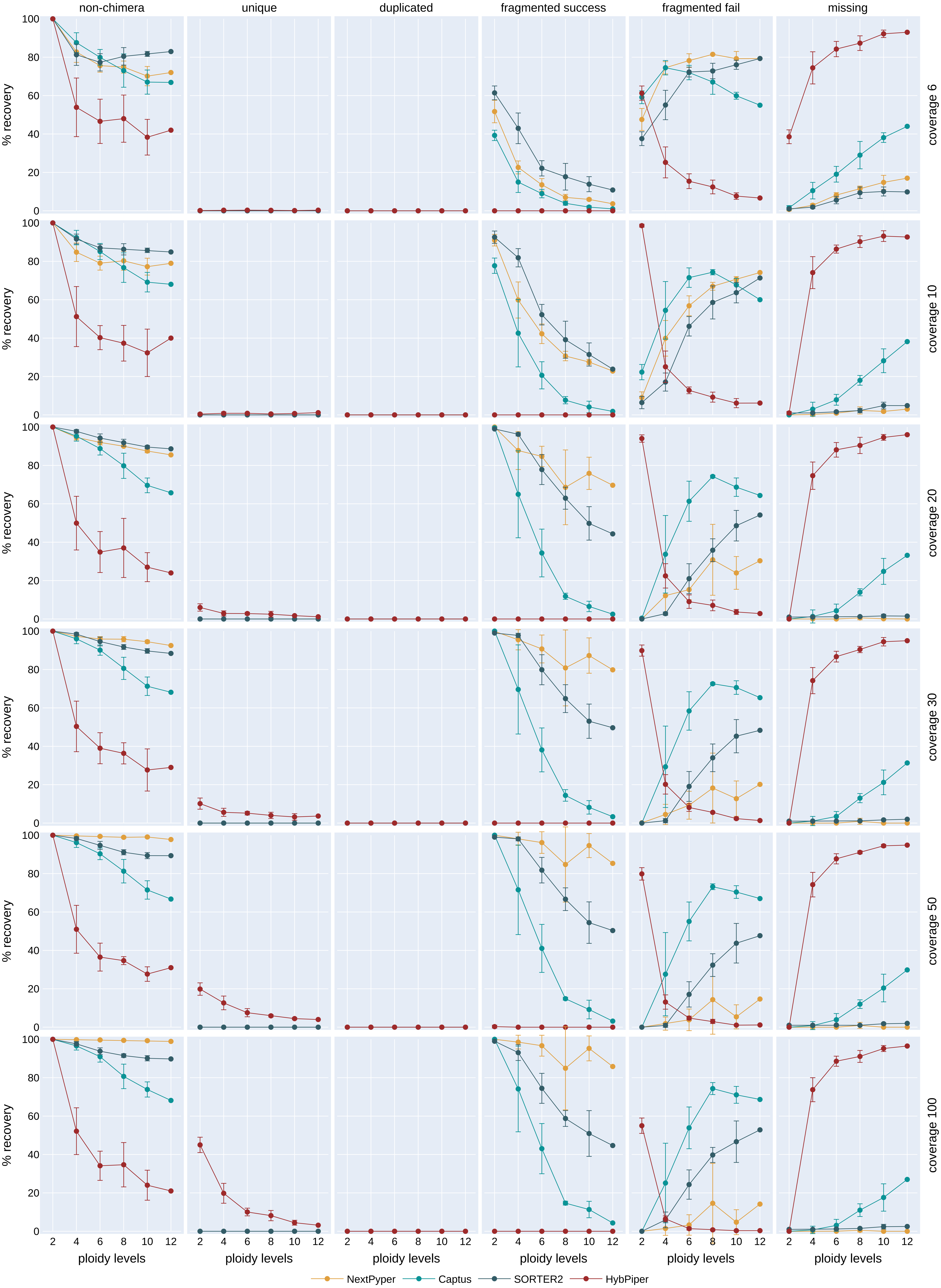

non-chimera
unique
duplicated
fragmented success
fragmented fail
missing
% recovery
100
80
60
40
20
0
coverage 6
% recovery
100
80
60
40
20
0
coverage 10
% recovery
100
80
60
40
20
0
coverage 20
% recovery
100
80
60
40
20
0
coverage 30
% recovery
100
80
60
40
20
0
coverage 50
% recovery
100
80
60
40
20
0
coverage 100
2 4 6 8 10 12
ploidy levels
2 4 6 8 10 12
ploidy levels
2 4 6 8 10 12
ploidy levels
2 4 6 8 10 12
ploidy levels
2 4 6 8 10 12
ploidy levels
2 4 6 8 10 12
ploidy levels
NextPyper
Captus
SORTER2
HybPiper


Figure S34

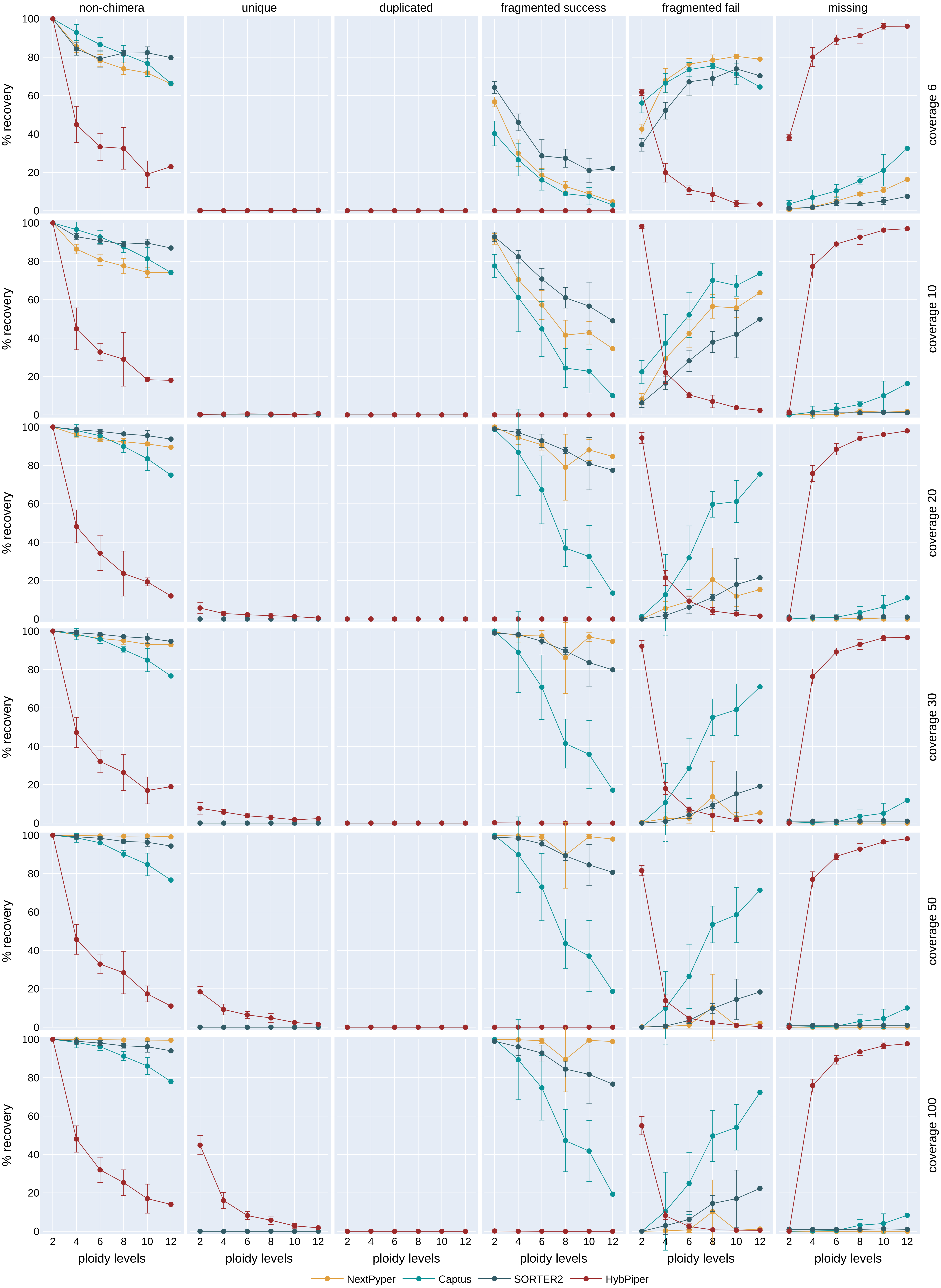

non-chimera
unique
duplicated
fragmented success
fragmented fail
missing
% recovery
100
80
60
40
20
0
coverage 6
% recovery
100
80
60
40
20
0
coverage 10
% recovery
100
80
60
40
20
0
coverage 20
% recovery
100
80
60
40
20
0
coverage 30
% recovery
100
80
60
40
20
0
coverage 50
% recovery
100
80
60
40
20
0
coverage 100
2 4 6 8 10 12
ploidy levels
2 4 6 8 10 12
ploidy levels
2 4 6 8 10 12
ploidy levels
2 4 6 8 10 12
ploidy levels
2 4 6 8 10 12
ploidy levels
2 4 6 8 10 12
ploidy levels
NextPyper
Captus
SORTER2
HybPiper


Figure S35

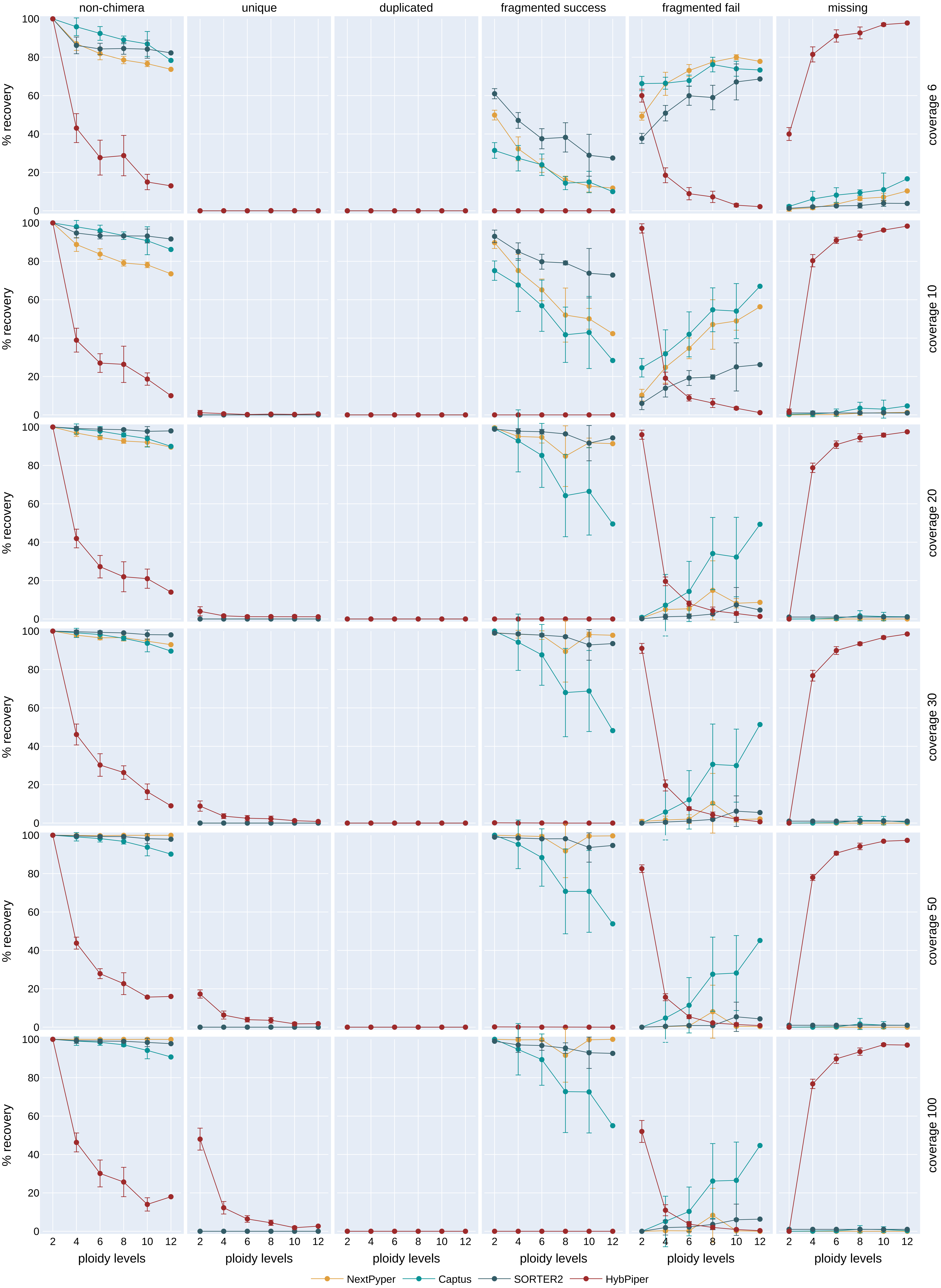


non-chimera
unique
duplicated
fragmented success
fragmented fail
missing
% recovery
0
20
40
60
80
100
coverage 6
% recovery
0
20
40
60
80
100
coverage 10
% recovery
0
20
40
60
80
100
coverage 20
% recovery
0
20
40
60
80
100
coverage 30
% recovery
0
20
40
60
80
100
coverage 50
% recovery
0
20
40
60
80
100
coverage 100
2 4 6 8 10 12
ploidy levels
2 4 6 8 10 12
ploidy levels
2 4 6 8 10 12
ploidy levels
2 4 6 8 10 12
ploidy levels
2 4 6 8 10 12
ploidy levels
2 4 6 8 10 12
ploidy levels
NextPyper
Captus
SORTER2
HybPiper


Figure S36

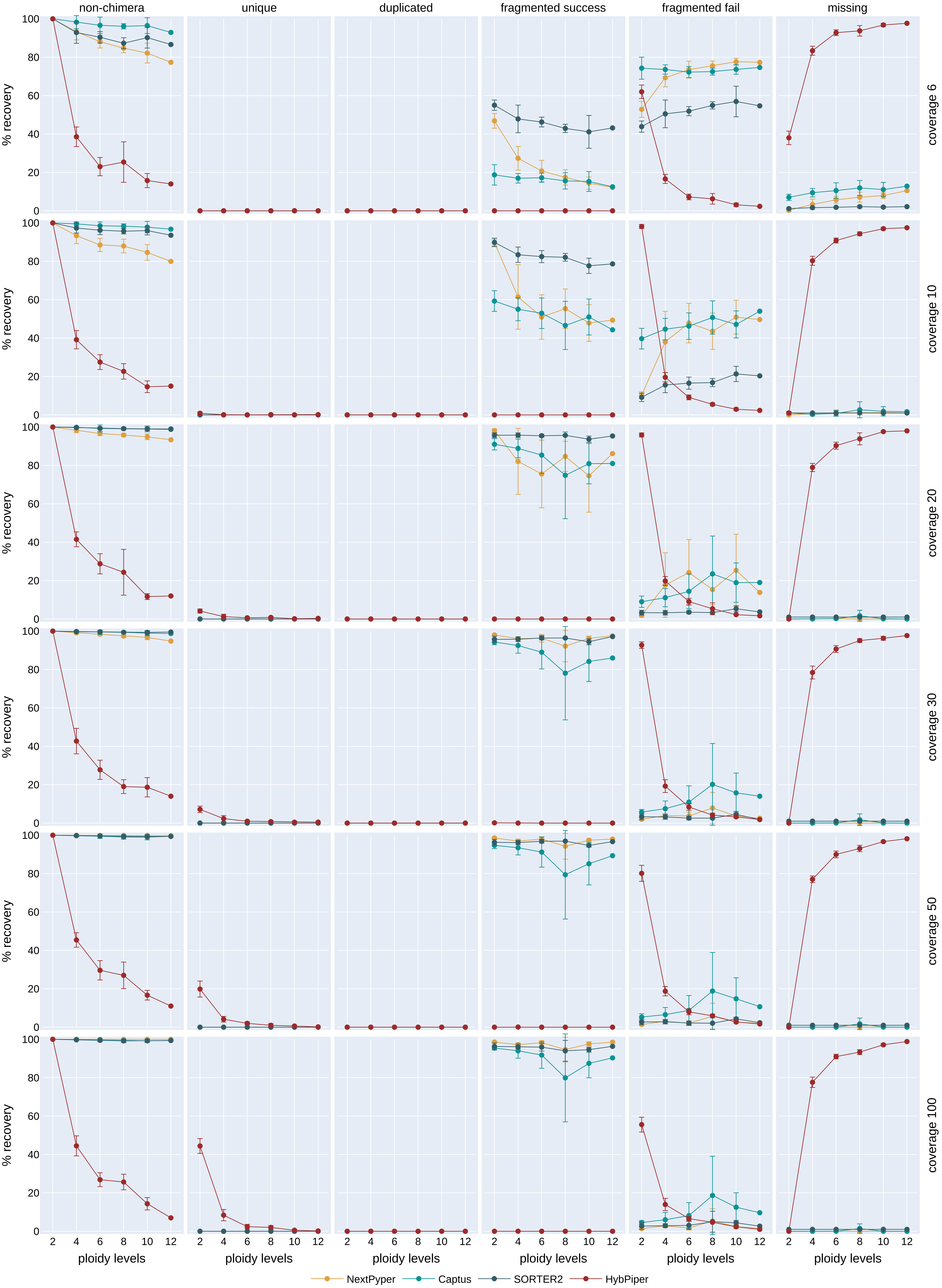


non-chimera
unique
duplicated
fragmented success
fragmented fail
missing
% recovery
0 20 40 60 80 100
coverage 6
% recovery
0 20 40 60 80 100
coverage 10
% recovery
0 20 40 60 80 100
coverage 20
% recovery
0 20 40 60 80 100
coverage 30
% recovery
0 20 40 60 80 100
coverage 50
% recovery
0 20 40 60 80 100
coverage 100
2 4 6 8 10 12
ploidy levels
2 4 6 8 10 12
ploidy levels
2 4 6 8 10 12
ploidy levels
2 4 6 8 10 12
ploidy levels
2 4 6 8 10 12
ploidy levels
2 4 6 8 10 12
ploidy levels
NextPyper
Captus
SORTER2
HybPiper


Figure S37

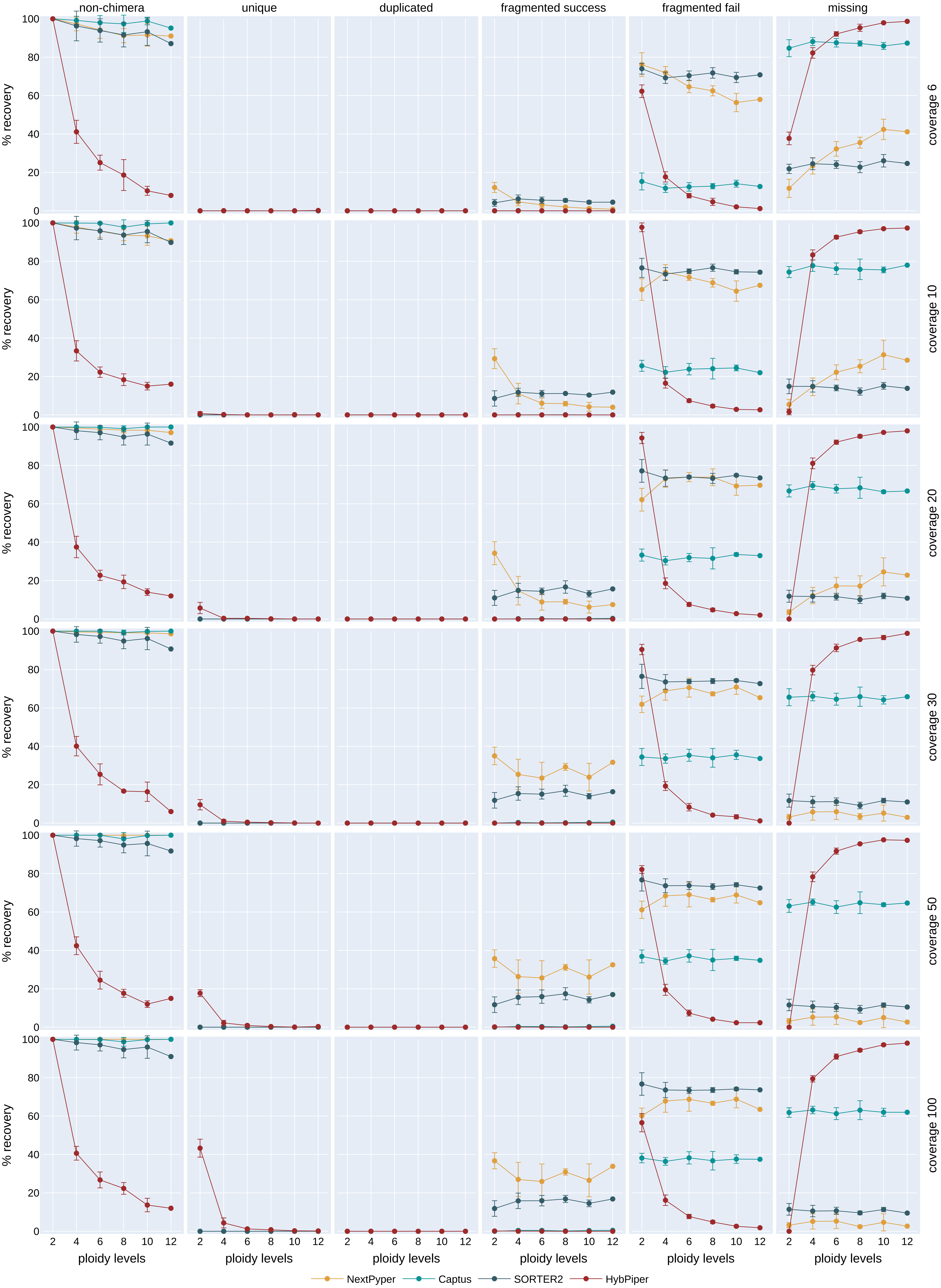


non-chimera
unique
duplicated
fragmented success
fragmented fail
missing
% recovery
100
80
60
40
20
0
coverage 6
% recovery
100
80
60
40
20
0
coverage 10
% recovery
100
80
60
40
20
0
coverage 20
% recovery
100
80
60
40
20
0
coverage 30
% recovery
100
80
60
40
20
0
coverage 50
% recovery
100
80
60
40
20
0
coverage 100
2 4 6 8 10 12
ploidy levels
2 4 6 8 10 12
ploidy levels
2 4 6 8 10 12
ploidy levels
2 4 6 8 10 12
ploidy levels
2 4 6 8 10 12
ploidy levels
2 4 6 8 10 12
ploidy levels
NextPyper
Captus
SORTER2
HybPiper


Figure S38

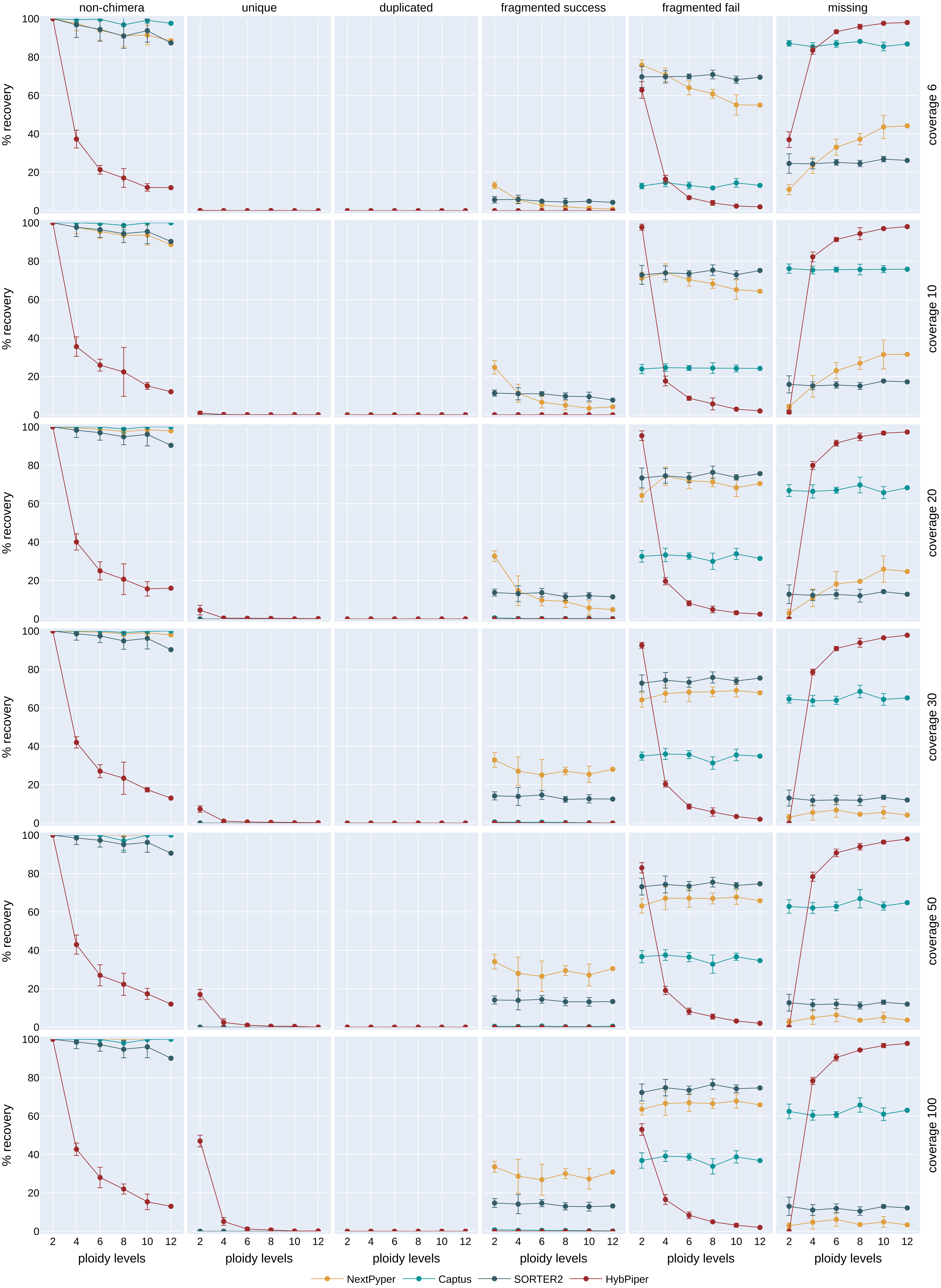

non-chimera
unique
duplicated
fragmented success
fragmented fail
missing
% recovery
100
80
60
40
20
0
coverage 6
% recovery
100
80
60
40
20
0
coverage 10
% recovery
100
80
60
40
20
0
coverage 20
% recovery
100
80
60
40
20
0
coverage 30
% recovery
100
80
60
40
20
0
coverage 50
% recovery
100
80
60
40
20
0
coverage 100
2 4 6 8 10 12
2 4 6 8 10 12
2 4 6 8 10 12
2 4 6 8 10 12
2 4 6 8 10 12
2 4 6 8 10 12
ploidy levels
ploidy levels
ploidy levels
ploidy levels
ploidy levels
ploidy levels
NextPyper
Captus
SORTER2
HybPiper


Figure S39
